# Voxel-level contrastive embeddings reveal 276 loci across shared and region-specific subcortical genetic architectures

**DOI:** 10.64898/2026.11.30.770290

**Authors:** Sheikh Muhammad Saiful Islam, Xingzhong Zhao, Tian Xia, Bohong Guo, Han Chen, Ziqian Xie, Degui Zhi

## Abstract

Genome-wide association studies of subcortical brain morphology have largely relied on scalar or low-dimensional phenotypes, leaving within-region variation underexplored. We trained a 3D voxel-level contrastive model on T1-weighted brain MRI from 4,586 UK Biobank participants and mean-pooled 128-dimensional voxel embeddings within 16 regions to generate brain-region embeddings (BREs). Multivariate GWAS of regional BREs in 22,878 discovery participants identified 276 aggregate loci, of which 44.6% replicated at Bonferroni-corrected significance in 12,359 independent participants. In a genetically heterogeneous cohort outside the White British cluster (N = 6,470), allelic direction was concordant at 241 of 276 loci (87.3%). Overall, 176 loci (63.8%) did not overlap loci from a large subcortical-volume meta-analysis or a subcortical shape GWAS, and 135 (48.9%) were region-specific. Across regions, cell-type analyses showed positive structural-cell and negative neuronal-cell coefficients, while prioritized genes implicated morphogenetic pathways. These findings reveal region-specific and shared genetic architecture underlying subcortical brain morphology.

## Introduction

Subcortical structures support motor, cognitive, emotional, and autonomic functions, and their morphology varies with age and sex and is altered across major neurological and psychiatric disorders(*1*–*16*). Subcortical volumes are highly heritable(*17*), and large consortia and biobanks, including ENIGMA, CHARGE, and the UK Biobank, have identified hundreds of genetic loci associated with regional volume and shape(*17*–*24*). These studies have established a substantial genetic contribution to subcortical morphology, but most have relied on regional volumes or low-dimensional shape summaries. Such phenotypes can obscure localized variation within a structure, leaving the genetic architecture of within-region morphology incompletely characterized.

Prior GWAS of subcortical morphology have focused predominantly on atlas-derived regional summaries. Early ENIGMA and CHARGE studies identified genetic loci associated with subcortical, hippocampal, and intracranial volumes(*17*, *18*, *25*), and subsequent larger and multivariate analyses expanded this catalogue across multiple subcortical structures(*21*, *22*, *26*). Shape-based studies have provided complementary information: vertex-wise and spectral representations are heritable and have identified associations not detected by volumetric analyses alone(*23*, *24*, *27*). Studies of finer anatomical subdivisions and sex-stratified brain phenotypes have further extended this genetic architecture(*28*, *29*). Despite these advances, most GWAS still represent each region by a single volume or a small set of hand-crafted shape descriptors, such as 49 Laplace–Beltrami eigenvalues per structure(*27*); vertex-wise shape has been analysed genome-wide for selected structures such as the hippocampus(*24*, *30*).

Regional scalar phenotypes compress complex morphology into a single value and can miss localized structural variation(*24*). Voxelwise GWAS (vGWAS) addresses this limitation by testing genetic associations at the native spatial resolution of the image, but at the cost of an extreme multiple-testing burden. The first vGWAS required approximately 1.4 × 10¹⁰ tests(*31*), although subsequent methods have substantially improved computational feasibility(*32*). Representation-based methods have recently made voxel-level GWAS feasible at biobank scale by running GWAS on low-dimensional functional principal components of each image and reconstructing voxel-level statistics(*30*), but such analyses have so far targeted single structures or tract maps, such as hippocampal shape and white-matter microstructure, rather than the full set of subcortical structures.

Learned image representations offer a complementary strategy by compressing high-dimensional imaging data into a compact set of features. In brain imaging genetics, learned representations have been used as GWAS phenotypes, including transfer-learning features of T1-weighted MR(*33*)I using transferGWAS(*34*) and 128-dimensional autoencoder embeddings(*35*). These summarize the whole brain in a single vector, so associations can be attributed to a particular structure only indirectly. Region-specific self-supervised representations have recently been combined with multivariate GWAS for cortical folding(*36*, *37*), whereas genetic studies of subcortical structures have mainly used volumes, hand-crafted shape descriptors, or reduced vertex-wise shape(*21*, *24*, *27*, *30*).

To bridge this gap, a region-specific representation must retain high-dimensional morphological information while preserving anatomical correspondence across individuals. This is challenging because homologous regions are not perfectly aligned in voxel space.(*38*) Self-supervised Anatomical eMbedding (SAM) (*38*)learns voxel-level representations that encode local anatomical context and support matching corresponding locations across scans(*38*). Using a contrastive InfoNCE objective(*39*), these embeddings provide a basis for aggregating anatomically informed voxel features within each region rather than reducing the region to a single scalar.

Here, we introduce BRAVE (Brain Region Aggregation of Voxel Embeddings), which aggregates voxel-level contrastive representations from T1-weighted MRI into 128-dimensional brain-region embeddings (BREs) for 16 regions: seven bilateral subcortical structures, a combined brainstem/fourth-ventricle parcel, and cerebrospinal fluid. We first assess whether BREs capture anatomical variation related to regional volume, deformation-derived shape, age, and sex. We then apply joint multivariate GWAS (JAGWAS)(*40*) to each regional BRE and evaluate replication, retraining stability, novelty relative to prior volume and shape GWAS, and regional specificity. Finally, we characterize heritability, gene and pathway associations, and genetic relationships with neuropsychiatric, retinal, and cardiovascular phenotypes. The overall BRAVE workflow is summarized in Fig. 1.

**Fig. 1.**
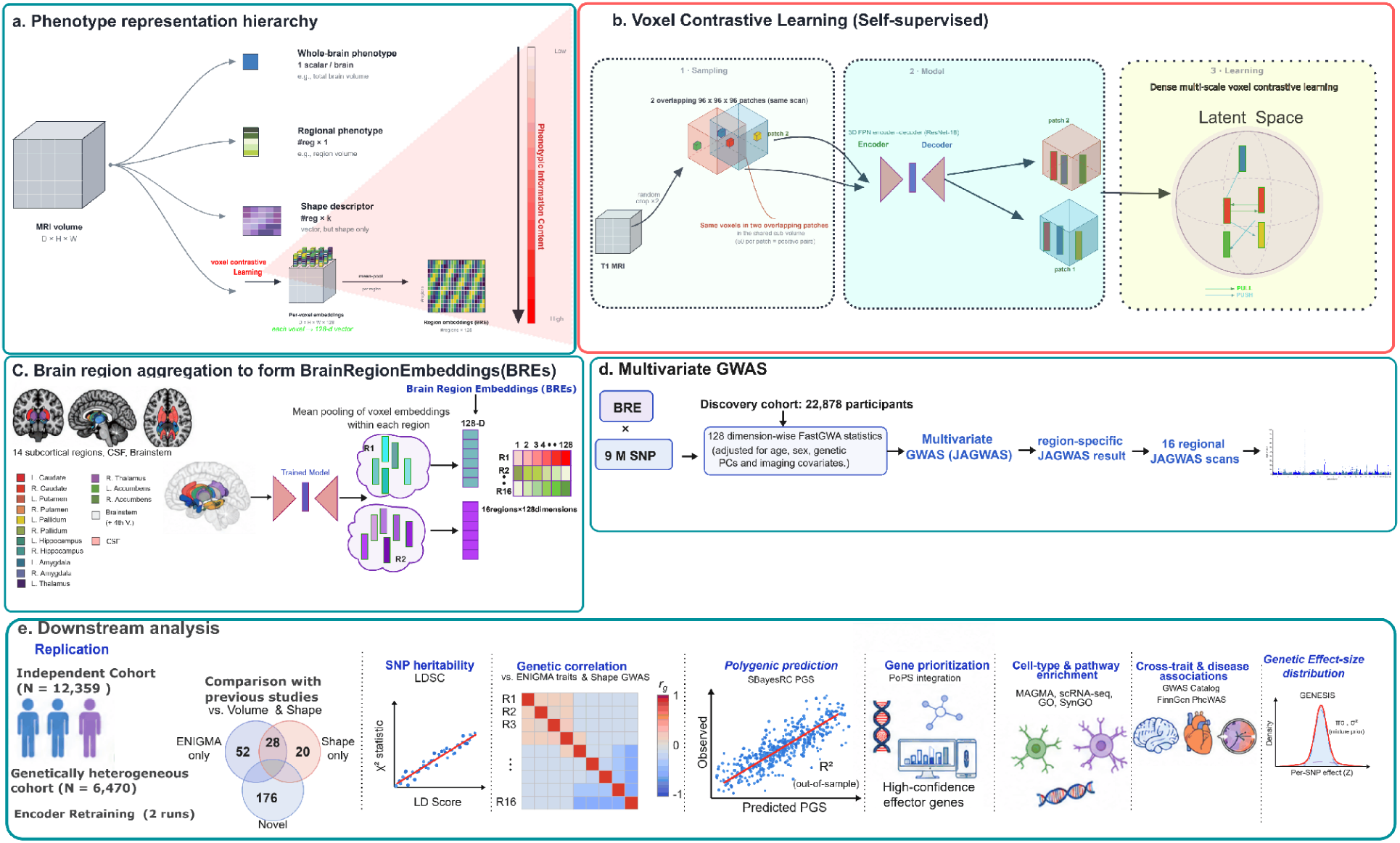
Overview of the BRAVE workflow. **a**, Phenotype hierarchy for a T1-weighted volume (D × H × W): one whole-brain scalar, one scalar per region, a per-region shape descriptor, or a 128-dimensional embedding at every voxel, mean-pooled within each region to give a brain-region embedding (BRE). The arrow indicates increasing phenotype richness. **b**, Self-supervised training scheme: two overlapping 96 × 96 × 96 patches cropped from the same scan (1), a 3D feature-pyramid encoder–decoder (2), and the contrastive objective (3), in which voxels shared between the two patches form positive pairs (pull) and the remaining voxels form negatives (push) in the latent space. **c**, Aggregation over 16 region masks : 14 bilateral subcortical structures, brainstem with fourth ventricle, and whole-brain cerebrospinal fluid (FSL FAST CSF tissue class), giving a 16 × 128 BRE matrix per participant; colours denote region. **d**, Multivariate GWAS of each region’s 128 BRE dimensions against approximately 9 million imputed variants in the discovery association cohort (N = 22,878), with the per-region minimum p-value across dimensions as the univariate baseline. **e**, Downstream analyses: replication in an independent cohort and in a genetically heterogeneous cohort outside the principal-component-defined White British cluster, reproducibility analysis with retraining model, novelty against prior subcortical volume and shape GWAS, SNP heritability, genetic correlation, polygenic prediction, gene prioritisation, cell-type and pathway enrichment, cross-trait and disease association, and effect-size distribution modelling. BRE, brain-region embedding; CSF, cerebrospinal fluid; GWAS, genome-wide association study.

## Results

### Brain-region embeddings capture anatomically structured variation

Regional pooling could potentially obscure fine-scale information encoded by voxel embeddings. We therefore visualized the 128-dimensional BREs for all 16 regions using UMAP (Fig. 2a). Fine-scale BREs formed distinct, anatomically coherent clusters, consistent with retention of region-specific information after aggregation. Because the encoder produces embeddings at two spatial resolutions, we next compared fine- and coarse-scale representations. Coarse-scale BREs showed greater inter-regional overlap (Supplementary Fig. S1a), and adding upsampled coarse-scale features to the fine-scale representation did not improve separation (Supplementary Fig. S1b). We therefore used fine-scale BREs for all subsequent analyses.

**Fig. 2.**
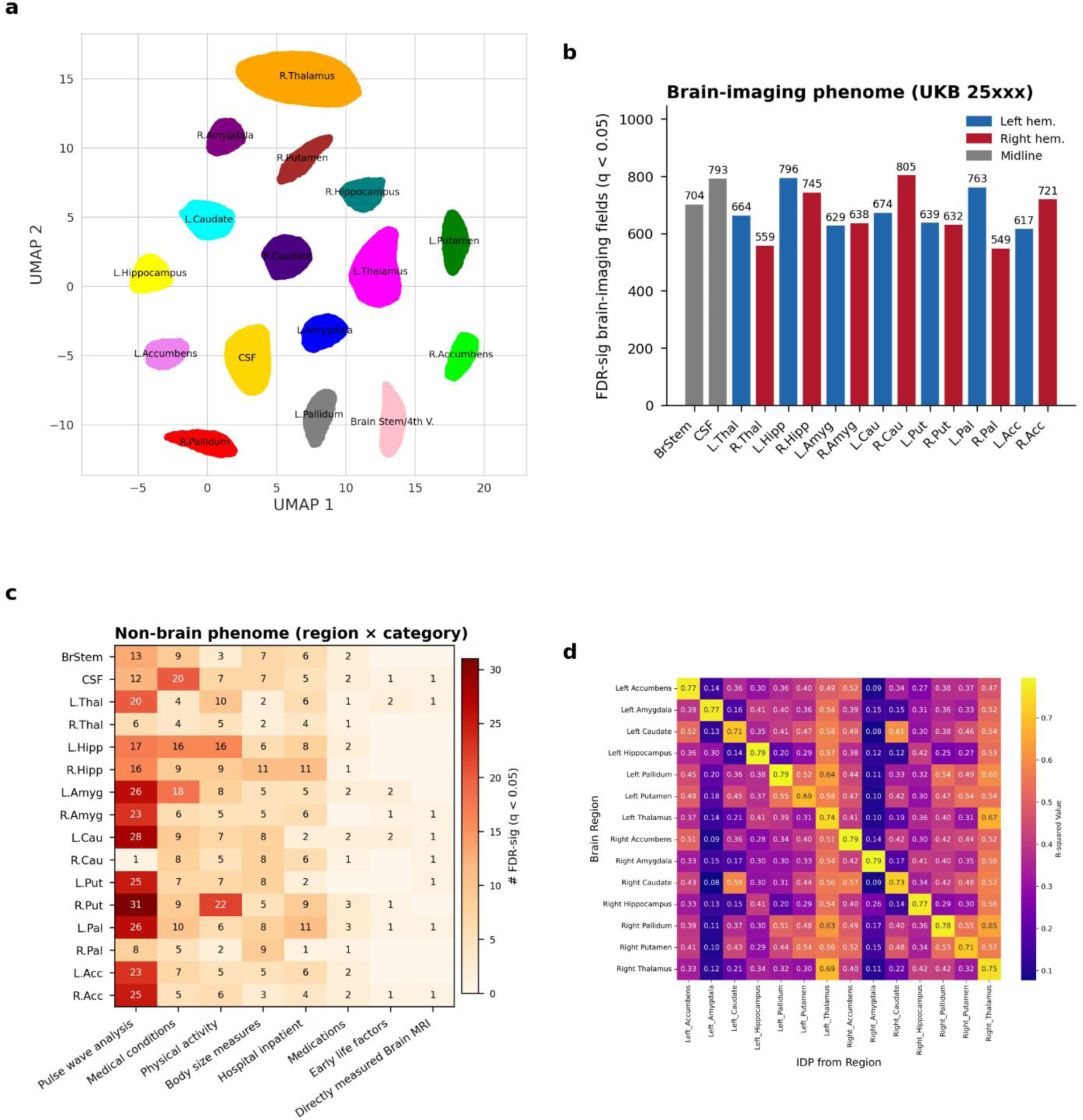
Self-supervised brain-region embeddings are anatomically structured and associate phenome-wide with brain and non-brain phenotypes. **a,** UMAP projection of 128-dimensional BREs from the discovery imaging cohort (N = 22,985) for all 16 regions. Each point represents one participant; colours indicate brain region. In panel a, "Brain Stem/4th V." denotes the combined brain stem and fourth ventricle region (FSL FIRST label 16); "CSF" denotes the whole-brain FSL FAST cerebrospinal-fluid tissue class. **b,** Per-region brain-imaging FDR-significant hit count (UK Biobank fields 25000–25999; q < 0.05) from PHESANT scans of the per-region BRE composite scalar; of 4,807 candidate UK Biobank phenotype fields, 1,249 met the validity criteria and were tested in each region, with age, age², sex, scanner site, head size and, where available, the corresponding regional FSL FIRST volume as covariates. Bars are coloured by hemisphere (blue = left, red = right, grey = midline); BrStem denotes the combined brain stem/fourth-ventricle parcel. **c,** Region × non-brain phenotype-category FDR-significant count heatmap (UK Biobank fields excluding 25000–25999; q < 0.05) from the same PHESANT scans. Cell text gives the per-region per-category significant-hit count. The 822 non-brain associations span 16 UK Biobank Showcase categories; the 8 most frequent are shown. **d,** Out-of-sample r² heatmap for prediction of the 14 bilateral subcortical volumes from each of the corresponding 14 regional BREs in the discovery imaging cohort. Diagonal elements (same-region prediction) range from 0.69 to 0.79. Per-region BRE-to-morphological-deformation-PC prediction is shown in Supplementary Fig. S3. Per-region BRE-derived age MAE and sex classification accuracy from the separate 10-fold cross-validated, head-size-adjusted analysis are shown in Supplementary Fig. S4. BRE, brain-region embedding; BrStem, brain stem/fourth-ventricle parcel; FDR, false discovery rate; MAE, mean absolute error; PHESANT, PHEnome Scan ANalysis Tool; UMAP, Uniform Manifold Approximation and Projection.

We next examined the pairwise correlation structure of the 128 BRE dimensions across regions as an independent measure of anatomical organization (Supplementary Fig. S2). Fine-scale BREs showed the strongest inter-regional correlations between bilateral homologues, including the left and right caudate, hippocampus, pallidum, putamen, and thalamus. In contrast, coarse-scale and combined representations showed more uniform inter-regional correlations and weaker bilateral structure (Supplementary Fig. S2b–c). Together with the UMAP results, these patterns supported the use of fine-scale BREs for subsequent analyses.

To characterize broader phenotypic associations of the BREs, we performed a phenome-wide scan of a per-region BRE composite. Of 4,807 candidate UK Biobank phenotype fields, 1,249 met the validity criteria and were tested in each region after adjustment for age, age², sex, scanner site, head size, and, where available, the corresponding regional FSL FIRST volume. Across the 16 regions, 11,750 associations passed a 5% Benjamini–Hochberg false discovery rate, including 822 associations outside the brain-imaging phenotype block (Fig. 2b,c; Supplementary Table S1; Supplementary Note 1). The non-brain associations varied across regions(Supplementary Fig. S47).

To assess how much conventional morphometric information is represented in BREs, we used each of the 14 bilateral regional BREs to predict the volumes of the 14 bilateral subcortical structures out of sample (Fig. 2d). Same-region predictions were strongest, with diagonal r² values ranging from 0.69 to 0.79; contralateral homologues and spatially adjacent structures also showed elevated prediction. We observed a similar anatomical pattern for deformation-derived shape features. Across the leading Jacobian-determinant components of each bilateral structure, the ipsilateral BRE generally provided the strongest predictions, with the contralateral homologue among the highest-ranked predictors (Supplementary Fig. S3). These results show that BREs retain substantial information captured by conventional regional volume and deformation-based shape measures.

BREs also contained information related to age and genetic sex. In 10-fold cross-validation with the UK Biobank head-size proxy included as a covariate, age-prediction mean absolute error ranged from 3.90 to 4.47 years across regions, while sex-classification accuracy ranged from 0.852 to 0.924 (Supplementary Fig. S4). CSF embeddings provided the best performance for both outcomes, with an age-prediction error of 3.90 years and sex-classification accuracy of 0.924.

To assess the contribution of contrastive training, we compared the BRAVE encoder with two ablation variants using the same regional aggregation and univariate FastGWA analysis (Supplementary Figs. S5–S8). The untrained model produced strongly overlapping regional representations, uniformly high inter-regional correlations (all r > 0.97), and no aggregate genome-wide significant loci. UDIP-Voxel, a reconstruction-based autoencoder trained without the contrastive objective(*35*), showed greater regional separation than the untrained model and yielded 33 aggregate loci. Under the same univariate FastGWA analysis, the contrastive BREs yielded 60 aggregate loci, 1.8-fold the UDIP-Voxel count. Applying JAGWAS to the contrastive BREs further increased discovery to 276 aggregate loci. These ablations indicate that contrastive training improved anatomical organization and univariate genetic discovery relative to the tested alternatives, while multivariate association testing provided an additional gain in locus discovery.

### Multivariate GWAS identifies 276 loci with regionally structured genetic architecture

We first assessed SNP heritability of the BRE dimensions using LDSC on FastGWA summary statistics. Mean h² across LDSC-qualified dimensions ranged from 0.068 in the right thalamus to 0.187 in the left caudate (Fig. 3e; Supplementary Fig. S9). The bilateral caudate and left hippocampus showed the highest mean h² (0.185–0.187 and 0.179, respectively), whereas the bilateral thalamus showed the lowest (0.068–0.090). Across individual BRE dimensions, h² ranged from 0.007 to 0.306. Among the 127 right-thalamus dimensions retained in the LDSC summary, the top-ranked dimension (QT40) had h² = 0.163 (Supplementary Table S2). LDSC intercepts remained close to 1.0 (0.98–1.03; mean 1.006; Supplementary Fig. S9), indicating limited evidence of confounding-related inflation.

**Fig. 3.**
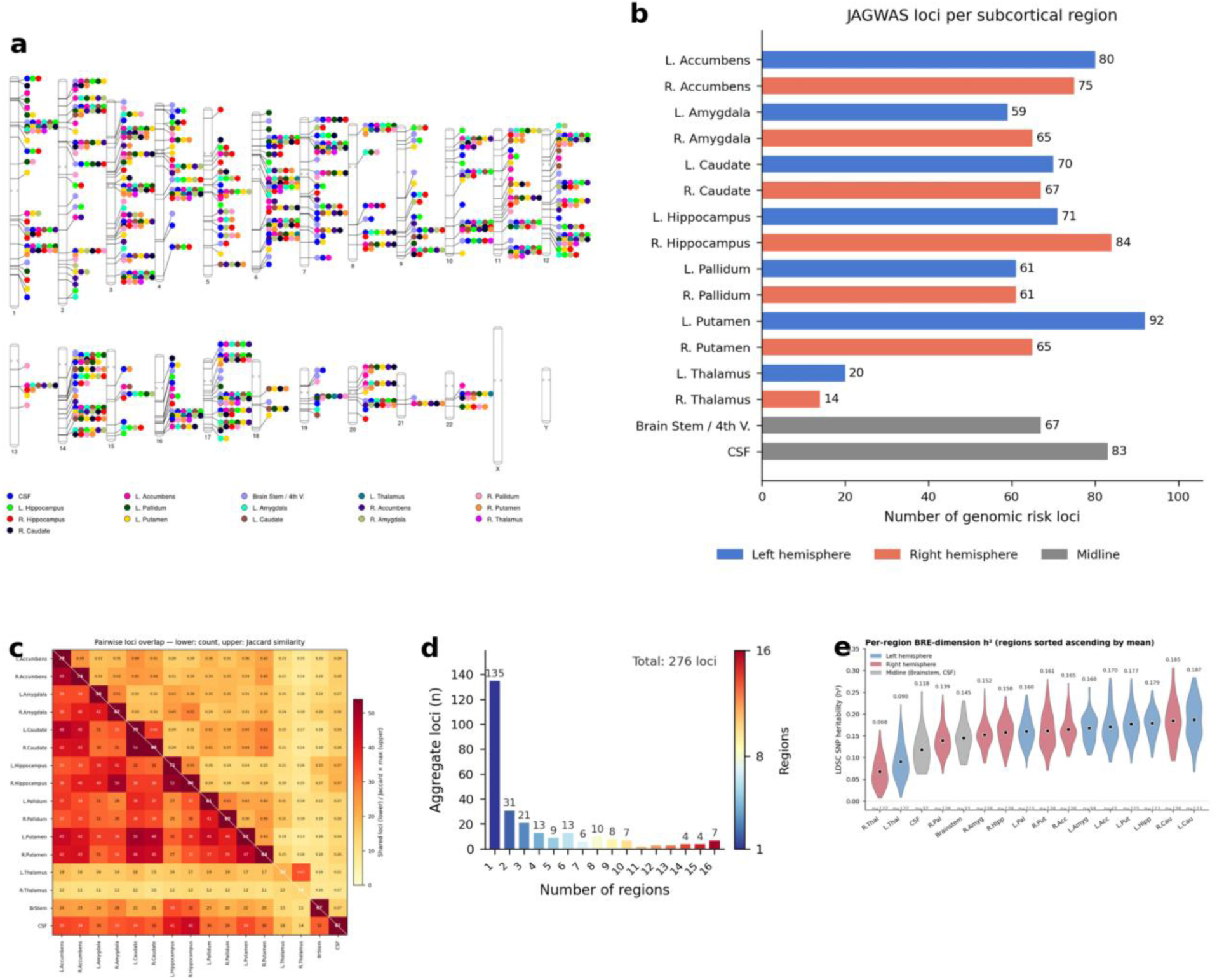
Genetic associations and heritability of BREs. **a**, Phenogram of per-region FUMA genomic risk loci on the autosomes (chromosomes 1-22; sex chromosomes were not tested), coloured by subcortical region. Each point is one genomic risk locus from a single region’s JAGWAS run at genome-wide significance. Per-region Manhattan plots are in Supplementary Figs. S13–S28. **b**, Per-region JAGWAS FUMA-defined locus counts, with regions ordered alphabetically and bilateral pairs adjacent. Bars are coloured by hemisphere: blue = left, red = right, grey = midline structures (Brain Stem / 4th V., CSF). Per-region summary statistics are in Table 1. **c**, Pairwise loci-sharing matrix for all 16 regions. Lower-triangle cells give the number of aggregate loci shared by each region pair; upper-triangle cells give the corresponding Jaccard similarity (|A ∩ B|/|A ∪ B|). Maximum Jaccard similarity: L/R Caudate = 0.659; minimum: L.Putamen x R.Thalamus = 0.128. **d**, Distribution of the 276 aggregate loci (AL-) by number of regions in which each locus was detected (1–16). Bars coloured blue (1 region) to red (16 regions). 135 loci (48.9%) are region-specific, 134 (48.6%) are shared across 2–15 regions, and 7 (2.5%) are pan-regional (16 regions). **e**, LDSC SNP heritability (h²) per region, shown as violin plots over LDSC-qualified BRE dimensions. Regional mean h² spans 0.068 (R.Thalamus) to 0.187 (L.Caudate); per-dimension LDSC h² estimates are in Supplementary Table S2.

**Table 1.** JAGWAS discovery summary across 16 analyzed brain regions. Aggregate loci (AL-) derived by merging overlapping per-region FUMA genomic risk loci (lead SNP p < 3.125 × 10⁻ ⁹ = 5 × 10⁻ ⁸/16). Aggregate-locus intervals are in Supplementary Table S3, and independent significant SNPs and positional genes are in Supplementary Table S31.

| **Metric** | **Value** |
|---|---|
| Aggregate loci (AL-) | 276 |
| Independent significant SNPs | 1,835 |
| Positional candidate genes | 634 |
| Per-region FUMA loci (range) | 14 (R.Thalamus) – 92 (L.Putamen) |
| Region-specific loci (1 region only) | 135 (48.9%) |
| Pan-regional loci (all 16 regions) | 7 (2.5%) |
| Regional mean h<sup>2</sup> (range) | 0.068 (R.Thalamus) – 0.187 (L.Caudate) |

We next applied JAGWAS(*40*) to the BRE matrix for each of the 16 regions in the discovery cohort (N = 22,878). JAGWAS combines the per-dimension FastGWA Z-scores while accounting for their residual correlation to test joint multivariate association across the retained dimensions (see “JAGWAS: joint multivariate association testing”, Materials and Methods). This approach can detect variants with association signals distributed across multiple BRE dimensions that do not reach genome-wide significance in any single dimension.

JAGWAS identified significant loci in all 16 regions, with per-region FUMA genomic risk-locus counts ranging from 14 in the right thalamus to 92 in the left putamen (Fig. 3b). The highest counts occurred in the left putamen (92), right hippocampus (84), CSF (83), and left accumbens (80). The phenogram showed loci distributed across the autosomes and across multiple regions (Fig. 3a).

Because the same genomic region could be detected in multiple regions, we merged overlapping per-region FUMA loci into non-overlapping aggregate loci (AL-) using their LD-expanded genomic intervals (see “FUMA annotation and aggregate loci merging”, Materials and Methods). This yielded 276 aggregate loci (Fig. 3d), comprising 1,835 independent significant SNPs and mapping to 634 positional genes (Table 1; independent significant SNPs and positional genes in Supplementary Table S31; aggregate-locus intervals in Supplementary Table S3; eQTL tissue distributions and chromatin-interaction mapping patterns in Supplementary Figs. S10–S11). Of the 276 aggregate loci, 135 (48.9%) were region-specific, 134 (48.6%) were shared by 2–15 regions, and 7 (2.5%) were pan-regional across all 16 regions (Fig. 3d).

As a univariate baseline, FastGWA minP tested each of the 128 BRE dimensions separately using the same BREs and discovery sample. This analysis identified 60 aggregate loci, whereas JAGWAS identified 276, or 4.6 times as many (Supplementary Fig. S12). This comparison shows that joint multivariate testing substantially increased locus discovery relative to dimension-wise testing.

Cross-regional sharing spanned region-specific to pan-regional patterns (Figs. 3c,d). Sensitivity analysis of the aggregate-locus merging criterion showed that the region-specific proportion decreased from 48.9% (135/276) under overlap-only merging to 45.7% (121/265) when loci separated by gaps of at most 250 kb were merged and 43.6% (109/250) with a 500-kb gap threshold, while the pan-regional count remained 7 under all three criteria (Supplementary Table S4).

Pairwise locus sharing was strongest between bilateral homologues. Jaccard similarity ranged from 0.43 for the left and right putamen to 0.66 for the left and right caudate, with the bilateral thalamus also showing high similarity (J = 0.62; Fig. 3c). Neither thalamus had a region-specific locus, and the left and right caudate each contributed only 4 region-specific loci out of 66–70 per-region loci. Brain stem and CSF, which lack bilateral counterparts in this analysis, had 25 of 67 (37%) and 17 of 82 (21%) region-specific loci, respectively (Supplementary Fig. S29).

Region-specific locus counts also varied across anatomical groups. Brain stem and CSF had the highest counts (25 and 17), basal-ganglia and medial-temporal regions had intermediate counts ranging from 1 to 20 loci, and neither thalamus had a region-specific locus (Supplementary Fig. S29).

For context, prior studies reported 254 loci for subcortical volumes in 74,898 European-ancestry participants(*21*), 72 loci from multivariate analysis of basal-ganglia nuclei in 34,794 participants(*22*), and 60 genetic loci from subcortical-shape GWAS in approximately 45,000 participants(*24*). These counts provide context for the scale of discovery but are not directly comparable because the phenotypes, sample sizes, and association methods differ.

### JAGWAS loci replicate across cohorts and are stable to encoder retraining

To evaluate independent replication, we reran JAGWAS in an independent UK Biobank cohort of 12,359 participants (fold 2, excluded from discovery) using the same 128-dimensional BREs (see "Participants and cohort" and "Aggregate locus replication testing", Materials and Methods). For each of the 276 aggregate loci, we tested the discovery lead SNP in the replication joint-test results for the region in which the lead SNP showed its minimum discovery p-value.

Of the 276 aggregate loci, 207 (75.0%) replicated at nominal significance (p < 0.05), 123 (44.6%) after Bonferroni correction across the 276 loci (p < 1.8 × 10⁻ ⁴), and 58 (21.0%) at genome-wide significance (p < 5 × 10⁻ ⁸), each tested in the region in which it was discovered. Allowing replication in any region contributing to a locus gave 217 (78.6%), 139 (50.4%), and 68 (24.6%), respectively. Three loci (1.1%) could not be tested because the minor-allele frequency of their lead SNP in the replication cohort (0.85–1.00%) fell below the 1% threshold of the joint test. Across the 1,259 of 1,263 region-level FUMA lead-SNP rows present in both datasets, discovery and replication −log₁ ₀ (p) values were positively correlated (Spearman ρ = 0.641; Fig. 4b), indicating that stronger discovery signals tended also to show stronger replication evidence. Full per-locus replication statistics are provided in Supplementary Table S5.

**Fig. 4.**
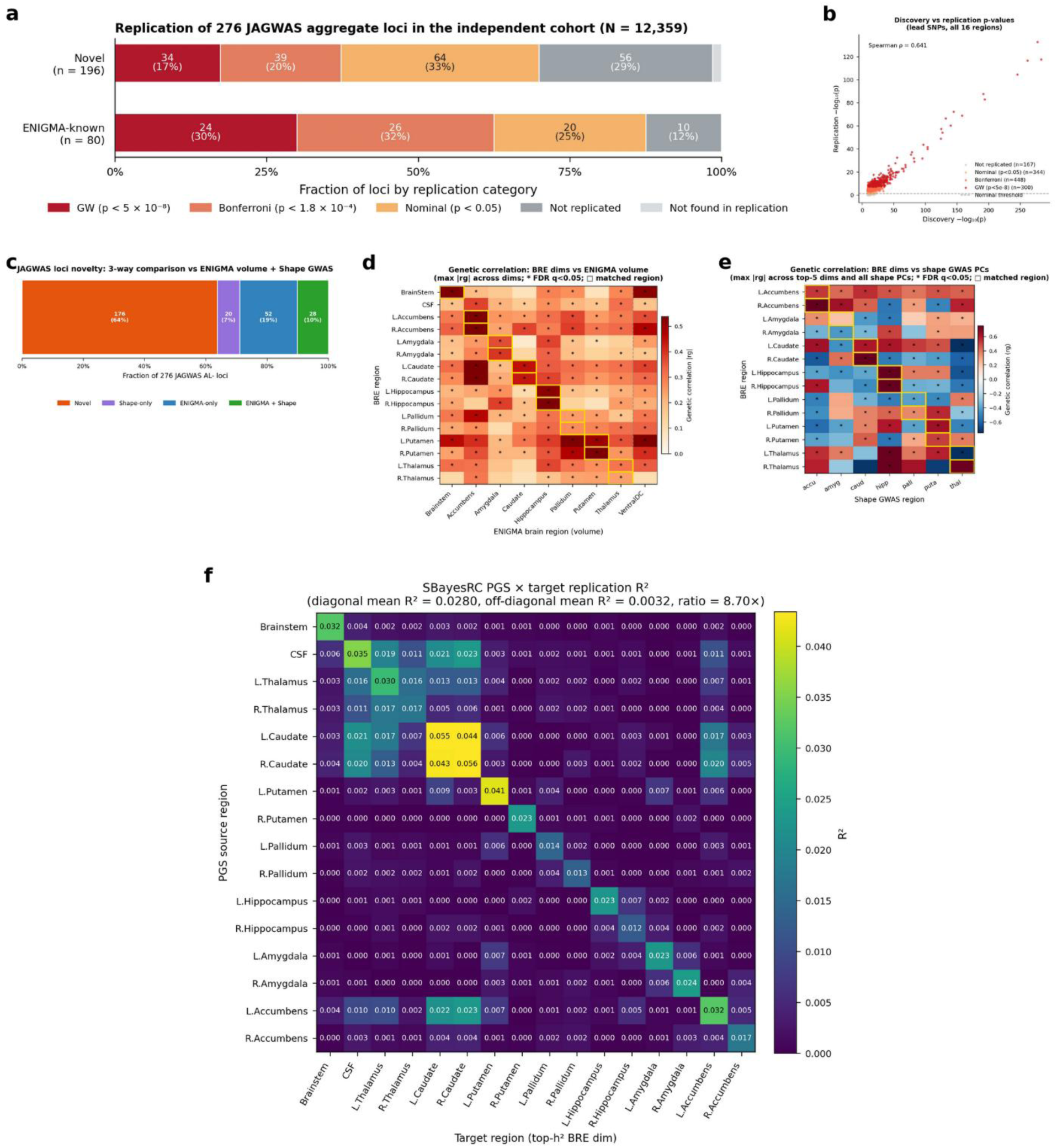
Replication and novelty of 276 JAGWAS aggregate loci. **a**, Horizontal stacked bars showing replication of the 276 JAGWAS aggregate loci in the independent cohort (N = 12,359), split by ENIGMA-known (n = 80) and novel-vs-ENIGMA (n = 196). Each locus was tested in the region in which it was discovered. Each bar partitions the row into five replication categories: genome-wide significant (GW, p < 5 × 10⁻ ⁸), Bonferroni-significant (p < 1.8 × 10⁻ ⁴), nominally replicated (p < 0.05), not replicated, and not found in the replication file. Counts and percentages are annotated within each stack. Overall totals across both rows: 58 GW, 65 Bonferroni, 84 nominal, 66 not-replicated, 3 not-found. **b**, Scatter of discovery vs replication −log₁ ₀ (p) for the 1,259 of 1,263 region-level FUMA lead-SNP rows present in both datasets (Spearman ρ = 0.641); points coloured by replication strength. **c**, Three-way novelty classification of 276 loci versus ENIGMA 2024 volume GWAS and shape GWAS: 176 novel (63.8%), 52 ENIGMA-only (18.8%), 20 shape-only (7.2%), 28 shared with both (10.1%). **d**, ENIGMA volume genetic correlation heatmap (16 BRE regions × 9 ENIGMA regions; ICV excluded from this matched-region view as it has no BRE counterpart; max |rg| over BRE dimensions carrying the minimum univariate p at FastGWA-minP loci within each region; *FDR q < 0.05; gold box = matched anatomical region). Columns ordered to reveal the diagonal enrichment (1.71×). e, Shape GWAS genetic correlation heatmap (14 matched BRE regions × 7 shape regions, max |rg| over the five BRE dimensions ranked highest by fastGWA-REML h² and all shape PCs; gold box = matched region). Maximum rg = 0.88 (R.Accumbens). **f***, Pairwise cross-region SBayesRC PGS R² matrix in the replication cohort (rows = PGS source region, built from the BRE dimension ranked highest by LDSC h² in each region; columns = target region, evaluated on that region’s BRE dimension ranked highest by LDSC h²). Replication N = 12,396–12,404 per cell.

Nominal replication was observed for 137 of 196 loci classified as novel relative to the ENIGMA 2024 volume GWAS (69.9%), compared with 70 of 80 ENIGMA-known loci (87.5%; Fig. 4a). Thus, a substantial proportion of the loci not detected in the prior volume GWAS showed independent replication, although the nominal replication rate was lower than for ENIGMA-known loci. Per-region replication rates are shown in Supplementary Fig. S30, with counts at genome-wide, Bonferroni-corrected, and nominal thresholds in Supplementary Table S6.

To assess generalisation beyond the White British genetic ancestry cluster, we recomputed JAGWAS in 6,470 UK Biobank participants outside that cluster, with no participant or first-degree-relative overlap with the discovery or replication cohorts (see “Generalisation to a genetically heterogeneous cohort”, Materials and Methods). This cohort design is similar to that used by Bao et al.(*20*) to assess generalisability of a genetically informed brain atlas. Of the 276 aggregate loci, 90 (32.6%) reached nominal significance, 19 (6.9%) survived Bonferroni correction, and 3 (1.1%) reached genome-wide significance (Supplementary Fig. S31c; Supplementary Table S7). Nominal replication was 6.5-fold higher than the 13.8 loci expected under the null. Per-region nominal replication rates in this cohort and the independent White British replication cohort are compared in Supplementary Fig. S31b.

Because the JAGWAS joint-test statistic does not encode effect direction, we also examined allelic-direction concordance. At each aggregate locus, we selected the BRE dimension with the smallest discovery p-value and compared the sign of its allelic effect between cohorts. Direction was concordant at 241 of 276 loci (87.3%; exact binomial p = 5.3 × 10⁻ ³⁹), and discovery and heterogeneous-cohort effect sizes were correlated at r = 0.673 (Supplementary Fig. S31a). Across 1,263 region-level lead SNPs, 1,130 were directionally concordant (89.5%; p = 2.2 × 10⁻ ¹⁹⁷), with an effect-size correlation of r = 0.818 (Supplementary Table S8). This threshold-independent directional analysis complements significance-based replication. The region-level concordance was similar to the 87.5% directional agreement reported by Bahrami et al.(*22*). Calibration analyses in the genetically heterogeneous cohort showed λ_GC values from 0.713 to 0.951 (median 0.853), with all 16 regions below 1.05 (Supplementary Fig. S32b; Supplementary Table S8). The regional correlation matrices alone closely predicted the observed λ_GC values (r = 0.9999; observed-to-predicted ratio, 1.006–1.009; Supplementary Fig. S32a; Supplementary Table S8), consistent with the expected conservative behavior of the JAGWAS statistic after eigenvalue clamping (see “JAGWAS: joint multivariate association testing”, Materials and Methods).

Together, the significance- and direction-based analyses provide evidence of generalisation beyond the White British genetic ancestry cluster. However, because the heterogeneous cohort was defined by exclusion from a single ancestry cluster and its ancestry-specific strata were too small for well-powered stratified analyses, these results do not establish transferability to any specific ancestry. This distinction is consistent with Xue et al.(*41*), who separately evaluated ancestry-shared and ancestry-specific brainstem associations across European- and East Asian-ancestry GWAS.

To assess stability to encoder retraining, we retrained the encoder twice from independent initialisations and repeated the full analysis (see “Encoder retraining and stability assessment”, Materials and Methods). The leading embedding subspace was highly reproducible across runs. Of 276 primary loci, 203 (73.6%) were recovered by both independently retrained encoders and 242 (87.7%) by at least one; the retrained runs yielded 355 and 325 aggregate loci. Among loci with stronger discovery evidence (lead-variant p < 3.125 × 10⁻ ¹⁰), 84.7% were recovered by both retrained encoders (Supplementary Note 2). These results indicate substantial, although not complete, stability, with continuous association patterns more stable than thresholded locus calls.

### BRE loci extend prior subcortical volume and shape GWAS

We assessed the 276 aggregate loci against two complementary prior GWAS resources: the García-Marín et al. subcortical volume GWAS(*21*) (N = 74,898; 10 regions) and a subcortical shape GWAS(*24*) reporting 57 aggregate loci across seven bilateral structures. Novelty was defined by genomic interval overlap with these prior loci using the LD-expanded locus boundaries described in Materials and Methods.

Relative to the ENIGMA 2024 volume GWAS, 196 of 276 JAGWAS loci (71.0%) did not overlap any of the 340 aggregate ENIGMA loci, whereas 80 (29.0%) overlapped previously reported loci (Fig. 4a,c). Thus, the BRE-based analysis recovered established subcortical-volume loci while identifying additional loci not detected in that prior study.

When both prior volume and shape GWAS were considered, 176 of 276 loci (63.8%) were novel to both resources; 52 (18.8%) overlapped ENIGMA only, 20 (7.2%) overlapped the shape GWAS only, and 28 (10.1%) overlapped both (Fig. 4c; Supplementary Table S9). Novelty remained 55.8% (154/276) when uniform ±500 kb windows were applied to both prior GWAS and 47.1% (130/276) with ±1 Mb windows (Supplementary Fig. S33). Novelty was more frequent among region-specific loci, with 105 of 135 (77.8%) classified as novel, whereas none of the seven pan-regional loci was novel (Supplementary Fig. S34).

To separate the contribution of the BRE phenotype from that of multivariate testing, we applied the same aggregation and novelty pipeline to univariate FastGWA-minP results from the same 128 BRE dimensions and 22,878-participant discovery cohort (see “Univariate-baseline aggregation and novelty”, Materials and Methods). This baseline yielded 60 aggregate loci, of which 34 (56.7%) were novel relative to ENIGMA 2024 and 20 (33.3%) were novel relative to both prior resources (Supplementary Fig. S35). Using the same BREs and cohort, JAGWAS increased the aggregate-locus count from 60 to 276 and the corresponding novelty proportions to 71.0% and 63.8%, respectively.

Among the 176 loci novel relative to the two comparator GWAS, screening against the FUMA-integrated GWAS Catalog release dated 29 November 2022 identified 44 loci (15.9% of all 276) with no cataloged association of any kind in that release and 58 (21.0% of all 276) with no brain-imaging GWAS association (see “GWAS Catalog novelty classification”, Materials and Methods; Supplementary Fig. S36; Supplementary Table S10).

To characterize how BRE genetic signal relates to conventional subcortical phenotypes, we estimated LDSC genetic correlations with prior volume and shape GWAS (see “LDSC genetic correlation: BRE vs prior subcortical GWAS”, Materials and Methods). For volume, anatomically matched pairs showed 1.71-fold higher |rg| on average than unmatched pairs, with the strongest matched correlation reaching |rg| = 0.71 (Fig. 4d). For shape, 885 of 1,890 anatomically matched BRE-dimension × shape-component pairs were FDR-significant, and the strongest matched correlation reached |rg| = 0.88 (Fig. 4e). Whole-genome polygenic scores predicted BREs in all 16 regions of the independent replication cohort (R² = 1.2–5.6%), and each region’s own score was the strongest predictor in 15 of 16 regions (see “Polygenic score validation”, Materials and Methods; Fig. 4f; Supplementary Figs. S51 and S52). Together, these analyses indicate substantial but incomplete genetic overlap with volume and shape, alongside region-specific polygenic predictability (Supplementary Note 3).

To characterize differences in genetic architecture between BREs and conventional volume phenotypes, we applied GENESIS to estimate effect-size distributions and project discovery at larger sample sizes (see “Effect-size distribution analysis with GENESIS”, Materials and Methods). The estimated causal-variant proportion was higher for BREs than for matched scalar volumes in 12 of 16 regions (Fig. 7). At a projected sample size of one million, the expected number of genome-wide-significant variants was higher for BREs in 13 of 16 regions (Supplementary Fig. S37), whereas the projected fraction of SNP heritability captured by those variants was higher for BREs in 6 of 16 regions (38%; Supplementary Fig. S53; Supplementary Note 3). Two regions, L. amygdala and R. accumbens, exceeded the matched volume on all three quantities. These comparisons should be interpreted in light of the different input sample sizes: 22,878 for BREs versus the larger ENIGMA meta-analysis.

### BRE loci converge on structural and developmental biological pathways

To characterize the cell types implicated by the 276 JAGWAS loci, we performed FUMA/MAGMA cell-type enrichment for each of the 16 regions using human scRNA-seq datasets spanning major brain regions(*42*–*44*) (see “MAGMA cell-type enrichment”, Materials and Methods). Mean structural-cell BETA_STD values were positive in all 16 regions (range, 0.014–0.072), whereas mean neuronal-cell BETA_STD values were negative in all 16 (−0.020 to −0.104; Supplementary Fig. S38; Supplementary Table S11). These pooled values are descriptive summaries because cell-type × dataset estimates are not statistically independent. Only one cell type classified as neuronal reached FDR significance: an upper-rhombic-lip population in one midbrain dataset, with positive coefficients in six regions (Supplementary Table S11). Structural cell types with positive coefficients included fibroblasts and leptomeningeal cells, astrocytes, oligodendrocytes, microglia, vascular endothelial cells, and ependymal cells.

Across regions, mean structural and neuronal BETA_STD values were strongly inversely related (Pearson r = −0.998; Fig. 5b), and leave-one-region-out analyses retained |r| > 0.996 in every subset (Supplementary Fig. S39). Because coefficients within each dataset were estimated relative to the same dataset-average expression covariate and the cell-type × dataset observations are not independent, we treat this relationship as descriptive rather than as independent inferential evidence. This profile differs from the neuronal cell-type expression enrichment reported for subcortical volume GWAS loci(*21*), while developmental morphogenesis terms have also been reported in subcortical shape GWAS(*24*). Together, these comparisons suggest that BRE-associated loci emphasize structural and developmental biology relative to scalar-volume associations, while retaining genetic overlap with conventional morphometric phenotypes (Supplementary Note 4).

**Fig. 5.**
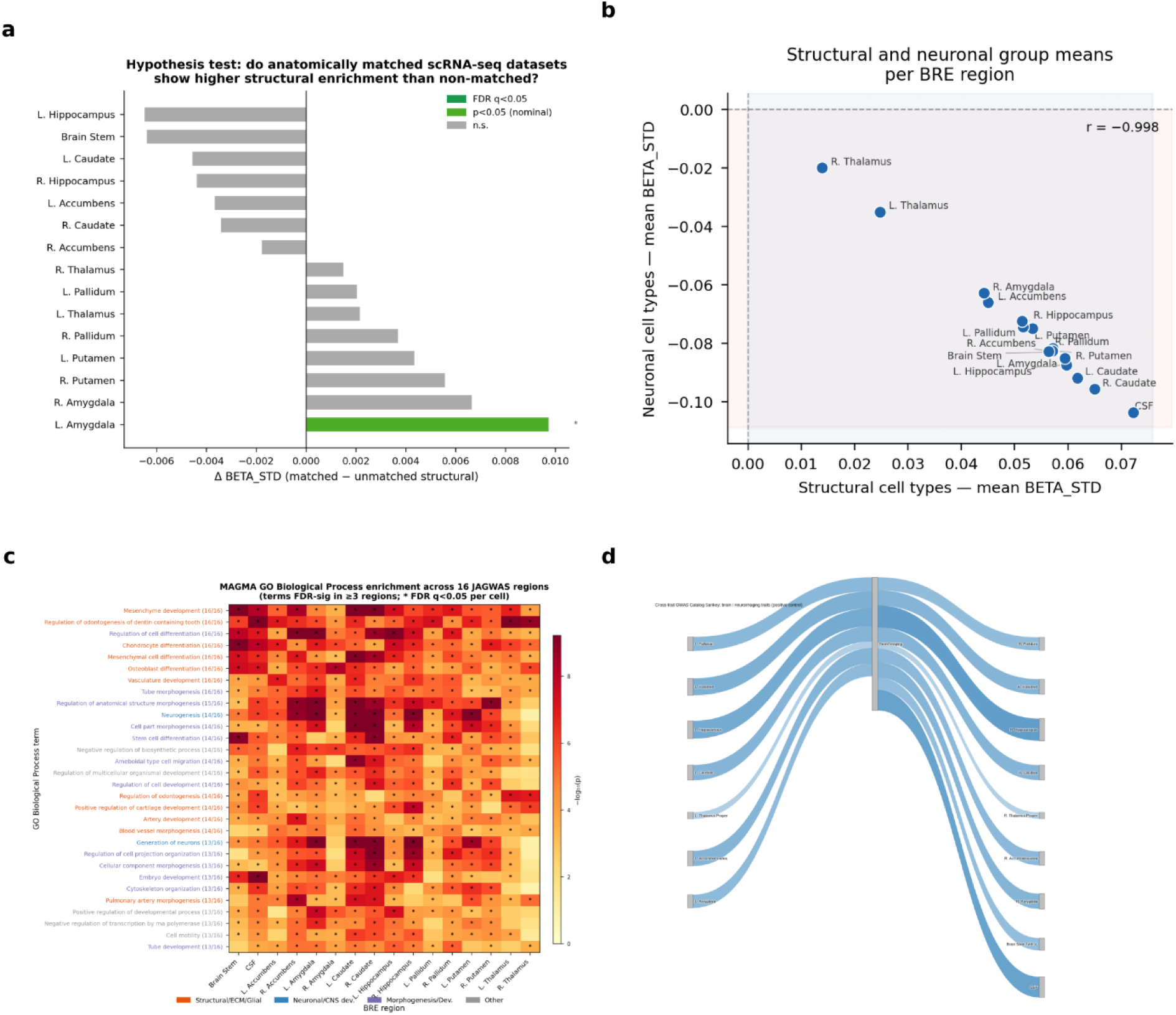
BRE loci converge on structural and developmental biological pathways. a, Per-region hypothesis test: difference in mean structural MAGMA enrichment score (BETA_STD) between anatomically matched and non-matched scRNA-seq datasets for each of 15 subcortical regions with available matched datasets (CSF excluded). Colours indicate FDR significance (green: q < 0.05; light green: p < 0.05 nominal; grey: non-significant). b, Cross-region scatter of mean structural BETA_STD (x-axis) versus mean neuronal BETA_STD (y-axis) for all 16 subcortical regions. Points fell uniformly in the lower-right quadrant (structural coefficients positive, neuronal coefficients negative; Pearson r = −0.998). The correlation is shown descriptively because cell-type × dataset estimates are not statistically independent. c, MAGMA GO Biological Process enrichment heatmap for the 379 terms FDR-significant in ≥ 3 regions, over all 16 subcortical JAGWAS runs. Colour encodes −log₁ ₀ (FDR q); rows ordered by breadth (number of regions). d, Cross-trait GWAS Catalog Sankey for the 21,221 brain and neuroimaging region-level GWAS Catalog records linked to 276 JAGWAS loci (r² ≥ 0.6 with IndSigSNPs; p < 9 × 10⁻ ⁶). The complementary non-brain trait associations are shown separately in Supplementary Fig. S40.

Matched-reference comparisons were non-significant in all 15 regions with an available anatomically matched single-cell dataset. Eight of 15 regions showed a positive matched-minus-unmatched difference in structural BETA_STD, but none survived FDR correction (minimum q = 0.22; Fig. 5a), providing no evidence for region-specific cell-type enrichment under this exploratory test. SynGO analysis returned no FDR-significant term in 13 of 16 regions; the three exceptions were left basal-ganglia regions sharing a postsynaptic-structure term (Supplementary Note 4; Supplementary Fig. S54). Thus, the dominant cell-type pattern was broadly shared across regions, with limited evidence for synaptic pathway enrichment.

### JAGWAS loci show cross-trait and disease pleiotropy

Linkage-disequilibrium-based overlap of the 276 JAGWAS loci with the NHGRI-EBI GWAS Catalog identified 88,787 region-level GWAS Catalog records (see “GWAS Catalog cross-trait analysis”, Materials and Methods). Of these records, 41,628 mapped to one of ten organ-system categories, while 47,159 (53.1%) fell outside those categories and were not summarized further. Brain and neuroimaging traits formed the largest categorized group, with 21,221 region-level records (Fig. 5d). Region- and category-level counts are provided in Supplementary Table S12, and non-brain associations are summarized in Supplementary Fig. S40.

Brain and neuroimaging traits accounted for 21,221 of the 41,628 categorized region-level GWAS Catalog records (51.0%; Fig. 5d). Among non-brain categories, metabolic traits had the largest number of region-level records (7,312), followed by cardiovascular (3,711), psychiatric (3,160), cognitive and educational (2,985), pulmonary (1,606), and neurological traits (858), with smaller numbers in hepatic, renal, and eye/vision categories (Supplementary Fig. S40). These results demonstrate broad cross-trait overlap of JAGWAS loci but do not by themselves establish downstream functional effects.

To examine disease associations of the JAGWAS loci, we queried the 276 aggregate-locus lead SNPs against 745 FinnGen R10 disease endpoints spanning psychiatric, neurological, cardiovascular, metabolic and endocrine, and eye diseases (see “FinnGen R10 PheWAS”, Materials and Methods; Supplementary Figs. S41–S42). We identified 168 genome-wide significant SNP–endpoint associations (p < 5 × 10⁻ ⁸) involving 105 unique disease endpoints. Cardiovascular disease had the largest number of associated loci (15 loci, 33 endpoints, 69 associations), followed by metabolic and endocrine conditions (12 loci, 23 endpoints, 37 associations), neurological diseases (12 loci, 22 endpoints, 28 associations), eye diseases (6 loci, 9 endpoints, 13 associations), and psychiatric disorders (5 loci, 18 endpoints, 21 associations; Supplementary Fig. S41). Region-level analysis showed that cardiovascular associations were most numerous for loci attributed to the putamen, hippocampus, accumbens, and amygdala, whereas brainstem loci contributed 9 cardiovascular associations from 5 loci (Supplementary Fig. S42). This distribution differs from the FinnGen PheWAS of brainstem volumetric loci reported by Xue et al.(*41*), although differences in phenotype definition and analysis limit direct comparison.

Gene Ontology Biological Process analysis identified 379 terms that were FDR-significant in at least three regions, including mesenchyme, extracellular-matrix, and vasculature-development terms enriched across all 16 regions (Fig. 5c; Supplementary Note 5). PoPS prioritization nominated 342 unique candidate effector-gene symbols at 100 of the 276 aggregate loci, including BMP4, WNT3, and PTCH1(Supplementary Figs. S57 and S58). The prioritized genes included members of developmental signaling pathways also represented among the GO results, although the prioritized gene set itself was not independently tested for pathway enrichment.

These analyses establish broad biological coherence but do not determine whether individual BRE regions show distinct cross-organ genetic relationships. Nearly half of the aggregate loci were region-specific (135/276, 48.9%; Supplementary Fig. S29), whereas the matched-reference cell-type analysis did not detect region-specific enrichment (0/15 FDR-significant; Fig. 5a). We therefore next tested whether BREs show genetic correlations with literature-selected retinal and cardiac phenotypes linked to specific brain regions.

### Literature-selected tests link thalamic BREs to retinal structure, with weaker evidence for cardiac traits

We first performed an untargeted screen across 10,240 BRE–trait pairs, comprising the five highest fastGWA-REML h²-ranked BRE dimensions per region crossed with retinal OCT or cardiac MRI phenotypes. No pair survived modality-wide FDR correction (Supplementary Note 4; Supplementary Figs. S55 and S56). We then tested 17 literature-selected BRE–OCT pairs and 15 literature-selected BRE–cardiac pairs based on prior anatomical and clinical literature: bilateral thalamus × bilateral GCIPL and bilateral RNFL for the lateral geniculate pathway(*45*); bilateral hippocampus × bilateral GCIPL and bilateral INL for Alzheimer disease-related retinal phenotypes(*46*, *47*); BrainStem × left RNFL as an OCT control; and bilateral hippocampus, bilateral amygdala and BrainStem × left-atrial maximum volume, minimum volume and ejection fraction for the cardiac analysis(*48*) (see “Hypothesis-driven cross-modal genetic correlation”, Materials and Methods). Because these pairs were not pre-registered, the literature-selected tests are exploratory. Multiple-testing correction was performed separately for the OCT and cardiac analyses (Supplementary Tables S14 and S15).

Among the 17 literature-selected OCT pairs, four survived Bonferroni correction for within-pair dimension selection followed by BH FDR correction (q < 0.05; Fig. 6a; Supplementary Table S14). All four bilateral thalamus × GCIPL pairs were significant: R.Thalamus × GCIPL_L (rg = 0.242, q = 0.0042), R.Thalamus × GCIPL_R (rg = 0.248, q = 0.0042), L.Thalamus × GCIPL_L (rg = 0.246, q = 0.0057), and L.Thalamus × GCIPL_R (rg = 0.217, q = 0.0191). Three further pairs had uncorrected p < 0.05: R.Hippocampus × INL_L (rg = −0.163, p = 0.0084), R.Hippocampus × INL_R (rg = −0.146, p = 0.0157) and R.Thalamus × RNFL_R (rg = 0.171, p = 0.034). Only R.Hippocampus × INL_L remained below 0.05 after Bonferroni correction for dimension selection (p = 0.042), and none survived FDR correction (q = 0.143, 0.222 and 0.413). The BrainStem × RNFL control pair was not significant (p = 0.44).

**Fig. 6.**
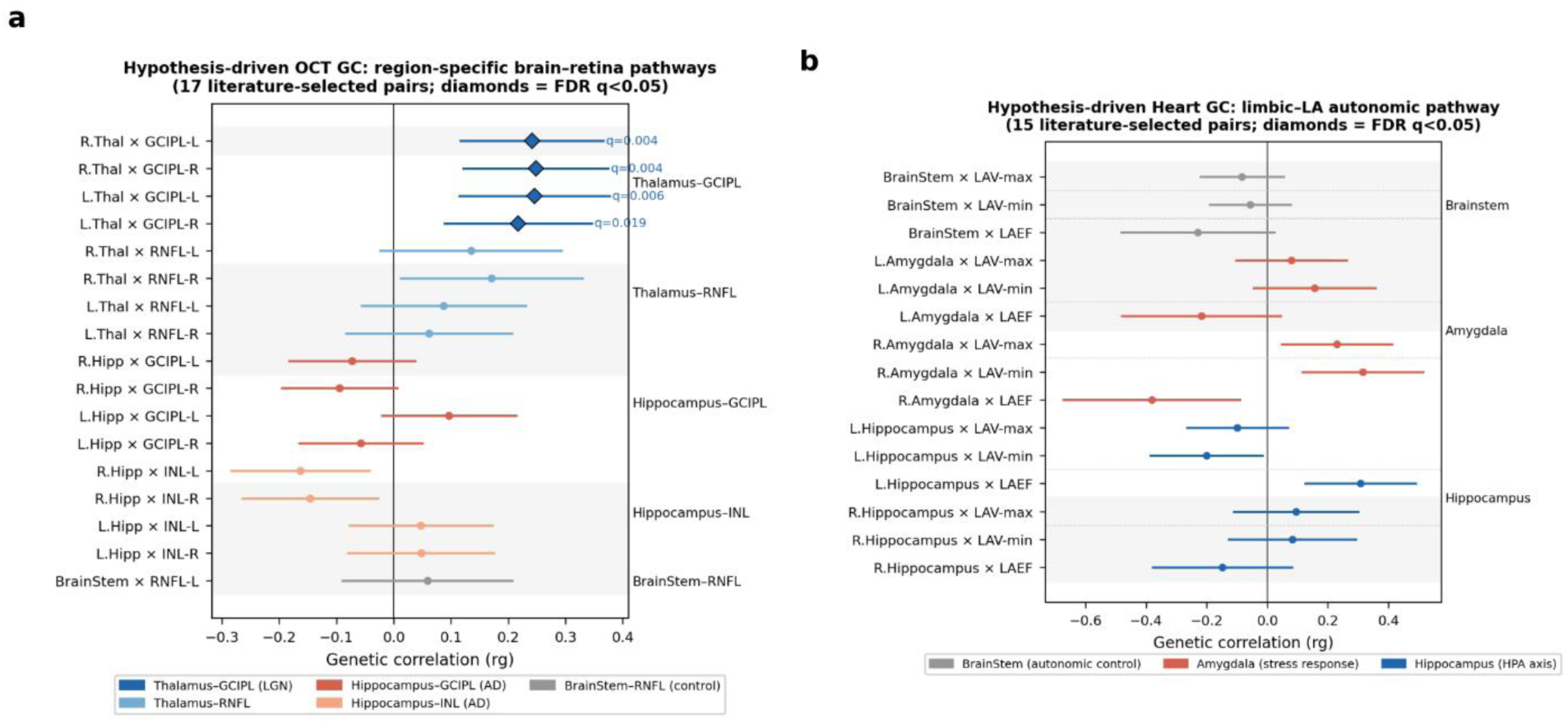
Literature-selected genetic correlations between BRE dimensions and retinal or cardiac phenotypes. a, Forest plot of genetic correlations (rg ± 95% CI) for 17 literature-selected BRE–OCT pairs. Pairs were grouped by hypothesis: LGN-related thalamus–retina pairs (bilateral thalamus × bilateral GCIPL, with bilateral thalamus × bilateral RNFL as a specificity control) and hippocampus–retina pairs motivated by Alzheimer disease retinal literature (bilateral hippocampus × bilateral GCIPL and bilateral hippocampus × bilateral INL), with BrainStem × left RNFL as a non-specific control. Points are colored by hypothesis group; diamonds mark pairs with FDR q < 0.05. All four bilateral thalamus × GCIPL pairs were FDR-significant (q = 0.0042–0.0191). R.Hippocampus × INL pairs had uncorrected p = 0.008–0.016 but did not survive correction (q = 0.143–0.222). b, Forest plot of genetic correlations (rg ± 95% CI) for 15 literature-selected BRE–cardiac pairs involving bilateral hippocampus, bilateral amygdala, and BrainStem with left-atrial phenotypes. No pair was FDR-significant. Two pairs remained below p = 0.05 after correction for dimension selection: L.Hippocampus × LAEF (rg = 0.31, uncorrected p = 0.001) and R.Amygdala × LAV_min (rg = 0.32, uncorrected p = 0.002), both with q = 0.071. BRE, brain-region embedding; CI, confidence interval; FDR, false discovery rate; GCIPL, ganglion cell + inner plexiform layer; INL, inner nuclear layer; LAEF, left atrial ejection fraction; LAV_max/LAV_min, left atrial volume (maximum/minimum); LGN, lateral geniculate nucleus; OCT, optical coherence tomography; rg, genetic correlation; RNFL, retinal nerve fiber layer.

**Fig. 7.**
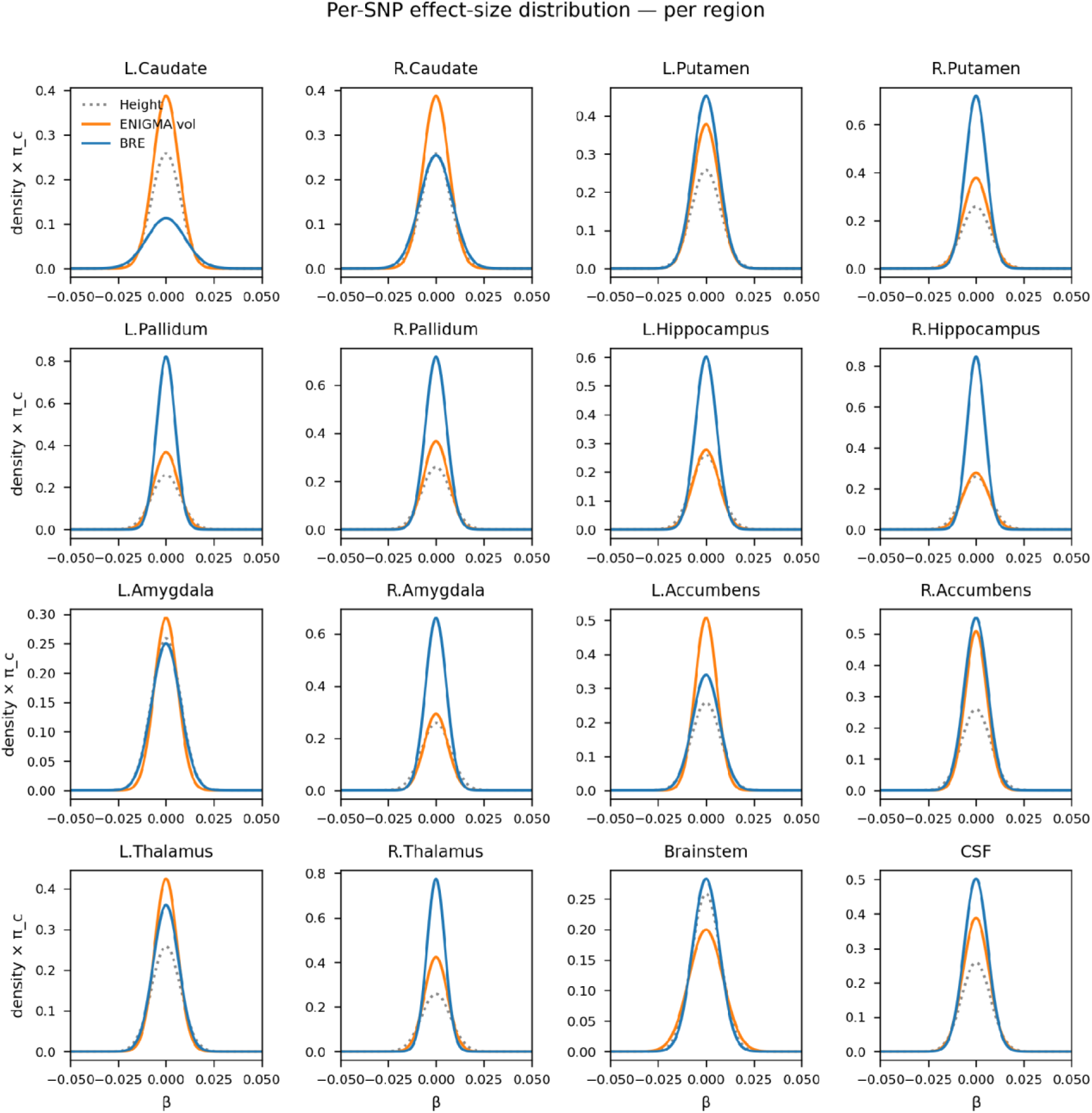
Effect-size distribution analysis of BREs vs scalar subcortical volumes. Per-SNP effect-size distribution density from the two-component GENESIS^52^ mixture-prior EM fit for each of the 16 BRE regions paired with its anatomically matched ENIGMA 2024 subcortical volume reference. Each subplot represents one anatomical region: BRE (blue solid) = the top LDSC-h²-ranked BRE dimension from discovery FastGWA summary statistics (N = 22,878); ENIGMA volume (orange solid) = the matched ENIGMA 2024 subcortical volume summary statistics from the larger ENIGMA meta-analysis; Height (grey dotted) = the bundled height GWAS reference distributed with GENESIS, repeated across panels as a scale anchor. The area under each plotted effect-size density equals π_c. Bilateral BRE regions are compared with the corresponding ENIGMA regional volume; CSF is compared with ENIGMA intracranial volume as the closest available head-size-related proxy. BRE π_c exceeded matched ENIGMA volume π_c in 12 of 16 regions.

The bilateral thalamus × GCIPL correlations are anatomically consistent with the lateral geniculate pathway, which receives input from retinal ganglion cells(*45*). The observed correlations (|rg| = 0.22–0.25) indicate shared genetic influences between thalamic BREs and GCIPL thickness. These results support a genetically coupled thalamus–retina relationship but do not by themselves establish a common developmental mechanism.

The right hippocampus × INL pairs had uncorrected p-values of 0.008–0.016 (|rg| = 0.15–0.16) but did not survive multiple-testing correction (q = 0.143 and 0.222). Prior OCT studies have reported INL thinning in presymptomatic familial Alzheimer disease carriers(*46*) and retinal histomorphometric changes in neuropathologically confirmed Alzheimer disease(*47*), providing context for the literature-selected hypothesis. The left hippocampus × INL pairs and all four hippocampus × GCIPL pairs were not significant after correction. Mean LDSC h² was higher for left than right hippocampal BRE dimensions (0.179 ± 0.003 versus 0.158 ± 0.003; p < 0.001; Fig. 3e; Supplementary Table S2), indicating that the nominal right-sided association did not coincide with higher average right-hippocampal heritability. Because the INL associations did not survive correction, their apparent laterality should be interpreted cautiously.

None of the 15 literature-selected cardiac pairs survived the corrected q < 0.05 threshold. Five pairs had uncorrected p < 0.05, and two remained below 0.05 after Bonferroni correction for dimension selection: L.Hippocampus × LAEF (rg = 0.308, SE = 0.093, p = 0.001; corrected p = 0.005) and R.Amygdala × LAV_min (rg = 0.316, SE = 0.102, p = 0.002; corrected p = 0.0095), with q = 0.071 for both (Fig. 6b; Supplementary Table S15). BrainStem × left-atrial traits and the corresponding contralateral comparisons were not significant. Mean LDSC h² was higher for the left than right amygdala (0.168 ± 0.004 versus 0.153 ± 0.003; p = 0.002; Fig. 3e; Supplementary Table S2), so the nominal right-amygdala association did not coincide with higher average right-amygdala heritability. These cardiac findings remain suggestive and require independent validation.

The two cardiac associations that remained below 0.05 after correction for dimension selection were motivated by literature linking limbic stress circuitry to cardiovascular phenotypes. Tawakol et al.(*48*) prospectively linked heightened amygdala activity to cardiovascular events through increased bone-marrow haematopoietic activity and arterial inflammation. However, because neither BRE–cardiac association survived multiple-testing correction, the present results should be regarded as hypothesis-generating rather than evidence for shared limbic–cardiac inflammatory remodelling or anatomical specificity.

To assess whether the cross-organ correlations might reflect broader shared disease genetics, we tested 797 BRE-dimension × trait correlations spanning ten brain-related traits: eight psychiatric and neurological disorders, neuroticism and sleep duration (Supplementary Note 4; Supplementary Fig. S43). No pair survived BH FDR correction (minimum q = 0.319). These null results do not establish pathway specificity; they indicate that no broad disorder-level genetic correlation was detected within the tested panel.

## Discussion

In 22,878 UK Biobank participants, multivariate GWAS of BREs across 16 regions identified 276 aggregate loci, with mean regional SNP heritability ranging from 0.068 to 0.187. In an independent cohort, 123 loci (44.6%) replicated at Bonferroni-corrected significance and 207 (75.0%) at nominal significance. Allelic direction was concordant for 241 of 276 loci (87.3%) in the genetically heterogeneous cohort. Under encoder retraining, 203 loci (73.6%) were recovered by both independently retrained encoders and 242 (87.7%) by at least one. Overall, 176 loci (63.8%) were novel relative to the ENIGMA subcortical-volume and Zhao et al. shape-GWAS comparator loci, and 135 (48.9%) were region-specific, whereas seven (2.5%) were detected across all 16 regions. Together, these findings show that region-level self-supervised representations recover a mixture of region-specific and shared genetic architecture that extends prior scalar and shape-based phenotypes.

Prior subcortical GWAS provide context for the signals recovered by BREs. García-Marín et al.(*21*) reported 254 loci for intracranial and subcortical volumes, whereas Zhao et al.(*24*) reported 60 lead variants from subcortical shape GWAS. Using the same BREs and discovery cohort as the multivariate analysis, the univariate FastGWA baseline identified 60 aggregate loci, including 34 (56.7%) not overlapping ENIGMA 2024 and 20 (33.3%) not overlapping either the volume or shape reference. JAGWAS(*40*) increased discovery to 276 loci, of which 176 (63.8%) were novel to both references; novelty was particularly frequent among region-specific loci (105/135, 77.8%). Primus et al.(*27*) identified 62 FUMA genomic risk loci using a multivariate spectral shape representation in 19,862 UK Biobank participants. These results extend to subcortical structures the recent finding that region-specific self-supervised representations increase locus discovery over classical morphometry for cortical folding(*37*), and complement multivariate GWAS of hand-crafted subcortical shape(*27*) and vertex-level GWAS of hippocampal shape(*30*). These studies differ in phenotype definition, sample size, and association method, so their locus counts are not directly comparable. Nevertheless, the same-cohort FastGWA analysis shows that BREs themselves contain genetic signal not represented by the prior volume and shape GWAS, while JAGWAS provides an additional gain from multivariate testing.

BREs retain substantial information represented by conventional morphometric phenotypes while capturing additional variation. Same-region out-of-sample volume prediction yielded r² values of 0.69–0.79, and genetic correlations reached |rg| = 0.71 with prior volume GWAS and |rg| = 0.88 with shape GWAS, indicating substantial but incomplete genetic overlap. Phenome-wide BRE associations also persisted after adjustment for head size and regional volume. In GENESIS analyses(*49*), the estimated causal-variant proportion was higher for BREs than for matched scalar volumes in 12 of 16 regions and the projected number of genome-wide-significant variants at N = 1,000,000 was higher in 13 of 16 regions, whereas the projected fraction of SNP heritability captured was higher in 6 of 16. These model-based comparisons support differences in genetic architecture between BREs and scalar volume phenotypes rather than uniformly greater projected performance for BREs, and the underlying GWAS input sample sizes differed.

Functional analyses emphasized structural and developmental biology. Mean structural-cell enrichment scores were positive across all 16 regions, whereas mean neuronal-cell scores were negative, and recurrent GO terms implicated extracellular matrix, morphogenesis, and vasculature development. This profile differs from the neuronal cell-type enrichment reported for prior subcortical volume GWAS loci(*21*). Together with the incomplete genetic overlap between BREs and conventional volume and shape phenotypes, these findings suggest that BRE-associated loci emphasize tissue-structural and developmental components of morphology without establishing a complete separation from neuronal biology.

Regional specificity was most evident at the locus level. Of the 276 aggregate loci, 135 (48.9%) were region-specific, and 105 of these 135 loci (77.8%) were novel relative to the two comparator GWAS, whereas none of the seven pan-regional loci was novel. In contrast, the matched-reference cell-type analysis did not detect region-specific enrichment. These results suggest that broadly shared structural and developmental pathways coexist with substantial regional heterogeneity in the genetic loci contributing to morphology.

The cross-organ analyses provided the strongest region-specific evidence for the thalamus–retina relationship: all four bilateral thalamus × GCIPL pairs survived multiple-testing correction and were anatomically consistent with the lateral geniculate pathway. By contrast, the right hippocampus × INL associations were nominal and did not survive correction. Prior studies reporting retinal changes in Alzheimer disease(*46*, *47*) and hippocampal atrophy in Alzheimer disease(*50*) provided biological motivation for this literature-selected comparison but do not validate the present association. The BRE–cardiac associations were also nominal only.

Although prior work links amygdala activity with cardiovascular events(*48*), these cardiac findings remain hypothesis-generating. Thus, the thalamus–GCIPL result provides exploratory, multiple-testing-corrected evidence for cross-organ genetic coupling, whereas the hippocampal and cardiac findings require independent confirmation.

Comparison with prior brainstem GWAS provides useful context for the cardiovascular findings. Xue et al.(*41*) reported genetic relationships between brainstem volumes and cardiovascular traits. In our FinnGen PheWAS, cardiovascular associations were more numerous among loci assigned to several limbic and striatal regions than among brainstem loci, but these counts arise from different regional locus sets and do not establish a distinct physiological pathway.

Moreover, neither literature-selected BRE–cardiac genetic correlation survived multiple-testing correction. The present data therefore do not establish a limbic-specific alternative to brainstem autonomic genetic architecture; larger studies will be needed to determine whether the observed regional differences are reproducible.

Several limitations should be considered. First, BREs are obtained by averaging voxel-level embeddings within predefined regional boundaries. Although they retain substantial volume and deformation information, this aggregation removes explicit within-region spatial organization and therefore cannot localize associations to subfields or focal deformations. Second, individual embedding dimensions are not anatomically labeled, limiting direct biological interpretation of a dimension and placing greater weight on downstream genetic and functional annotation. Third, whole-genome polygenic scores generated with SBayesRC(*51*) explained 1.2–5.6% of BRE variance across regions in the independent replication cohort. This supports polygenic predictability but remains insufficient for individual-level prediction. Fourth, the cross-modal genetic correlations quantify shared genetic architecture rather than directional causal effects.

Mendelian randomization was not pursued because the JAGWAS statistic is non-directional and the BRE dimensions are unlabeled representation axes. Fifth, discovery was restricted to the UK Biobank White British genetic ancestry cluster. Although directional concordance was high in the genetically heterogeneous cohort, its ancestry-specific strata were too small for well-powered analyses, so transferability to any specific ancestry remains untested and requires larger ancestry-diverse replication cohorts. Sixth, novelty was assessed against two comparator GWAS; overlap with more recent subcortical analyses, including brainstem(*41*) and shape-spectrum(*27*) GWAS, was not evaluated.

A further limitation is that retraining stability was assessed with only two independently initialized encoders. Although 242 of 276 loci (87.7%) were recovered by at least one retrained encoder, two retraining runs cannot characterize the full distribution of seed-to-seed variation. Additional independent training runs would provide a more precise estimate of representation and locus-discovery stability.

Three additional technical caveats remain. First, association testing used a Bonferroni-corrected genome-wide threshold of 5 × 10⁻ ⁸/16 for the 16 regional JAGWAS scans; an empirical permutation-based calibration of the full discovery procedure was not performed. Independent replication supports the robustness of many loci but does not replace such calibration. Second, although the FastGWA models included several imaging-acquisition covariates, residual confounding from unmeasured or incompletely modeled image-quality factors cannot be excluded. Third, FUMA chromatin-interaction mapping incorporated Hi-C datasets from both brain and non-brain tissues. These mappings contribute to locus annotation and to analyses that explicitly use FUMA-mapped genes, but they do not determine the MAGMA competitive gene-set results reported here.

In summary, BRAVE combined voxel-level contrastive representations, regional aggregation, and multivariate GWAS to identify 276 aggregate loci across 16 brain regions, including 176 loci (63.8%) not overlapping loci from the ENIGMA subcortical-volume meta-analysis or the Zhao et al. shape GWAS, and 135 region-specific loci. PoPS prioritized 342 unique candidate effector-gene symbols at 100 loci, while cell-type and pathway analyses emphasized structural and developmental biology. Independent replication, generalization analyses, and encoder retraining supported the robustness of a substantial fraction of the genetic findings, while the cross-organ analyses provided exploratory, multiple-testing-corrected evidence for thalamus–retina genetic coupling and more tentative evidence for hippocampal–retinal and limbic–cardiac relationships.

The representation-and-aggregation framework could in principle be extended to other imaging modalities and organ systems, but this remains to be evaluated empirically. Larger ancestry-diverse cohorts, additional encoder retraining, and independent cross-organ replication are important next steps. Together, these results establish BREs as a complementary high-dimensional phenotype for studying shared and region-specific genetic architecture of subcortical morphology.

## Materials and Methods

### Participants and cohort

We obtained T1-weighted MRI scans from the UK Biobank(*52*) (Data-Field 20252, “T1 structural MRI NIFTI”). Scans were acquired predominantly on Siemens Skyra 3T scanners with a 32-channel head coil at 1-mm isotropic resolution, and the T1 image from each participant’s first imaging visit (UK Biobank instance 2) was used.

A mixed-ancestry imaging cohort of 6,130 participants, non-overlapping with the GWAS cohorts, was allocated to brain-region embedding (BRE) encoder development (see “Brain region embedding encoder training”, Materials and Methods; Supplementary Fig. S44). Fourteen allocated participants had no preprocessed image; of the remaining 6,116, 4,586 contributed training images and 1,530 formed a held-out monitoring partition. The analyzed GWAS cohorts comprised 35,237 participants (22,878 discovery and 12,359 replication) classified as White British using UK Biobank Data-Fields 21000 and 22006. We excluded participants with discordant recorded and genetic sex (Data-Fields 31 and 22001) and participants who had withdrawn consent as of 21 August 2023. No participant was shared between the encoder-development and GWAS cohorts.

The White British GWAS cohort was partitioned into discovery and replication sets. Within the discovery allocation, 22,985 participants had available imaging and regional masks, 22,916 also had a complete BRE composite and age and sex records and were used for the phenome-wide analysis, and 22,878 additionally had imputed genotypes and complete GWAS covariates and were used for association analyses. Of 12,868 participants allocated to replication, 443 distinct participants involved in 457 discovery–replication relative pairs with kinship coefficient > 0.0442 were excluded, leaving 12,425. A further 20 participants were absent from the imputed-genotype file used for analysis, leaving 12,405 genotyped participants with BRE phenotypes; 46 had no record in the final covariate files, leaving 12,359 participants for replication association analysis. Cohort-specific demographic characteristics are reported in Supplementary Table S16.

### Imaging preprocessing and 16-region segmentation

We processed T1-weighted scans using the UK Biobank standard imaging pipeline(*53*), including defacing, brain extraction with FSL BET, bias-field correction with FSL FAST, and 12-degree-of-freedom linear registration to MNI-152 space with FSL FLIRT. Voxel intensities were Z-score normalized after excluding background voxels. Imaging phenotypes were not residualized during preprocessing; covariate adjustment was applied at the genome-wide association stage (see “FastGWA: single-phenotype GWAS and univariate minP baseline”, Materials and Methods).

We applied image-level quality control using two UK Biobank T1 metrics: inverted contrast-to-noise ratio (Data-Field 25735) and T1-to-standard-template discrepancy (Data-Field 25736). Scans were drawn from a quality-controlled image set screened on these two metrics before participants were partitioned into the encoder-development and GWAS cohorts.

Regional masks were derived from the FSL FIRST-based segmentation outputs used in the UK Biobank pipeline(*54*). We analyzed bilateral putamen, caudate, nucleus accumbens, pallidum, hippocampus, amygdala, and thalamus, yielding 14 bilateral regional masks, together with a combined brainstem/fourth-ventricle parcel and a cerebrospinal-fluid (CSF) parcel, for 16 regions in total. Because brainstem and fourth ventricle were represented as a single parcel in these segmentation outputs, they were analyzed together and referred to as “Brain Stem” throughout the manuscript.

The cerebrospinal-fluid region was label 1 (CSF) of the UK Biobank FSL FAST hard tissue segmentation, moved to MNI-152 linear space with the participant’s linear transformation and nearest-neighbour interpolation, without thresholding or morphological processing; it is a single whole-brain mask that includes ventricular and sulcal CSF.

### Brain region embedding encoder training

We trained the brain-region embedding (BRE) encoder on the 4,586 training images from the encoder-development cohort described above (see “Participants and cohort”, Materials and Methods) using a self-supervised contrastive objective. The encoder was a 3D Feature Pyramid Network (FPN) with a modified 3D ResNet-18 backbone adapted from the SAM framework for radiological imaging41. Volumetric 96 × 96 × 96 patches were passed through the backbone and FPN top-down pathway, comprising 1 × 1 × 1 lateral convolutions, trilinear upsampling, and 3 × 3 × 3 smoothing. The network produced 128-dimensional voxel embeddings at two spatial resolutions: fine scale (48 × 48 × 48) and coarse scale (6 × 6 × 6; Supplementary Fig. S45).

Training used an equally weighted joint InfoNCE objective(*39*) at the voxel and instance levels. For the voxel-level objective, 50 voxels per patch at corresponding spatial locations in two overlapping patches from the same scan formed positive pairs. Negative samples were drawn from non-overlapping regions, with hard-negative mining requiring a minimum spatial separation of patch radius 3. For the instance-level objective, voxel embeddings within each patch and resolution were average-pooled to form global patch representations; overlapping patches from the same scan formed positive pairs. Negatives comprised the remaining patches in the mini-batch and a momentum-encoded memory bank of 2,500 previous representations with momentum coefficient β = 0.90. InfoNCE temperatures were 0.3 for the voxel-level objective and 0.4 for the instance-level objective.

The encoder was trained in single precision on two GPUs with distributed data-parallel synchronization using AdamW (maximum learning rate, 0.005; weight decay, 0.008; batch size, 4). We used a one-cycle learning-rate schedule updated once per mini-batch, with 30% warm-up and initial and final division factors of 80 and 1,000, respectively. Gradients were clipped by value at 1.5. The epoch-7 checkpoint was selected during training on an apparent plateau of the training loss (Supplementary Fig. S46); training continued to the scheduled 40 epochs, over which the loss declined slowly further. A held-out partition of 1,530 participants, disjoint from the 4,586 participants contributing training images, was evaluated once per epoch. Its losses were recorded but were not used by any checkpoint-monitoring, early-stopping, or learning-rate rule. The encoder was implemented in PyTorch Lightning v1.9.5.

### Brain region embedding extraction

We generated brain-region embeddings (BREs) by applying the trained encoder (see “Brain region embedding encoder training”, Materials and Methods) to each participant’s preprocessed T1-weighted MRI volume in linear MNI-152 space. Before inference, the 182 × 218 × 182 image was zero-padded to 192 × 224 × 192 voxels. The whole-volume encoder produced a fine-scale feature map of 96 × 112 × 96 voxels and a coarse-scale feature map of 12 × 14 × 12 voxels, each with 128 channels. Each feature map was independently upsampled by trilinear interpolation to the padded 192 × 224 × 192 image grid, after which the padding was removed to restore correspondence with the original 182 × 218 × 182 image and anatomical masks.

We evaluated fine-scale, coarse-scale, and combined representations. The combined representation was the element-wise sum of the upsampled fine- and coarse-scale feature maps. For each representation, the 128-dimensional voxel embeddings were mean-pooled without weighting over all voxels within each of the 16 anatomical masks, yielding one 128-dimensional BRE per region and participant. Fine-scale BREs showed the clearest inter-regional separation and bilateral correlation structure and were therefore used for all subsequent analyses (Supplementary Figs. S1–S2).

### Brain region embedding characterization

We visualized the 128-dimensional BREs across all 16 regions in the 22,985 participants assigned to the discovery imaging cohort using joint UMAP(*55*). Participant-region BREs were standardized jointly before projection, and UMAP was run with the default umap-learn parameters (15 nearest neighbors, minimum distance 0.1, Euclidean metric).

We evaluated prediction of age and genetic sex from each region’s 128 BRE dimensions in the 22,916 discovery participants with complete BRE, age, and sex records using 10-fold cross-validation. Age was modeled by linear regression and evaluated using mean absolute error, whereas genetic sex was modeled by logistic regression and evaluated using classification accuracy. UK Biobank Data-Field 25000, the volumetric scaling factor relating the T1 head image to standard space, was included as an additional predictor to account for overall head size. Predictor variables were standardized separately within each cross-validation fold, with the scaler fitted only to the training partition and then applied to the held-out partition (Supplementary Fig. S4).

To quantify conventional volumetric information captured by the BREs, we predicted each of the 14 bilateral subcortical volumes (UK Biobank Data-Fields 25011-2.0 to 25024-2.0, using the imaging-visit value and the first repeat-imaging value where the imaging-visit value was missing) from each of the 14 bilateral regional BREs in the 22,985-participant discovery imaging cohort. Each volume was multiplied by the UK Biobank volumetric scaling factor (Data-Field 25000-2.0) before modeling. For each BRE-target pair, ordinary least-squares regression with an intercept was evaluated using five-fold cross-validation with shuffled folds and random seed 42. BRE dimensions and target volumes were standardized using training-fold statistics only. Prediction performance in each held-out fold was quantified as the squared Pearson correlation (r²) between observed and predicted values and then averaged across the five folds. Fig. 2d displays the resulting 14 × 14 matrix; its diagonal r² values range from 0.69 to 0.79.

We separately assessed deformation-derived morphology using the inverse nonlinear warp field between MNI-152 template space and each participant’s native T1 space, obtained from the UK Biobank imaging pipeline(*53*). For each participant we computed the voxel-wise Jacobian determinant of this warp (FSL fnirtfileutils), which measures local volume expansion or contraction. Jacobian values within each of the 14 bilateral subcortical structures of the Harvard–Oxford subcortical atlas (maximum-probability map thresholded at 50%) were standardized and subjected to principal-component analysis, and the first 10 components (PC₀ –PC₉) were retained per structure. For each target component, we predicted the component score from the 128-dimensional BRE of each of the 16 regions by ordinary least-squares regression under 5-fold cross-validation, standardizing predictors and target with training-fold statistics, and quantified performance as the out-of-sample coefficient of determination (R²) averaged across folds. For the 12 non-thalamic target structures, the 20 left- and right-thalamus Jacobian components were included as additional predictors in every model; thalamic targets were predicted from the BRE alone. This yielded one R² profile across source BRE regions for each target-region component (Supplementary Fig. S3). This deformation analysis provided a complementary measure of regional morphology to the surface-based shape phenotypes used in prior subcortical shape GWAS(*24*).

### Per-region phenome-wide association scan

We performed a per-region phenome-wide association scan adapted from PHESANT(*56*) to characterize associations between BREs and UK Biobank phenotypes. For each of the 16 regions, we selected the five BRE dimensions ranked highest by LDSC SNP heritability, z-scored these dimensions across participants, and calculated their unweighted mean to obtain one composite value per participant. This LDSC-based ranking was specific to the phenome scan; the cross-modal genetic-correlation analyses used the separate fastGWA-REML h² ranking described in their respective Materials and Methods sections.

The composite was evaluated against 4,807 candidate UK Biobank phenotype fields in the 22,916 discovery participants with complete composite, age, and sex records. We excluded 10 fields used in the analysis design (Data-Fields 31, 34, 21003, 21022, 53, 54, 21001, 21002, 22006, and 22009). After removing UK Biobank missing-value codes (−1, −3, −7, −11, −13, −818, 999, and −999), phenotypes with at least 200 valid observations were classified as binary when they had two unique values with at least 50 cases and 50 controls, ordinal when they had 3–20 unique values, and continuous otherwise. Continuous phenotypes were rank-based inverse-normal transformed before regression. These criteria yielded 1,249 valid phenotype tests per region.

Continuous and ordinal phenotypes were analyzed by ordinary least-squares regression, whereas binary phenotypes were analyzed by logistic regression with sandwich standard errors and Wald tests. Each model included age, age², sex, scanner site (Data-Field 54-2.0; one-hot encoded with the first level as the reference), and the UK Biobank volumetric scaling factor (Data-Field 25000-2.0) as a head-size proxy. For the 14 bilateral FIRST regions and the combined brainstem/fourth-ventricle region, we additionally adjusted for the corresponding regional volume (Data-Fields 25011-2.0 to 25025-2.0). The whole-brain FAST-CSF region was analyzed without a regional-volume covariate because the available ventricular CSF volume fields do not correspond to the whole-brain FAST-CSF mask. Benjamini–Hochberg correction was applied separately within each region across its valid phenotype tests, with q < 0.05 considered significant. For summary and display, each significant field outside Data-Fields 25000–25999 was assigned its UK Biobank Showcase category, with the touchscreen and verbal-interview “Medical conditions” categories combined and hospital inpatient summary fields grouped as “Hospital inpatient”.

### Ablation: encoder training variants

To assess whether the genetic signal depended on voxel-level contrastive training rather than the network architecture alone, we compared the BRAVE encoder with two ablation variants using the same 3D Feature Pyramid Network architecture, 16-region aggregation pipeline, and FastGWA univariate association procedure. The first was an untrained model with randomly initialized weights and no optimization. The second was UDIP-Voxel(*35*), a voxel-resolution reconstruction autoencoder adapted from the UDIP framework. Its encoder matched the BRAVE contrastive backbone, whereas its decoder was trained by minimizing mean-squared reconstruction error on the input patch without a contrastive loss.

We compared the resulting representations using UMAP structure, embedding-correlation patterns, and FastGWA/FUMA locus yield (Supplementary Figs. S5–S8). All three representations were evaluated using the same downstream regional aggregation and univariate GWAS pipeline.

### Encoder retraining and stability assessment

#### Retraining

We trained two additional encoders from independent random initializations under fixed seeds 1 and 2; the primary encoder had been trained without a fixed seed. The seeds controlled Python, NumPy, and PyTorch random-number generators, data ordering, data-loader worker streams, and random patch and positive-voxel sampling. The pipeline used no additional data augmentation. The architecture, contrastive objective, optimizer, batch size, number of GPUs, gradient clipping, and OneCycle learning-rate schedule matched the primary run. The learning-rate schedule was configured for 40 epochs, but each retrained encoder was trained through epoch 7 only (zero-based; eight training epochs), so that the analyzed checkpoint occurred at the same optimizer step and learning-rate position as the primary epoch-7 checkpoint. GPU execution was not fully deterministic. For each retrained encoder, we extracted BREs using the same whole-volume inference procedure as for the primary encoder and repeated single-dimension FastGWA, joint multivariate testing, and locus definition using the same genotype source, covariates, sparse relatedness matrix, and association settings as in the primary analysis.

#### Agreement between representations

For each region, participant × 128 embedding matrices were column-centered before comparison. Canonical correlations were calculated as the singular values of Q_XᵀQ_Y, where Q_X and Q_Y are orthonormal bases obtained by reduced QR decomposition of the two centered embedding matrices; all 128 canonical correlations were retained. Linear centered kernel alignment (CKA) was calculated as ‖XᵀY‖²_F/(‖XᵀX‖_F‖YᵀY‖_F), without bias correction. We additionally calculated the mean absolute Pearson correlation between identically indexed dimensions and, for each dimension, its largest absolute correlation with any dimension of the other encoder. Comparisons between the two retrained encoders used 22,999 participants for whom discovery-set BREs were extracted, comprising the 22,985 discovery-cohort participants and 14 imaged participants not assigned to any study cohort. Comparisons with the primary encoder used the 22,998 participants with primary BREs, with participants showing non-finite embeddings excluded within the affected regions.

#### Reference distributions

Null distributions and bootstrap intervals were evaluated for the comparison between the two retrained encoders. A permutation null was generated by shuffling participant rows of one embedding matrix and recalculating CKA over 1,000 permutations per region. A region-specific cross-region null compared each region from the first retrained encoder with each of the other 15 regions from the second retrained encoder, including the contralateral homologue, and was summarized by its mean, standard deviation, and maximum. A spectrum-matched surrogate null used 200 random matrices preserving each region’s singular-value spectrum. Precision of the observed CKA was assessed by resampling participants with replacement using the same resampled indices for both matrices over 1,000 replicates; percentile intervals were defined by the 2.5th and 97.5th percentiles. Spectral concentration was summarized by the participation ratio (Σ_iλ_i)²/Σ_iλ_i², where λ_i are the eigenvalues of the between-participant covariance of the 128 BRE dimensions; values were calculated separately for the two retrained encoders and averaged by region.

#### Convergence

A held-out partition of 1,530 participants, disjoint from the 4,586 participants contributing training images, was evaluated once per epoch during the primary and retraining runs. The held-out losses were recorded but were not used by any checkpoint-monitoring, early-stopping, or learning-rate rule. We examined the per-epoch fine-scale voxel, coarse-scale voxel, and instance-level InfoNCE terms for the training and held-out partitions. Representation change within each retrained run was assessed using CKA between epochs 5 and 6 and between epochs 6 and 7. Cross-encoder agreement was also evaluated across checkpoints from epochs 5–7. These epoch-to-epoch analyses used 6,000 participants with BREs extracted at all three epochs.

#### Association statistics

For each pair of encoder runs, we calculated a pooled Pearson correlation of −log₁ ₀ P from the joint multivariate test over all region × variant observations. Variants were matched by chromosome and position and restricted to those present in all three encoder runs. Correlations were calculated both across all eligible observations and among observations reaching the study-wide threshold P < 3.125 × 10⁻ ⁹ in either run of the comparison. For each region and run, genomic inflation was calculated by converting the median JAGWAS P value to the corresponding χ²₁ ₂ ₈ quantile and dividing it by the median of the χ²₁ ₂ ₈ distribution; values were then summarized across the 16 regions.

#### Locus recovery

Loci for the retrained encoders were called from summary statistics using an in-house reimplementation of the FUMA locus-definition procedure used for the primary analysis. Independent significant variants were defined at r² < 0.6, lead variants at r² < 0.1, candidate variants at P < 0.05, and loci within 250 kb were merged; the MHC region was excluded and the 1000 Genomes Phase 3 European reference panel was used. Regional loci were subsequently merged across the 16 regions by joining overlapping intervals, following the primary aggregation procedure. The local implementation was validated against the primary FUMA output and, for one region of one retrained encoder, against the FUMA web implementation. A primary locus was considered recovered when its aggregate interval overlapped a locus called in the retrained run. As a sensitivity analysis, recovery was alternatively defined by a retrained-run lead variant within 250 kb of the primary lead variant. Loci whose primary lead variant reached P ≤ 3.125 × 10⁻ ¹⁰ were also evaluated separately. For each primary locus not recovered by a retrained run, we recorded the minimum P value attained by its lead variant across that run’s 16 regional joint tests and compared it descriptively with the corresponding minimum for 50,000 variants drawn at random, without matching, from variants tested in both retrained runs, separately for each run. With two retrained encoders, these analyses characterize two independent draws of retraining variability rather than its full distribution.

The retraining and stability analyses are reported in Supplementary Figs. S48–S50, Supplementary Tables S17–S22, and Supplementary Note 2.

### Genotyping and quality control

We obtained genome-wide genotypes from the UK Biobank imputed dataset (version 3, Category 100319), phased and imputed by the UK Biobank against the HRC and UK10K reference panels. Genome-wide analyses were restricted to an existing list of 8,902,170 autosomal rsIDs, corresponding to 8,931,083 variant records in the analysis dataset. During FastGWA, variants with minor allele frequency < 0.0001 or per-cohort missingness > 0.10 were removed using the program’s default filtering, leaving 8,925,988 variants in discovery and 8,925,870 in replication.

### Sparse genomic relatedness matrix

We constructed the sparse genomic relatedness matrix (GRM) used by FastGWA from the UK Biobank pairwise kinship table. We retained pairs above the file’s kinship threshold of 0.5⁴·⁵ ≈ 0.04419, the same threshold used for the kinship-based replication exclusion (see "Participants and cohort", Materials and Methods). Off-diagonal kinship coefficients were scaled by 2, diagonal entries were set to 1, and the resulting matrix was written in GCTA sparse-GRM format.

### FastGWA: single-phenotype GWAS and univariate minP baseline

We tested genome-wide association separately for each of the 128 BRE dimensions in each region using FastGWA(*57*) in the discovery cohort with GCTA v1.94.1. FastGWA uses a sparse-GRM-based mixed model to account for population structure and cryptic relatedness (see "Sparse genomic relatedness matrix", Materials and Methods). Variant-level filters were MAF > 0.0001 and per-cohort missingness < 0.10, consistent with the GWAS-stage filtering described above. Each analysis used 256 threads and random seed 0.

Each association model included 22 quantitative covariates. Demographic and genetic covariates were the top 10 genetic principal components (PC0–PC9), age, age², sex × age, and sex × age². Imaging covariates were the volumetric scaling factor (UKB Data-Field 25000), image-quality covariate Data-Field 25735, and four table-position and head-positioning measures (Data-Fields 25756–25759). Imaging-visit date and its squared term (Data-Field 53 and 53²) were also included. Recorded sex (Data-Field 31) and imaging assessment centre (Data-Field 54) were included as categorical covariates. Together, these covariates adjust for demographic and genetic structure as well as scanner site, image quality, head positioning, and acquisition timing.

For the univariate FastGWA minP baseline, we retained the minimum p-value across the 128 dimension-specific tests for each variant. To account for testing 128 dimensions across 16 regions, we used a genome-wide significance threshold of p < 5 × 10⁻ ⁸/(128 × 16) = 2.44 × 10⁻ ¹¹. FUMA genomic risk loci were then defined using the same locus-calling procedure as for JAGWAS, but at this univariate threshold.

### JAGWAS: joint multivariate association testing

JAGWAS(*40*) computes the multivariate association statistic T = zᵀR⁻ ¹z for each genetic variant. Here, z is the vector of marginal Z-scores from the retained dimension-specific FastGWA analyses. R was the Pearson correlation matrix of residuals from dimension-wise GMMAT linear mixed models fitted with the association covariates and sparse relatedness matrix, estimated separately within each cohort on participants with covariate and relatedness records (22,916 in discovery and 12,379 in replication before dimension-specific missing-phenotype removal). The corresponding FastGWA Z-scores were based on 22,878 and 12,359 genotyped association participants, respectively. Participants with missing phenotypes were omitted within the affected dimension, and correlations used pairwise-complete residuals.

Dimensions without a usable FastGWA output or residual fit were omitted, so the joint test combined 127–128 dimensions per region in discovery and 117–128 in replication. Under the standard unregularized null with d retained dimensions, T follows a chi-squared distribution with d degrees of freedom. The statistic therefore tests whether a variant is associated with any linear combination of the retained BRE dimensions and can aggregate modest effects distributed across dimensions that do not individually reach genome-wide significance.

JAGWAS was run with a minor-allele-frequency threshold of 1%: a variant was tested only if its allele frequency in the cohort-specific FastGWA output lay strictly between 0.01 and 0.99. This left 8,126,209 of 8,925,988 variants in discovery and 8,126,943 of 8,925,870 in replication, identically in every region.

Before inversion, we regularized R using relative eigenvalue clamping. After eigendecomposition R = VΛVᵀ, eigenvalues below tol = λ_max × 10⁻ ⁵ were clamped to tol. This caps the condition number of the matrix used for inversion at 10⁵. In R⁻ ¹, each clamped direction therefore contributes 1/tol rather than 1/λₖ, preventing near-singular directions from dominating the joint statistic. When clamping is active, the resulting statistic is a weighted sum of chi-squared components rather than exactly χ²(d), and the clamp lowers the null mean of T below the nominal d degrees of freedom. P-values were nevertheless evaluated against the nominal chi-squared reference for the retained dimensionality, making the test conservative when clamping is active.

We applied JAGWAS independently to each of the 16 regions in both the discovery and replication cohorts. For replication, R was re-estimated from replication-cohort residuals using the replication-specific participant set and retained dimensions, so the discovery correlation structure was not carried into the replication analysis. Because the correlation matrix was estimated entirely within the replication cohort, the replication genetic test remained independent of the discovery phenotypic correlation structure.

### FUMA annotation and aggregate loci merging

We submitted the per-region JAGWAS summary statistics for all 16 regions to FUMA v1.5.2(*58*). Analyses used MAGMA v1.08(*59*), the 1000 Genomes Phase 3 European reference panel, GWAS Catalog release e0_r2022-11-29, ANNOVAR (2017-07-17), Ensembl gene annotations v102, and genome build GRCh37/hg19. The major histocompatibility complex region was excluded from SNP2GENE locus definition and gene mapping but remained included in MAGMA gene analysis; gene mapping was restricted to protein-coding genes. For JAGWAS, independent significant SNPs were variants with p < 3.125 × 10⁻ ⁹ that were mutually independent at r² < 0.6, and lead SNPs were the subset mutually independent at r² < 0.1.

Candidate variants were defined at p < 0.05 and r² ≥ 0.6 with an independent significant SNP; 1000 Genomes reference variants absent from the GWAS summary statistics were also included. Genomic risk loci were formed from these LD blocks, with blocks separated by no more than 250 kb merged into a single locus. For the FastGWA minP baseline, the same locus-definition parameters were used at p < 2.44 × 10⁻ ¹¹; MAGMA and gene mapping were not run for the baseline. Positional gene mapping used a ±10-kb window. eQTL mapping used 26 brain eQTL datasets: eQTL Catalogue BrainSeq; PsychENCODE; ten BRAINEAC tissues (CRBL, FCTX, HIPP, MEDU, OCTX, PUTM, SNIG, TCTX, THAL and WHMT) plus the across-tissue average (aveALL); and 13 GTEx v8 brain tissues (Amygdala, Anterior Cingulate Cortex BA24, Caudate basal ganglia, Cerebellar Hemisphere, Cerebellum, Cortex, Frontal Cortex BA9, Hippocampus, Hypothalamus, Nucleus Accumbens basal ganglia, Putamen basal ganglia, Substantia Nigra and Spinal Cord cervical c-1). Only significant SNP–gene pairs were used for eQTL mapping. Chromatin-interaction mapping used eight datasets: PsychENCODE enhancer–promoter links and promoter-anchored loops; adult and fetal cortex from Giusti-Rodriguez et al. 2019; and dorsolateral prefrontal cortex, hippocampus, left ventricle and right ventricle from GSE87112. Interactions were filtered at FDR < 1 × 10⁻ ⁶. Promoters were defined as 250 bp upstream to 500 bp downstream of the transcription start site, and Roadmap epigenomes E053, E054, E067–E074, E081 and E082 were used for annotation. For positional, eQTL and chromatin-interaction mapping, candidate SNPs were additionally filtered by overlap with any of 34 selected PsychENCODE and BOCA brain regulatory annotation datasets. These three mapping strategies were used for gene annotation and did not determine genomic-risk-locus boundaries. MAGMA competitive gene-set analyses used genome-wide gene-level statistics rather than being restricted to genes mapped through the positional, eQTL or chromatin-interaction strategies.

We merged per-region FUMA genomic risk loci across all 16 regions into non-overlapping aggregate loci. Loci on the same chromosome were merged when their genomic intervals overlapped, using an iterative greedy merge on the running interval end. The same aggregation procedure was applied separately to the FastGWA minP loci. To assess sensitivity to the aggregation criterion, we repeated the analysis while additionally merging loci separated by gaps of at most 250 kb or 500 kb.

### SNP heritability estimation

We estimated SNP heritability (h²) of BRE dimensions using LD Score regression (LDSC v1.0.1) (*60*) applied to single-phenotype FastGWA summary statistics. LDSC estimates h² from the regression of chi-squared statistics on per-SNP LD scores, with the intercept providing an estimate of confounding inflation. We used pre-computed European LD scores (1000 Genomes Phase 3) as the reference panel. We retained completed LDSC estimates when h² was non-negative. Usable estimates were available for 33–115 dimensions in eight regions, for 127 dimensions in each thalamus because one completed negative estimate per thalamus was not retained in the parsed summary, and for all 128 dimensions in the remaining six regions. Accordingly, regional LDSC means and LDSC-based rankings were calculated over the available non-negative estimates rather than a complete 128-dimension set in every region. Left–right differences in mean per-dimension LDSC h² were tested with a two-sample Student’s t-test across the available estimates of the two regions.

FastGWA-REML also produces per-dimension h² estimates during the GWAS run (GCTA v1.94.1 (*57*, *61*)), and we used two distinct heritability rankings according to the downstream analysis. For genetic-correlation analyses of subcortical shape, brain disorders, retinal OCT, and cardiac MRI traits, dimensions were ranked by the fastGWA-REML heritability reported by GCTA for each single-dimension association analysis, with dimensions whose REML estimate reached P < 0.05 ranked first. For the phenome-wide scan, SBayesRC and composite-PGS analyses, and GENESIS effect-size analysis, dimensions were ranked by LDSC h² among the available non-negative LDSC estimates. The two rankings selected largely different dimensions: their top-five sets shared at most one dimension in any region. All heritability values reported in the manuscript text are LDSC estimates.

### Jaccard loci-sharing

We quantified cross-regional locus sharing using pairwise Jaccard similarity across the 16 regions. An aggregate locus was attributed to a region if that region contributed at least one FUMA genomic risk locus to the aggregate locus. For regions A and B, with corresponding aggregate-locus sets A and B, Jaccard similarity was calculated as

Jaccard(A,B) = |A ∩ B| / |A ∪ B|

We computed this measure for every region pair and visualized the resulting 16 × 16 similarity matrix as a heatmap.

### Aggregate locus replication testing

We tested each of the 276 aggregate loci in the independent replication cohort (N = 12,359; see "Participants and cohort", Materials and Methods). For each aggregate locus, we selected the FUMA lead SNP with the smallest discovery p-value across all regions contributing to that locus and defined the region in which that minimum p-value occurred as the source region. The selected SNP was then tested in the replication JAGWAS results for the same source region. Replication was assessed at three thresholds: genome-wide significance (p < 5 × 10⁻ ⁸), Bonferroni significance across the 276 loci (p < 0.05/276 = 1.81 × 10⁻ ⁴), and nominal significance (p < 0.05). Three loci could not be tested because the minor-allele frequency of their selected lead SNP in the replication cohort (0.85–1.00%) fell below the 1% threshold used by the joint test. These loci were retained in the denominator.

As a sensitivity analysis, we also evaluated each selected lead SNP in every replication region contributing to its aggregate locus and retained the smallest replication p-value across those regions.

For the per-region replication analysis, all FUMA-designated lead SNPs were evaluated in the corresponding regional replication results. We calculated nominal and region-specific Bonferroni replication rates and computed the Spearman correlation between discovery and replication −log₁ ₀ (p) values for the 1,259 of 1,263 region-level lead-SNP rows present in both datasets.

### Generalisation in a genetically heterogeneous cohort

We assembled a genetically heterogeneous replication cohort from UK Biobank participants for whom the genetic White British indicator (Data-Field 22006) was blank, identifying individuals outside the principal-component-defined White British cluster rather than using self-reported ethnicity. We excluded participants belonging to the discovery, replication, or encoder-development cohorts and removed participants related to members of those cohorts at kinship coefficient ≥ 0.0442. Relatives within the heterogeneous cohort were pruned at the same threshold. Participants with the imaging, genotype and image-processing inputs required for BRE extraction were retained, yielding N = 6,470.

For participants without existing regional masks in MNI-152 linear space, we regenerated the masks from the UK Biobank FIRST subcortical segmentation and FAST tissue segmentation using each participant’s T1-to-MNI linear transformation and nearest-neighbour interpolation. Regenerated masks were validated against available stored masks using voxel-level agreement and by comparing BREs extracted from the two mask versions. BREs were then extracted with the published encoder checkpoint and the same whole-volume inference procedure used for the primary cohorts.

Each BRE dimension was regressed on genotype dosage by ordinary least squares with an intercept. Covariates comprised ten genetic principal components (Data-Field 22009), age at recruitment (Data-Field 21003), age², genetic sex (Data-Field 22001), sex × age, sex × age², a head-size scaling term calculated as the determinant of the participant’s T1-to-MNI linear transformation, and an indicator of imaging wave. Covariates were standardized before residualization.

For the joint multivariate test, the within-cohort correlation matrix was calculated from covariate-residualized BRE dimensions and regularized using the same relative eigenvalue-clamping procedure as in the primary JAGWAS analysis. Genome-wide calibration summaries were restricted to variants with minor-allele frequency ≥ 0.01. The targeted analysis of the 276 discovery lead variants retained available lead variants irrespective of this genome-wide MAF filter.

For each aggregate locus, we evaluated the selected lead SNP in its discovery source region. Directional concordance was assessed using the BRE dimension showing the smallest discovery FastGWA p-value for that SNP in the source region. The corresponding discovery and heterogeneous-cohort regression coefficients were compared after alignment to the discovery effect-allele orientation; allele-frequency concordance between cohorts was used as an orientation check.

### Novelty assessment vs ENIGMA 2024 volume GWAS

We compared the 276 BRAVE aggregate loci with the subcortical-volume GWAS of García-Marín et al. 2024 (*21*), covering accumbens, amygdala, brainstem, caudate, hippocampus, intracranial volume, pallidum, putamen, thalamus and ventral diencephalon (study-wide N = 74,898).

For nine traits, we generated genomic risk loci by submitting the published ENIGMA summary statistics to FUMA using the same locus-definition parameters as the BRAVE analysis, with a genome-wide significance threshold of p < 5 × 10⁻ ⁸. Accumbens loci were generated using the corresponding local FUMA-equivalent clumping procedure. We then merged overlapping genomic risk loci across the ten traits using the same greedy interval-overlap procedure used to construct the BRAVE aggregate loci.

A BRAVE aggregate locus was classified as ENIGMA-known when its genomic interval overlapped an aggregate ENIGMA locus on the same chromosome and as novel relative to ENIGMA otherwise. No additional genomic buffer was added because both reference sets were defined from LD-expanded locus intervals.

### Three-way novelty classification (ENIGMA × Shape)

We additionally compared the 276 BRAVE aggregate loci with the shape GWAS of Zhao et al. 2022(*24*). We used all significant structure-level associations listed in Supplementary Table S5 of that study, representing 170 distinct independent lead variants. The table included associations for the lateral ventricles and six subcortical structures (accumbens, caudate, hippocampus, pallidum, putamen and thalamus); no amygdala associations were present. For each distinct shape-GWAS lead variant, we defined a ±500-kb window centred on its genomic position and greedily merged overlapping windows across structures, yielding 57 aggregate shape loci. A BRAVE aggregate locus was classified as overlapping the shape GWAS when its genomic interval intersected one of these aggregate shape loci. Because the primary comparison used LD-expanded FUMA intervals for ENIGMA but fixed ±500-kb windows for the shape GWAS, we also performed harmonized sensitivity analyses. ENIGMA and shape lead positions were each expanded by ±500 kb or ±1 Mb and overlapping windows were merged before repeating the three-way novelty classification.

### Univariate-baseline aggregation and novelty

To distinguish loci detectable by individual BRE dimensions from those recovered by the multivariate JAGWAS test, we applied the same cross-region aggregation and novelty pipeline to the FastGWA univariate-minP results. For each of the 16 regions, FUMA genomic risk loci were defined at p < 5 × 10⁻ ⁸/(128 × 16) = 2.44 × 10⁻ ¹¹, corresponding to Bonferroni correction across the 128 dimensions and 16 regions. We merged overlapping per-region loci across the 16 regions using the same greedy interval-overlap procedure as for JAGWAS (see "FUMA annotation and aggregate loci merging", Materials and Methods). The resulting univariate aggregate loci were classified relative to the ENIGMA volume(*21*) and Zhao et al.(*24*) shape-GWAS loci using the same interval definitions and two-way and three-way novelty criteria applied to the JAGWAS aggregate loci.

### GWAS Catalog novelty classification

We assessed prior GWAS Catalog evidence for the loci classified as novel relative to both the ENIGMA volume and Zhao et al. shape GWAS using the GWAS Catalog release integrated in FUMA v1.5.2 (e0_r2022-11-29). For each region, we used the GWAS Catalog annotations returned by FUMA for candidate SNPs in LD (r² ≥ 0.6) with an independent significant SNP and retained catalog associations with p < 9 × 10⁻ ⁶. Catalog entries were joined to the FUMA candidate-SNP set by rsID. For each three-way-novel aggregate locus, we then retained annotated SNPs whose genomic positions fell within the aggregate-locus interval. No additional LD-proxy search was performed at this stage. For novelty classification, loci were distinguished according to whether they had no qualifying GWAS Catalog association, only brain/imaging associations, only non-brain/imaging associations, or both brain/imaging and other associations. Trait-category assignments were based on keyword matching of GWAS Catalog trait labels.

### LDSC genetic correlation: BRE vs prior subcortical GWAS

We used LD Score regression (LDSC v1.0.1)(*62*) to assess the extent to which genetically informative BRE dimensions share common-variant architecture with previously studied subcortical volume and shape phenotypes: ENIGMA 2024 volume summary statistics(*21*) and Zhao et al. shape-PC summary statistics(*24*). Because the BRE representation contains 128 dimensions per region, exhaustively testing every dimension against every external phenotype would generate a very large number of highly correlated comparisons, substantially increasing the multiple-testing burden and reducing power after correction. We therefore used analysis-specific dimension-selection strategies to concentrate the genetic-correlation analyses on BRE dimensions carrying measurable genetic signal while limiting the number of statistical tests. BRE FastGWA summary statistics were munged using a fixed sample size of N = 22,880 (two more than the 22,878 analysed participants; a constant sample size does not affect genetic-correlation estimates), with A1 and A2 as alleles, P as the association p-value, AF1 as allele frequency and BETA as the signed statistic. External summary statistics used their available per-SNP sample sizes. We used the same pre-computed 1000 Genomes Phase 3 European LD scores as reference and regression weights.

For the ENIGMA volume comparison, we analysed the 164 BRE dimensions that carried the minimum univariate FastGWA p-value at at least one FastGWA-minP locus, corresponding to 3-16 dimensions per BRE region. This selection prioritised dimensions contributing the strongest single-dimension association signal at detected loci while avoiding the much larger multiple-testing burden that would result from testing all 128 dimensions from every region against every ENIGMA trait. Because the dimensions were selected using discovery GWAS signal, these analyses represent a signal-enriched subset of the BRE space and are not intended to estimate genetic similarity across all 128 dimensions. Each selected dimension was tested against the 10 ENIGMA volume traits, yielding 1,640 genetic-correlation estimates. Benjamini-Hochberg correction was applied across these 1,640 tests. For visualization at the BRE-region x ENIGMA-trait level, we retained the estimate with the largest absolute rg across the selected BRE dimensions while preserving its sign. Intracranial volume was excluded from the anatomically matched diagonal analysis because it has no corresponding regional BRE.

For the shape-GWAS comparison, the reference phenotype space comprised 189 shape PCs across seven subcortical structures: accumbens (24 PCs), amygdala (5), caudate (16), hippocampus (95), pallidum (12), putamen (20) and thalamus (17). Testing all 128 BRE dimensions would have produced a very large number of correlated genetic-correlation tests and a correspondingly severe multiple-testing burden. We therefore restricted the analysis to the five dimensions with the highest fastGWA-REML heritability ranking within each of the 14 anatomically corresponding bilateral BRE regions. This prioritised dimensions with the strongest estimated genetic contribution, reduced the multiple-testing burden, and focused the analysis on whether genetically informative BRE dimensions share architecture preferentially with shape variation in the anatomically corresponding structure. The five selected dimensions from each region were tested against all 189 shape PCs, yielding 13,230 genetic-correlation estimates, of which 1,890 represented anatomically matched BRE-region x shape-structure comparisons. Benjamini-Hochberg correction was applied across the 1,890 anatomically matched pairs. Unmatched region-structure combinations were retained as a reference distribution but were not included in the matched-pair FDR correction.

### Polygenic score validation

We evaluated two complementary polygenic-score approaches, with all genetic weights estimated from the discovery GWAS and all scores generated and evaluated in the independent replication cohort.

Polygenic-score evaluation used replication participants with imputed genotypes and the relevant BRE phenotype (N = 12,405). Because PGS evaluation did not require the association covariates, this set included 46 participants without a complete covariate record who were not part of the association analysis (N = 12,359). The lead-variant score used N = 12,405; SBayesRC evaluations used N = 12,396–12,404 per target region.

For the lead-variant score, we used the JAGWAS independent significant SNPs (IndSigSNPs; see "FUMA annotation and aggregate loci merging", Materials and Methods) identified in the discovery cohort. For each scoring SNP, its weight was the FastGWA effect estimate (BETA) from whichever of the 128 discovery BRE dimensions gave that SNP its smallest univariate p-value. Different SNPs within a regional score could therefore carry weights derived from different BRE dimensions. These discovery-derived weights were applied to genotype dosages in the independent replication cohort using PLINK2 --score(*63*). Each regional score was then correlated with all 128 BRE dimensions from the corresponding region in the replication cohort, and we reported the largest R² = r² across those dimensions. Thus, SNP selection and effect-size estimation were performed using discovery data, whereas polygenic scoring and phenotype evaluation were performed in the independent replication cohort. Because the target BRE dimension was selected as the dimension giving the largest R² within that replication cohort, the resulting lead-variant R² represents a post-hoc maximum across the 128 replication BRE dimensions rather than prediction of a pre-specified target dimension.

As a complementary whole-genome polygenic-prediction analysis, we applied SBayesRC(*51*) to the BRE dimension with the highest LDSC h² ranking in each region. SBayesRC models were fitted using the corresponding discovery-cohort FastGWA summary statistics. Summary statistics were converted to GCTB COJO format and imputed against a UK Biobank European-ancestry HapMap3 LD eigendecomposition reference containing 1,154,522 SNPs in 591 quasi-independent LD blocks. Models used baseline-LF v2.2 functional annotations (96 annotations excluding the intercept)(*64*) and a five-component mixture prior with SNP-effect variance components 0, 0.001, 0.01, 0.1 and 1, with 3,000 MCMC iterations and 1,000 burn-in. Posterior SNP effects estimated from the discovery summary statistics were then used to generate SBayesRC polygenic scores from genotypes in the independent replication cohort.

Predictive performance was evaluated against the corresponding LDSC-h²-ranked BRE dimension measured in the replication cohort, with R² calculated as the squared Pearson correlation between the polygenic score and BRE phenotype. To assess regional specificity, each region’s discovery-derived SBayesRC score was additionally evaluated against the target BRE dimension of every other region in the replication cohort, yielding a 16 × 16 R² matrix in which diagonal entries represent own-region prediction and off-diagonal entries represent cross-region prediction.

### Polygenic score aggregation sensitivity analysis

The primary SBayesRC analysis used one LDSC-h²-ranked BRE dimension per region, so we tested whether combining multiple dimensions improved prediction. We ran SBayesRC separately for each of the five highest LDSC-h²-ranked dimensions in all 16 regions using the settings described above, yielding 80 fitted models, and generated the corresponding scores in the replication cohort.

We compared four aggregation strategies. First, top LDSC-h² rank 1 used the single dimension with the highest LDSC h², corresponding to the primary SBayesRC analysis. Second, for the unweighted composite, the five polygenic scores and five corresponding BRE target dimensions were each standardized across participants and averaged within participant. Third, the LDSC-h²-weighted composite combined the same standardized quantities using weights proportional to the LDSC h² of each dimension. Fourth, best individual dimension retained the largest of the five dimension-specific R² values within each region.

For the two composite approaches, prediction was quantified as the squared Pearson correlation between the aggregated score and aggregated target. Regional R² values were then summarized across the 16 regions. Because the best-individual strategy selects the dimension using the same replication cohort in which R² is evaluated, it was treated as a post-hoc maximum rather than an out-of-sample performance estimate.

### Effect-size distribution analysis with GENESIS

To characterize the polygenic architecture of BRE and ENIGMA subcortical volume phenotypes and project discovery yield at larger sample sizes, we applied GENESIS v1.0(*49*). For each BRE region, we used the discovery-cohort FastGWA summary statistics for the dimension with the highest LDSC h² ranking. Corresponding ENIGMA subcortical volume summary statistics were used as reference phenotypes, with per-SNP sample sizes retained from the published summary statistics. Signed association statistics were calculated as Z = BETA/SE.

GENESIS was fitted with filtering enabled, a two-component model, LDcutoff = 0.1, LDwindow = 1 Mb, stratification adjustment enabled, and random seed 42. Projections were evaluated at sample sizes of 22,878, 50,000, 100,000, 200,000, 500,000 and 1,000,000, using a genome-wide significance threshold of p < 5 × 10⁻ ⁸ and M = 1,070,777. We summarized the estimated proportion of causal variants (π_c), the projected number of variants reaching genome-wide significance, and the projected fraction of GENESIS-estimated SNP heritability captured by those variants.

For four BRE traits (R. hippocampus, L. pallidum, R. pallidum and R. putamen), the EM algorithm stopped within ten iterations near the default starting value of π_c. These traits were therefore refitted from starting values of 0.005 and 0.001. Both fits converged to the same estimate (absolute difference in π_c < 10⁻ ⁶), and the fit with the higher composite log-likelihood was retained.

For anatomical comparisons, bilateral BRE regions were compared with the corresponding ENIGMA regional volume, brain stem with ENIGMA brainstem, and CSF with intracranial volume. The BRE analyses used N = 22,878; the ENIGMA phenotypes came from the larger ENIGMA meta-analysis.

### MAGMA cell-type enrichment

Cell-type enrichment was tested with MAGMA gene-property analysis (v1.10, through FUMA)(*59*) using each region’s genome-wide MAGMA gene-level association statistics. The gene-level input comprised 18,943 protein-coding genes before intersection with genes represented in each expression dataset and was not restricted to genes mapped to genomic risk loci by positional, eQTL or chromatin-interaction mapping.

For each single-cell or single-nucleus expression dataset, cell-type expression was entered as a continuous gene covariate. MAGMA tested for a positive association between gene-level GWAS signal and cell-type expression while conditioning on the dataset-average expression profile and its internal gene covariates, including gene size, gene density, inverse minor-allele count and their logarithms. The downstream analyses used MAGMA’s standardized regression coefficient (BETA_STD) and corresponding one-sided p-value.

Depending on region, 42–44 expression datasets were included, with 45 unique datasets represented across the complete analysis.

For descriptive structural-versus-neuronal analyses, cell types were classified by keyword matching of their labels, with unmatched labels left unclassified. Cell-type × dataset BETA_STD estimates were pooled with equal weight within structural and neuronal categories, and the mean BETA_STD was calculated for each group within each BRE region. Pearson correlation between the 16 regional structural means and corresponding neuronal means, together with leave-one-region-out recalculation, was used as a descriptive summary. Because cell-type × dataset rows are not statistically independent and coefficients within each dataset are conditioned on the same dataset-average expression covariate, the original one-sample t-test p-values were not used as independent inferential evidence.

### Matched-region cell-type test

To test whether anatomically matched single-cell reference datasets showed preferentially higher structural MAGMA enrichment, we divided structural BETA_STD values within each BRE region into anatomically matched and non-matched sets. Left and right homologous BRE regions used the same reference-dataset definitions. Caudate was matched to Siletti CerebralNuclei.CaB and Phan 2024 caudate datasets; putamen to Siletti CerebralNuclei.Pu and Phan 2024 putamen datasets; accumbens to Siletti CerebralNuclei.NAC; hippocampus to the Siletti hippocampal datasets and Xu 2023 hippocampus; amygdala to the Siletti basolateral and central amygdala datasets; pallidum to Siletti GP.GPe, GP.GPi and CMN.CoA datasets; thalamus to the nine Siletti thalamic-nucleus datasets; and brain stem to the selected Siletti myelencephalon, pons and midbrain datasets. CSF was excluded because no anatomically matched reference dataset was available.

For each of the remaining 15 BRE regions, matched and non-matched structural BETA_STD values were compared using a one-sided Mann–Whitney U test with the alternative hypothesis that matched values were higher. Benjamini–Hochberg correction was applied across the 15 regional tests. Because the underlying cell-type × dataset coefficients are not fully independent across reference datasets, this analysis was treated as an exploratory test of anatomical specificity rather than as independent replication of the cell-type findings.

### MAGMA GO Biological Process enrichment

We analyzed the 7,744 Gene Ontology Biological Process gene sets in each of the 16 JAGWAS regions using the MAGMA v1.08 competitive gene-set results generated by FUMA (see "FUMA annotation and aggregate loci merging", Materials and Methods). Competitive testing assesses whether genes belonging to a given gene set show stronger gene-level association than genes outside that set, conditional on the MAGMA gene-analysis model.

Benjamini-Hochberg correction was applied independently within each region across all 7,744 terms, and terms with FDR q < 0.05 were considered significant. For the cross-region summary, we counted the number of regions in which each term was significant and retained terms significant in at least three regions. These terms were assigned by keyword matching to Structural/ECM/Glial, Neuronal/CNS developmental, Morphogenesis/Developmental, or Other categories, using the classification precedence Structural/ECM/Glial > Neuronal/CNS developmental > Morphogenesis/Developmental > Other.

### SynGO over-representation analysis

We used SynGO release 1.3(*65*) to assess synaptic ontology enrichment among the genes mapped to each JAGWAS region. For each region, the foreground comprised the complete set of unique HGNC gene symbols in the FUMA genes.txt output, combining genes mapped by positional, eQTL, or chromatin-interaction evidence rather than positional genes alone. The SynGO brain-expressed gene set was used as the background, and ontology terms with at least three matching genes were tested separately for Biological Process and Cellular Component.

Significance was defined using SynGO’s FDR-corrected p-value at q < 0.05. Significant terms were summarized by ontology branch and SynGO category for cross-region comparison. Genes in the submitted FUMA lists that did not map to SynGO annotations were not counted as SynGO-mapped genes.

### GWAS Catalog cross-trait analysis

We used the GWAS Catalog annotations returned by the regional FUMA v1.5.2 SNP2GENE analyses, which used GWAS Catalog release e0_r2022-11-29. For each region, catalog records were retained at p < 9 × 10⁻ ⁶. Catalog SNPs were joined by rsID to the FUMA candidate-SNP set, and only candidate SNPs in LD (r² ≥ 0.6) with an independent significant SNP under the 1000 Genomes Phase 3 European reference were retained. No separate GWAS Catalog download or additional LD-proxy search was performed. Catalog trait labels were assigned by keyword matching to 11 mutually exclusive categories: Brain/Imaging, Metabolic, Cardiovascular, Psychiatric, Cognitive/Education, Pulmonary/Lung, Neurological, Renal/Kidney, Hepatic/Liver, Eye/Vision, and Other. The first matching category was retained, with Brain/Imaging evaluated first. Records assigned to Other were excluded from organ-system category summaries but retained in the overall record count. Because the same locus or catalog entry can contribute through more than one JAGWAS region, these summaries represent region-level catalog records rather than unique GWAS associations.

### eQTL and chromatin interaction gene mapping

For each of the 16 regions, we summarized FUMA eQTL and chromatin-interaction gene mappings by source tissue or panel. For the eQTL analysis, we counted unique eQTL-mapped genes within each region and tissue; a gene mapped through multiple SNPs was counted once within that tissue. For the chromatin-interaction analysis, we counted mapped genes for each tissue label recorded by FUMA, so a gene linked to more than one tissue contributed one gene-tissue record to each corresponding tissue. These region-specific summaries used the 26 eQTL datasets and eight chromatin-interaction datasets described above and were used to generate Supplementary Figs. S11 and S10, respectively.

### Polygenic priority score (PoPS) gene prioritisation

To prioritize candidate effector genes at JAGWAS loci, we applied the Polygenic Priority Score (PoPS)(*66*) using each region’s genome-wide MAGMA gene-level association statistics from FUMA. PoPS was run once per JAGWAS region using the published 57,742-feature matrix, the gene annotation distributed with PoPS (18,383 genes), and the recommended control-feature file. Genes present in the MAGMA results but absent from the PoPS gene annotation were omitted before scoring.

PoPS produces genome-wide gene scores. For locus-level prioritization, within each aggregate locus and contributing region we ranked the region’s FUMA-mapped genes lying within the aggregate-locus interval by their PoPS score. Tier 1 was assigned when the top-ranked PoPS gene also satisfied the closest-gene criterion; otherwise the top-ranked gene was assigned Tier 2, and genes ranked 2-5 were assigned Tier 3. The closest-gene criterion was defined using the FUMA-mapped gene nearest to a lead SNP from that region within the aggregate locus, with gene-body overlap assigned distance zero. For cross-method comparison, eligible locus x region pairs were those with a PoPS top-ranked gene and at least one top-five PoPS candidate nominated by the comparison method. Agreement was recorded when the PoPS top-ranked gene belonged to the gene set nominated by that method. Positional, eQTL and chromatin-interaction comparisons therefore assess whether the PoPS top-ranked gene was among the genes mapped by that method rather than top-one-versus-top-one concordance.

### FinnGen R10 PheWAS

To characterize the disease-level associations of JAGWAS loci, we queried the best discovery lead SNP for each of the 276 aggregate loci against FinnGen R10 public disease-endpoint summary statistics(*67*). We analyzed 745 endpoints spanning psychiatric, neurological, cardiovascular, metabolic/endocrine and eye/vision categories, excluding quantitative-measurement and drug-purchase categories; three drug-purchase or reimbursement endpoints classified under included categories (RX_STATIN, RX_N05C and KELA_DIAB_INSUL_EXMORE) remained. Variants were matched by exact rsID; the lead variant of one locus had no rsID (9:139964450_C_T) and could not be queried, and no LD proxies were substituted for variants absent from FinnGen. Associations were retained at p < 5 x 10^-8, and only the association p-value was used for significance classification because effect estimates were not allele-aligned for this analysis. Results were summarized by disease category and BRE region using the contributing-region assignments of each aggregate locus. A hit at a shared locus was attributed to every region contributing to that locus, so regional counts are not mutually exclusive. For each category, we reported the number of SNP x endpoint hits, unique associated loci and unique endpoints.

### LDSC bivariate genetic correlation: untargeted analysis

We used bivariate linkage disequilibrium score regression (LDSC v1.0.1)(*62*) to estimate genetic correlations between BRE dimensions and three external-trait panels: 46 retinal optical coherence tomography (OCT) layer-thickness phenotypes(*68*), 82 cardiac MRI-derived phenotypes(*69*), and ten brain-related traits previously analysed with autoencoder-derived brain-imaging phenotypes(*35*): ADHD(*70*), ALS(*71*), ASD(*72*), Alzheimer’s disease(*73*), major depressive disorder(*74*), neuroticism(*75*), bipolar disorder(*76*), schizophrenia(*77*), sleep duration(*78*), and ischaemic stroke(*79*). For each of the 16 BRE regions, we used the five dimensions with the highest fastGWA-REML h² ranking.

For LDSC munging, BRE FastGWA summary statistics were assigned a fixed sample size of N = 22,880 (two more than the 22,878 analysed participants; a constant sample size does not affect genetic-correlation estimates), with BETA used as the signed statistic. OCT and cardiac summary statistics used their available per-SNP sample sizes, whereas the disorder summary statistics were used as previously munged LDSC files. We used the same pre-computed 1000 Genomes Phase 3 European LD scores as reference and regression weights.

Genetic correlations were estimated separately for every BRE-dimension × external-trait pair. Benjamini–Hochberg correction was applied separately within each external-trait panel across all valid dimension-level estimates. All 3,680 OCT estimates and all 6,560 cardiac estimates were valid. Of 800 planned disorder pairs, 797 yielded valid estimates; the three failures involved R. thalamus dimension 30 with Alzheimer’s disease, bipolar disorder, and major depressive disorder and were excluded from the disorder FDR family.

For region × external-trait heatmaps, we selected, among the five BRE dimensions, the estimate with the largest absolute genetic correlation and retained that estimate’s signed rg together with its corresponding p and q values. Selection was therefore based on |rg| rather than the minimum p-value. Because the sign of an individual BRE embedding dimension is arbitrary with respect to encoder orientation, the direction of these cross-modal correlations was not interpreted biologically.

### Hypothesis-driven cross-modal genetic correlation

To concentrate statistical power on biologically motivated hypotheses, we additionally tested two focused sets of region × trait pairs selected from prior anatomical and clinical literature. The OCT analysis comprised 17 pairs: bilateral thalamus × bilateral GCIPL thickness, bilateral thalamus × bilateral RNFL thickness, bilateral hippocampus × bilateral GCIPL thickness, bilateral hippocampus × bilateral INL thickness, and BrainStem × left RNFL thickness. The cardiac analysis comprised 15 pairs formed by BrainStem, bilateral amygdala, and bilateral hippocampus crossed with left-atrial maximum volume, minimum volume, and ejection fraction. The BrainStem comparisons served as control pairs in the corresponding focused analyses.

These focused pairs were not pre-registered, and the decision to report the focused analysis as the main cross-modal test was made after the untargeted screen had been run.

For each focused pair, the candidate BRE dimensions were the five highest fastGWA-REML h²-ranked dimensions in the relevant region. We retained the dimension with the smallest LDSC p-value among those five and multiplied that p-value by five to account for within-pair dimension selection. Benjamini–Hochberg correction was then applied separately across the 17 OCT corrected p-values and the 15 cardiac corrected p-values, with q < 0.05 defining significance within each modality.

### Use of AI-assisted technologies

During preparation of this manuscript, the authors used ChatGPT (OpenAI; GPT-5.6 Sol) and Claude Code (Anthropic; Claude Opus 5 and Claude Opus 5.5 models, 2026) for code prototyping, refactoring data-analysis scripts, inspecting code and checking the consistency of reported numbers, figures and tables against the analysis outputs, and drafting and editing text for clarity and flow. All statistical analyses, computational pipelines, and figures were validated and interpreted by the authors. The authors reviewed and edited all AI-assisted content and take full scientific responsibility for the accuracy, integrity, and conclusions of the final manuscript.

## Data and materials availability

All data needed to evaluate the conclusions of this study are present in the paper and/or the Supplementary Materials, except for individual-level UK Biobank data, which cannot be redistributed by the authors. UK Biobank data are available to eligible researchers through the UK Biobank controlled-access process. Project-generated GWAS summary statistics and FUMA annotations will be deposited in Zenodo, with the persistent record and DOI added to the manuscript before publication. The BRAVE source code, including model training and inference, BRE extraction, GWAS, and downstream analysis workflows, is publicly available at https://github.com/ZhiGroup/BRAVE and will be archived with a persistent release (DOI) before publication.

## Acknowledgments

This research has been conducted using the UK Biobank Resource under Application Number 24247. We thank the UK Biobank participants and staff for making this resource available for research. AI-assisted tools were used as described in Materials and Materials and Methods ("Use of AI-assisted technologies").

## Author contributions

S.M.S.I., Z.X., and D.Z. conceived the study. S.M.S.I. designed and implemented the deep-learning pipeline, conducted the GWAS analyses, and performed the downstream computational analyses, with substantial methodological input from Z.X. and D.Z. S.M.S.I., Z.X., and D.Z. led interpretation of the results. D.Z. secured funding and supervised the project. S.M.S.I. and D.Z. drafted the manuscript, with substantial input from X.Z., Z.X., T.X., B.G., and H.C. All authors reviewed and approved the final manuscript.

## Ethics statement

This study was approved by the UTHealth Committee for the Protection of Human Subjects (HSC-SBMI-20-1323). UK Biobank obtained informed consent from participants for the use of their data in approved research. UK Biobank data were accessed under Application 24247.

## Supplementary Materials

This PDF file includes: Supplementary Notes 1 to 5; Figs. S1 to S58; References. Other Supplementary Material for this manuscript includes the following: Tables S1 to S31 (Excel workbook).

