## Supplementary Notes and Figures for "Voxel-level contrastive embeddings reveal 276 loci across shared and region-specific subcortical genetic architectures"

### Supplementary Note 1 | Phenome-wide characterisation of the brain-region embeddings

A brain-region embedding (BRE) is learned without supervision from image content alone, so its covariance across participants could in principle reflect nothing more than the self-consistency of the imaging pipeline. This Note asks whether it carries biological signal beyond that, by scanning a per-region embedding composite against the UK Biobank phenome (see "Per-region phenome-wide association scan", Methods).

#### Association across the phenome

We applied a phenome scan to a per-region BRE composite scalar, defined as the mean of the z-scored five dimensions with the highest LDSC $h^2$ ranking in each region, against 1,249 UK Biobank phenotype fields that met the analysis sample-size criteria, selected from 4,807 candidate fields. Models included age, $age^2$, sex, scanner site, the volumetric scaling factor (Data-Field 25000) and, except for CSF, the region's FSL FIRST volume as covariates; continuous outcomes were rank-inverse-normal transformed. Across the 16 regions we recovered 11,750 associations significant at a 5% Benjamini–Hochberg false discovery rate, with every region producing at least 576 significant fields; the 822 associations outside the brain-imaging block are listed in Supplementary Table S1.

Top hits in every region fell in UK Biobank field codes 25000–25999, the block of structural, diffusion and functional imaging-derived phenotypes from the UK Biobank brain imaging pipeline. The composite recovered a subset of this canonical neuroimaging phenome at high effect sizes in every region (Fig. 2b). The brain-imaging phenome the composite recovers extends beyond the 14 bilateral subcortical volumes used to characterise the encoder (Fig. 2d). Of the 11,750 associations, 822 lie outside the 25xxx block and span 16 UK Biobank Showcase categories, the largest being pulse wave analysis, medical conditions, physical activity, body size measures and hospital inpatient records (Fig. 2c).

#### Region-specific structure in the non-brain associations

The non-brain associations are structured by region (Fig. 2c; Supplementary Table S1). The pattern mirrors the locus-level region specificity reported in the Results, while drawing on a different statistical model. Pulse wave analysis measures (blood pressure, cardiac output and arterial-waveform indices) hold the largest share of non-brain associations in 13 of the 16 regions. Diagnosed diabetes (Data-Field 2443) is the strongest non-brain association for the left hippocampus (odds ratio 0.54) and the right thalamus (odds ratio 0.67), and reaches significance in ten regions in total; the right hippocampus association has an odds ratio of 1.36. Because the sign of a BRE composite is arbitrary, differences in effect direction across regions are not biologically interpretable. A body-size measure (sitting height, standing height or pre-imaging weight) is the strongest non-brain association in nine regions, a physical-activity measure in the left amygdala, and a pulse-wave-analysis measure in both accumbens, the right amygdala and the left thalamus.

The right thalamus produced the lowest non-brain hit count, 23 fields (Supplementary Fig. S47), and also had the lowest mean LDSC SNP-heritability estimate among the 16 regions (0.068, averaged over its available dimensions), so its sparse signal is consistent with its low genetic loading. Over the remaining 15 regions the rank correlation between per-region mean LDSC SNP heritability and non-brain hit count is weak (Spearman $\rho = 0.30$, $p = 0.28$; Supplementary Fig. S47). The phenome signal reflects a mixture of regional genetic loading, anatomical pleiotropy of the underlying biology, and the phenotype composition of the UK Biobank, rather than a simple proxy for SNP heritability.

### Supplementary Note 2 | Stability of the embedding and of locus discovery under encoder retraining

A brain-region embedding (BRE) is the output of a stochastic optimisation rather than a fixed measurement. Training the same objective on the same data from a different initialisation yields a different representation, equally valid and not related to the first by any privileged correspondence, so a GWAS on a learned phenotype inherits a question that no single training run can answer: which findings follow from the biology, and which from the particular representation that happened to be learned. We therefore retrained the encoder twice from independent random initialisations and carried each retrained encoder through the complete analysis: embedding extraction over the discovery cohort, association testing of all 128 dimensions in each of the 16 analyzed regions, the joint multivariate test, and locus definition (see "Encoder retraining and stability assessment", Methods). All comparisons are three-way, between the two retrained encoders and the primary encoder.

#### Agreement between representations

Retraining reproduced the original encoder as closely as it reproduced itself. Mean centered kernel alignment between the two retrained encoders was 0.711 across the 16 regions, against 0.710 between the first retrained encoder and the original and 0.787 between the second and the original (Supplementary Tables S17 and S18). For the two retrained encoders against each other, agreement exceeded each region's own cross-region null in every region, by 1.24- to 3.06-fold with a mean of 1.88-fold, while a permutation null gave 0.0003 and the largest canonical correlation attainable under independence at this sample size and dimension was 0.149. For this retrained-versus-retrained comparison, bootstrap resampling of participants gave 95% intervals of $\pm 0.004$. In the right pallidum and the right thalamus, agreement exceeded the mean of the region's own null but not its full distribution (Supplementary Fig. S48).

The leading subspace was reproduced almost exactly while individual axes were not. The ten largest canonical correlations averaged 0.988 to 0.991 in all three pairings, whereas the mean over all 128 canonical correlations was 0.576 to 0.607, and the mean absolute correlation between correspondingly indexed dimensions was 0.252 to 0.275 (Supplementary Tables S17 and S18). Dimension k of one encoder is not dimension k of another, which follows from the objective being invariant to rotation of the embedding basis. Analyses that select dimensions by a criterion are reproducible as procedures, though the particular index selected is not.

#### Agreement between association statistics

Association statistics were more stable than the embeddings. Within each region, 8,121,163 variants were shared by all three JAGWAS runs. The Pearson correlation of $-\log_{10}(p)$ was 0.83 between the two retrained encoders, and 0.83 and 0.84 between each retrained encoder and the original (Supplementary Fig. S49a–S49c), rising to 0.90, 0.87 and 0.89 when restricted to variants with $p < 3.125 \times 10^{-9}$ in either run of the corresponding pairing. Mean genomic inflation across the 16 regions was comparable across runs (primary $\lambda_{GC} = 0.934$; Retrained 1 = 0.944; Retrained 2 = 0.954; Supplementary Table S19).

#### Recovery of the reported loci

Locus-level agreement was lower than statistic-level agreement, and the difference is attributable to threshold crossing rather than to loss of signal. Of the 276 aggregate loci reported for the original run, 203 (73.6%) were recovered by both retrained encoders and 242 (87.7%) by at least one. Recovery in the reverse direction was 63.1% and 68.9%, with Jaccard indices of 0.54 to 0.59, reflecting that the retrained runs called more loci in total.

Loci that were not recovered retained sub-threshold signal in the run that missed them. For loci not recovered, the minimum $p$ attained by the reported lead variant across the 16 regional tests had a median of $1.95 \times 10^{-7}$ and fell below $1 \times 10^{-5}$ for 88% of such loci, against 1.04% of randomly drawn variants evaluated on the same minimum-over-16 basis (Supplementary Fig. S49e). Recovery depended strongly on discovery significance: 183 of 216 loci (84.7%) with discovery $p < 3.125 \times 10^{-10}$ were recovered by both retrained encoders, compared with 20 of 60 (33.3%) loci in the next decade of discovery significance ($3.125 \times 10^{-10} \leq p < 3.125 \times 10^{-9}$; Supplementary Table S20).

The same structure has been reported for analytic variability in neuroimaging. When 70 independent teams analysed one functional MRI dataset against the same nine pre-specified hypotheses, their reported conclusions diverged even where the underlying statistical maps were similar, and pooling across teams still recovered a consensus(*1*). The source of variability differs, analytic choice there and encoder retraining here. In both cases the continuous statistics agree closely while the thresholded outcomes do not.

#### Lead-variant identity and locus counts

Lead-variant identity was markedly less stable than locus identity, and lead-variant switching within a linkage disequilibrium block accounts for the difference. Only 28% to 34% of recovered loci shared an identical lead variant across runs, whereas 99.2% did when the same summary statistics were passed through two independent implementations of the locus-definition procedure. Independent runs select different lead variants within the same linkage disequilibrium block, so any tabulation keyed on lead variant understates agreement by approximately 2.5-fold.

Locus counts were less stable than locus identity. The retrained encoders yielded 355 and 325 aggregate loci against 276 for the original run. The excess is the product of two effects of approximately 10% each rather than a single large one: the retrained runs called 12.7% and 9.2% more raw loci before merging, and their loci merged less readily during aggregation, at 3.28 and 3.47 raw loci per aggregate locus against 3.75 for the original. The excess is not attributable to inflation of the JAGWAS statistic, since the retrained runs carried only 1.4% and 4.5% more variants below $p = 1 \times 10^{-8}$, confining the difference to the tail rather than distributing it across the p-value distribution. Aggregate locus count is a compound statistic that amplifies small differences in the underlying signal, and is not used here as a measure of stability.

#### Comparison epoch and convergence

Comparisons were made at the epoch of the primary checkpoint, and the runs were comparable at that point. The original encoder completed its full 40-epoch schedule; the checkpoint used for all reported primary analyses was written after zero-based epoch 7 (eight completed epochs), selected on the training-loss plateau. The two stability retrainings were evaluated through the same epoch-7 point under a OneCycle schedule configured for 40 epochs, matching the primary run's optimiser-step and learning-rate position.

A partition of 1,530 participants that contributed no gradient during training was evaluated once per epoch in every training run, including the primary run. At epoch 7 the training and held-out losses of the original and the two retrained runs agreed to within 0.6% (Supplementary Fig. S50). For the primary run, the held-out voxel-level term fell from 7.33 at the first epoch to 6.89 at epoch 7 and to 6.76 at the end of training, so 77% of the total improvement had occurred by the epoch at which the checkpoint was taken. Centered kernel alignment between representations at consecutive epochs within a run, computed on 6,000 participants, was 0.805 and 0.773 for the first retrained run and 0.765 and 0.731 for the second over the same interval, indicating that the representation continued to change between epochs at which the objective was nearly stationary (Supplementary Fig. S48c).

##### Limitations

Two constraints bound what these comparisons establish.

First, two retrained encoders permit only a coarse estimate of seed-to-seed variance. The confidence intervals reported reflect participant resampling alone, and the values above should be read as two draws rather than as a distribution.

Second, the upper reference is a within-run perturbation rather than a second run under an identical seed. Re-extracting from one run at consecutive epochs holds the seed, the data order and the code fixed and separates the two representations by a single optimiser epoch, which gives a practical bound on measurement instability: a mean of 0.773 across the 16 regions. Seed-to-seed agreement reaches 90.9% of that bound on average and exceeds it in 5 regions. A replicate trained under an identical seed would be a closer reference, since it differs only through nondeterministic kernel scheduling.

#### Supplementary Note 3 | Relationship of the brain-region embeddings to volume and shape phenotypes

Most of the loci reported here do not overlap the loci of the ENIGMA 2024 subcortical-volume GWAS or the Zhao et al.(*2*) subcortical shape GWAS. That leaves open what the embeddings measure: a phenotype that differs in kind from volume and shape, or the same phenotype measured with more noise. This Note addresses the question at three levels: genetic correlation with the prior phenotypes, polygenic prediction of the embeddings themselves, and the shape of the underlying effect-size distribution.

##### Genetic correlation with volume and shape

To test how much of the embeddings' genetic signal is shared with the phenotype they might be taken to replace, we estimated LDSC genetic correlations (rg) between per-dimension FastGWA summary statistics and the ENIGMA volume summary statistics(*3*) using the 164 BRE dimensions that carried the minimum univariate FastGWA p-value at at least one FastGWA-minP locus (3–16 dimensions per region) and the 10

ENIGMA volume traits (see "LDSC genetic correlation : BRE vs prior subcortical GWAS", Methods). This yielded 1,640 BRE dimension × ENIGMA trait estimates, of which 641 were FDR-significant after Benjamini–Hochberg correction across all 1,640 tests ($q < 0.05$; 39%; Supplementary Table S23). Anatomically matched region pairs, aggregated by taking the maximum $|rg|$ across selected dimensions within each pair, carried 1.71-fold higher $|rg|$ than off-diagonal pairs (mean diagonal $|rg| = 0.459$ vs off-diagonal 0.268; ICV excluded, having no BRE counterpart; Fig. 4d). The strongest matched estimate was R.Putamen dimension 104 × ENIGMA putamen volume ($rg = -0.712$; $|rg| = 0.71$). Because the BRE dimensions were selected on discovery GWAS signal, these correlations describe a signal-enriched subset rather than the full 128-dimensional BRE space; even within this selected subset, no matched pair approached $|rg| = 1$.

The same comparison against shape GWAS principal components(*2*) used the five BRE dimensions with the highest fastGWA-REML $h^2$ ranking in each region. Of the 1,890 anatomically matched BRE dimension × shape PC pairs, 885 were FDR-significant (47%; Supplementary Table S24). The strongest matched pair reached $|rg| = 0.88$, between a single BRE dimension and a single shape component (R.Accumbens dimension 30 × accumbens shape PC8; Fig. 4e). Across the matched set the median $|rg|$ was 0.22, and 11 of the 1,890 pairs (0.58%) exceeded 0.80 (Supplementary Table S24). Widening the comparison to all 13,230 pairs, which add every anatomically unmatched BRE region × shape structure combination, lowers the median to 0.15 and the fraction above 0.80 to 0.09% (Supplementary Table S24). The strongest shape correlation exceeded the strongest volume correlation, 0.88 against 0.71, and no pair in either comparison reached 0.90.

#### Polygenic prediction of the embeddings

Genetic correlation compares summary statistics. Polygenic scoring asks a stricter question: whether the embedding can be predicted in individuals the model never saw. We built whole-genome polygenic scores from discovery-cohort FastGWA summary statistics for the BRE dimension with the highest LDSC $h^2$ ranking in each region using SBayesRC(*4*) with HapMap3 imputed SNPs and baselineLD v2.2 functional annotations(*5*), and scored them in the independent replication cohort (see "Polygenic score validation", Methods). All 16 regions were predicted above chance, with $R^2$ = 1.2–5.6% and a mean of 2.8% (Supplementary Fig. S51); the weakest per-region association reached $p = 3.2 \times 10^{-35}$ (Supplementary Table S25). Prediction was highest for R.Caudate ($R^2 = 5.6\%$; $r = +0.236$) and L.Caudate ($R^2 = 5.5\%$; $r = +0.235$), and lowest for R.Hippocampus ($R^2 = 1.2\%$; $r = +0.111$) and R.Pallidum ($R^2 = 1.3\%$; $r = +0.116$).

A separate lead-variant polygenic score used the JAGWAS independent significant SNPs (IndSigSNPs). Each SNP was weighted by the discovery-cohort FastGWA BETA from the BRE dimension in that region giving the SNP its smallest univariate p-value. The resulting score was applied to replication genotypes and evaluated against all 128 BRE dimensions from the corresponding region; the reported $R^2$ was the largest across those 128 targets and is therefore a post-hoc maximum rather than prediction of a pre-specified target dimension. This lead-variant score reached $R^2$ = 0.06–0.68% across regions (Supplementary Fig. S51), an 8.3-fold lower maximum and a 10.6-fold lower mean than the whole-genome SBayesRC scores. Genome-wide-significant variants therefore account for only a small part of the embeddings' polygenic predictability.

Because the primary score uses one dimension per region, we repeated the analysis over the five highest LDSC-$h^2$-ranked dimensions per region (80 SBayesRC fits) and compared four ways of combining them (see "Polygenic score aggregation sensitivity analysis", Methods). Neither composite outperformed the single top LDSC-$h^2$ dimension: mean $R^2$ across 16 regions was 0.0280 for LDSC-$h^2$ rank 1, against 0.0229 for the unweighted composite mean and 0.0234 for the LDSC-$h^2$-weighted composite (Supplementary Fig. S52). Taking, in each region, whichever of the five dimensions scored highest gave a higher mean $R^2$ of

0.0321, but that choice was made in the same replication cohort in which $R^2$ was measured, so it is a post-hoc maximum rather than a held-out estimate; the selected dimension was the top LDSC-$h^2$ dimension in 7 of 16 regions (Supplementary Table S25). LDSC-$h^2$ rank 1 was retained as the primary per-region summary.

Pairwise cross-region prediction tested whether these scores are specific to their region or track a shared morphological factor. The $16 \times 16$ $R^2$ matrix was diagonal-dominant (Fig. 4f): each region's score predicted its own embedding with $R^2$ 8.7-fold higher on average than off-diagonal entries (diagonal mean 2.8%; off-diagonal 0.3%), and the diagonal was the largest entry in 15 of 16 rows. In the one exception, the R.Thalamus score predicted the L.Thalamus target marginally better ($R^2 = 0.0173$) than its own ($R^2 = 0.0168$), a bilateral-homologue effect. The scores are specific to the region they were built from rather than tracking a single shared factor.

#### Effect-size distribution and projected discovery

The two analyses above compare BREs with volume where the phenotypes overlap. GENESIS asks instead what the underlying distribution of per-SNP effects looks like, and what each phenotype would yield at larger sample sizes. We applied GENESIS (Genetic Effect-Size distribution Inference from Summary-level data)(*6*) to discovery-cohort FastGWA summary statistics for the BRE dimension with the highest LDSC $h^2$ ranking in each of the 16 regions and to the corresponding ENIGMA volume phenotypes (see "Effect-size distribution analysis with GENESIS", Methods). For anatomical comparisons, bilateral BRE regions were compared with the corresponding ENIGMA regional volume, brain stem with ENIGMA brainstem, and CSF with intracranial volume. The fitted two-component model was forward-projected to sample sizes up to $N = 1,000,000$, giving the projected number of variants reaching genome-wide significance (Supplementary Fig. S37) and the projected fraction of GENESIS-estimated SNP heritability captured by those variants (Supplementary Fig. S53); both projections are tabulated in full in Supplementary Table S30.

The estimated proportion of causal variants $\pi_c$ was higher for BREs than for the matched volume in 12 of 16 regions (75%; Supplementary Table S26). At $N = 1,000,000$ the projected number of genome-wide-significant variants was higher for BREs in 13 of 16 regions (81%; Supplementary Fig. S37), whereas the projected fraction of SNP heritability captured by those variants was higher for BREs in 6 of 16 (38%; Supplementary Fig. S53). Two regions, L.Amygdala and R.Accumbens, exceeded volume on all three quantities, and none fell below volume on all three (Supplementary Table S26). The fits are not equally powered: 22,878 participants for the embeddings against the larger ENIGMA meta-analysis.

### Supplementary Note 4 | Specificity analyses and comparison with prior subcortical GWAS

The main text reports a descriptive pattern of positive structural and negative neuronal MAGMA cell-type coefficients, together with genetic coupling between subcortical embeddings and two non-brain organ systems. Both findings raise the question of how far they extend. This Note reports five analyses that bound them: three test whether the cell-type pattern is anatomically specific, reaches synaptic function, or resembles what prior subcortical GWAS recovered; two test whether the cross-modal couplings survive an untargeted screen and whether they could instead reflect shared disease genetics.

#### Region specificity of the cell-type enrichment

To test whether the structural enrichment is region-specific (i.e., whether anatomically matched scRNA-seq datasets such as striatal datasets for the Caudate GWAS or hippocampal datasets for the Hippocampus GWAS show higher MAGMA enrichment than non-matched datasets), we compared matched and unmatched structural BETA_STD per region using one-sided Mann-Whitney U tests ($H_1$: matched > unmatched) with BH FDR correction over 15 regions (CSF excluded; see "Matched-region cell-type test", Methods). Zero of 15 regions reached FDR significance (Fig. 5a), with a minimum q of 0.22 (Supplementary Table S27). Eight of 15 regions had numerically higher structural enrichment in matched than unmatched datasets, but none was significantly higher after FDR correction. Because this one-sided test does not establish equivalence, smaller matched-versus-unmatched differences that the present design could not resolve remain possible.

#### Synaptic gene-set analysis

Structural and developmental pathways could still coexist with a classical synaptic signal, so we queried the SynGO database(*7*) by over-representation analysis, submitting each region's full FUMA-mapped gene list as foreground (see "SynGO over-representation analysis", Methods). Between 172 and 669 FUMA-mapped genes per region were submitted, of which 8 to 67 matched SynGO-annotated genes (Supplementary Fig. S54b). At FDR $q < 0.05$, no term was significant in 13 of 16 regions. The only significant term was GO:0099159 (regulation of modification of postsynaptic structure), with $q = 0.023–0.035$ in three left basal-ganglia regions (L.Putamen, L.Pallidum, and L.Accumbens). Five foreground genes contributed in each region: CAMKV, RHOA, STRN, and SNX17 in all three, joined by PDXP in L.Putamen and L.Pallidum and by CDC42 in L.Accumbens (Supplementary Fig. S54a). No term met SynGO's stricter default 1% FDR threshold in any region, and no synaptic vesicle-release, neurotransmitter-receptor, or active-zone term reached $q < 0.05$.

#### Comparison with prior subcortical GWAS

Two prior GWAS of the same structures used different phenotypes, which allows the cell-type and pathway profile reported here to be placed against theirs. García-Marín et al.(*3*) reported that genes associated with intracranial and subcortical volumes were expressed in specific neural cell types in a volume GWAS of 74,898 participants. Our descriptive aggregation showed positive structural and negative neuronal MAGMA coefficients. Zhao et al.(*2*) reported MAGMA gene-set enrichment in "cell morphogenesis involved in differentiation" (GO:0000904) for a subcortical and ventricular shape GWAS, the same class of developmental term recovered by our GO Biological Process analysis. Volume, shape and embedding phenotypes of the same structures therefore show different descriptive cell-type and pathway profiles.

The matched-region test above addresses region-specificity at the level of cell-type pathways, which differs from the level characterised in prior studies. García-Marín et al.(*3*) reported that 91% of TWAS-prioritised genes were associated uniquely with the volume of a single brain structure, a gene-level form of region-specificity. Our test returned no FDR-significant matched-region enrichment among the 15 regions with a matched reference dataset (Fig. 5a). Thus, region-specificity was not detected at the cell-type level in these reference data, although smaller region-specific differences remain possible.

#### Untargeted cross-modal screening

To test whether BRE phenotypes are genetically coupled with non-brain organ systems, we first computed bivariate LDSC genetic correlations between the five BRE dimensions with the highest fastGWA-REML $h^2$ ranking in each region and the full panel of OCT retinal layer-thickness traits (3,680 pairs: 16 regions × 5 dimensions × 46 OCT traits; Supplementary Fig. S55) and cardiac MRI-derived phenotypes (6,560 pairs: 16 regions × 5 dimensions × 82 cardiac phenotypes; Supplementary Fig. S56). Benjamini–Hochberg correction was applied separately across the 3,680 OCT and 6,560 cardiac estimates, respectively (see "LDSC bivariate genetic correlation: untargeted analysis", Methods). Neither modality yielded an FDR-significant association (OCT: minimum $q = 0.184$; cardiac: minimum $q = 0.44$). This screen cannot distinguish an absence of coupling from the multiple-testing burden of several thousand pairs. The literature-selected comparisons in the main text address the same question over fewer tests.

#### Genetic correlation with brain-related disorders and traits

To test whether the BRE–OCT and BRE–cardiac couplings could be a secondary consequence of shared psychiatric or neurological disease genetics, we computed bivariate LDSC genetic correlations between the five BRE dimensions with the highest fastGWA-REML $h^2$ ranking in each region and ten brain-related traits: eight disorders (ADHD, ALS, ASD, Alzheimer's disease, MDD, bipolar disorder, schizophrenia, and ischaemic stroke), neuroticism, and sleep duration. Of 800 planned pairs, 797 yielded valid estimates; the three failures all involved R.Thalamus dimension 30, with Alzheimer's disease, bipolar disorder, and MDD (Supplementary Fig. S43; Supplementary Table S28; see "LDSC bivariate genetic correlation: untargeted analysis", Methods). No pair survived BH FDR correction across the 797 valid estimates (minimum $q = 0.319$; smallest-q estimate: R.Thalamus dimension 113 × ASD, $rg = -0.372$, $q = 0.319$).

The two couplings this bears on are reported in the main text: thalamus embeddings with ganglion-cell inner-plexiform layer thickness, which survives FDR correction, and R.Hippocampus with inner nuclear layer thickness, which is nominal and does not (Fig. 6). Shared disease genetics is a candidate explanation for both. Schizophrenia and neurodevelopmental disorder liability could affect thalamic structure and visual processing together, and Alzheimer's disease liability could affect hippocampal structure and retinal thinning together. Neither appeared here at FDR significance. At 797 pairs with a minimum q of 0.319 the screen is not powered to exclude a small shared component, so these confounds are undetected rather than ruled out.

### Supplementary Note 5 | Pathway enrichment and effector-gene prioritisation

The descriptive cell-type analysis showed positive structural and negative neuronal MAGMA coefficients, but it does not identify which biological processes those cell populations are engaged in or which genes at each locus are most likely to be responsible. This Note reports the two analyses that address those questions: gene-set enrichment across Gene Ontology Biological Process terms and gene prioritisation by polygenic priority score.

#### Gene Ontology Biological Process enrichment

We applied MAGMA gene-set enrichment against a fixed set of 7,744 GO Biological Process (GOBP) terms independently in each of the 16 regions (see "MAGMA GO Biological Process enrichment", Methods). Each region returned between 72 and 376 FDR-significant terms, fewest for R. Thalamus and most for R. Accumbens. Of these, 379 terms reached FDR significance in at least three regions (Fig. 5c; Supplementary Table S13).

The category assignments below are descriptive keyword-based classes, as defined in Methods. Among the 379 cross-regional terms, structural/ECM/glial terms accounted for 51 (13.5%) and morphogenesis/developmental terms for 87 (23.0%), together comprising 36.4% of the 379 cross-regional terms. Structural GO terms enriched in all 16/16 regions included mesenchyme development (mean $-\log_{10}(p) = 6.89$), chondrocyte differentiation (6.12), osteoblast differentiation (5.50), and vasculature development (4.91). Morphogenesis terms enriched in $\geq 14$ of 16 regions included regulation of cell differentiation (16/16 regions; mean $-\log_{10}(p) = 6.40$), regulation of anatomical structure morphogenesis (15/16 regions; mean $-\log_{10}(p) = 6.50$), and ameboidal cell migration (14/16 regions; mean $-\log_{10}(p) = 4.68$). These are developmental processes that determine organ size, shape, and tissue composition, rather than mature neural circuit functions (Fig. 5c; Supplementary Table S13).

The appearance of skeletal GO terms (mesenchyme development, chondrocyte differentiation, osteoblast differentiation) might suggest cross-trait pleiotropy with musculoskeletal phenotypes rather than direct brain-structural biology. Two observations bear on that reading. MAGMA cell-type analysis over the human brain single-cell panel, which comprises 42 to 44 datasets depending on the region, showed positive associations for fibroblasts, leptomeningeal cells, astrocytes and vascular endothelial cells (Fig. 5b; Supplementary Fig. S38; see "MAGMA cell-type enrichment", Methods), consistent with involvement of brain connective-tissue-associated cell types. That panel contains no skeletal cell type, so it cannot establish whether the same genes also act in bone or cartilage. Zhao et al.(*2*) reported MAGMA gene-set enrichment in "cell morphogenesis involved in differentiation" (GO:0000904) for a subcortical and ventricular shape GWAS, so developmental morphogenesis terms are recovered by a shape-based subcortical GWAS as well as by the embeddings. The skeletal terms reported here have no counterpart in that study, and pleiotropy with musculoskeletal traits is untested.

Neuronal/CNS developmental terms accounted for 44/379 cross-regional terms (11.6%). Neurogenesis was FDR-significant in 14 of 16 regions (mean $-\log_{10}(p)$ over all 16 regions = 6.75; Fig. 5c; Supplementary Table S13). As a Gene Ontology term it denotes the developmental production of neurons, a morphogenetic process, and is distinct from mature neuronal functions. This is compatible with the descriptive cell-type aggregation, which showed negative neuronal coefficients while the GO analysis recovered neuronal-developmental processes; the two analyses address different biological levels rather than opposing signals.

#### Effector-gene prioritisation

The polygenic priority score (PoPS)(*8*) integrates MAGMA gene-level associations with 57,742 genome-wide gene features (gene expression, biological pathways, and protein–protein interactions) to prioritise candidate genes at GWAS loci (see "Polygenic priority score (PoPS) gene prioritisation", Methods). Across the 276 aggregate loci, PoPS nominated 342 unique candidate effector genes, counted as gene symbols, at 100 loci (36.2%); these correspond to 343 Ensembl gene identifiers, with one symbol mapping to two identifiers. At 78 of these 100 loci (28.3% of the 276 aggregate loci), the top-ranked PoPS gene also satisfied the closest-gene criterion defined in Methods, yielding 84 unique Tier 1 effector genes (Supplementary Table S29). The five highest-scoring Tier 1 nominations were BMP4 (PoPS score 4.93), PTCH1 (3.67), SLC39A8 (3.59), HEY2 (3.14), and TUBA1A (2.59) (Supplementary Fig. S57). At the chr17q21 H1/H2 inversion locus (lead variant rs76539714), WNT3 was PoPS rank 1 in 15 of 16 contributing regions and rank 3 in L.Accumbens, with a maximum score of 4.36. MAPT was rank 2 in 14 of 16 regions, rank 3 in one, and rank 5 in one. WNT3 met the Tier 1 criterion in 3 of 16 regions, whereas MAPT did not reach Tier 1 in any region.

Cross-method agreement was evaluated over eligible locus × region pairs in which PoPS had a top-ranked gene and the comparison method nominated at least one gene among that locus's top-five PoPS candidates. Agreement was recorded when the PoPS top-ranked gene belonged to the gene set nominated by the comparison method. Under this definition, agreement was 70.5% (303/430) with the closest-gene method, 91.3% (410/449) with FUMA positional mapping, 79.1% (302/382) with FUMA eQTL mapping, and 74.9% (257/343) with FUMA chromatin-interaction mapping (Supplementary Fig. S58). For positional, eQTL, and chromatin-interaction mapping, these values therefore represent set-membership agreement rather than top-one-versus-top-one concordance. Seven of the 84 Tier 1 genes are named members of these signalling families: BMP4, WNT3, WNT16, DAAM1, DACT1, HEY2, and PTCH1 (Supplementary Table S29). These are the same programmes represented among the cross-regional GO terms. No enrichment test was applied to the prioritised gene set, and the two analyses share the same MAGMA gene-level input, so they are not independent.

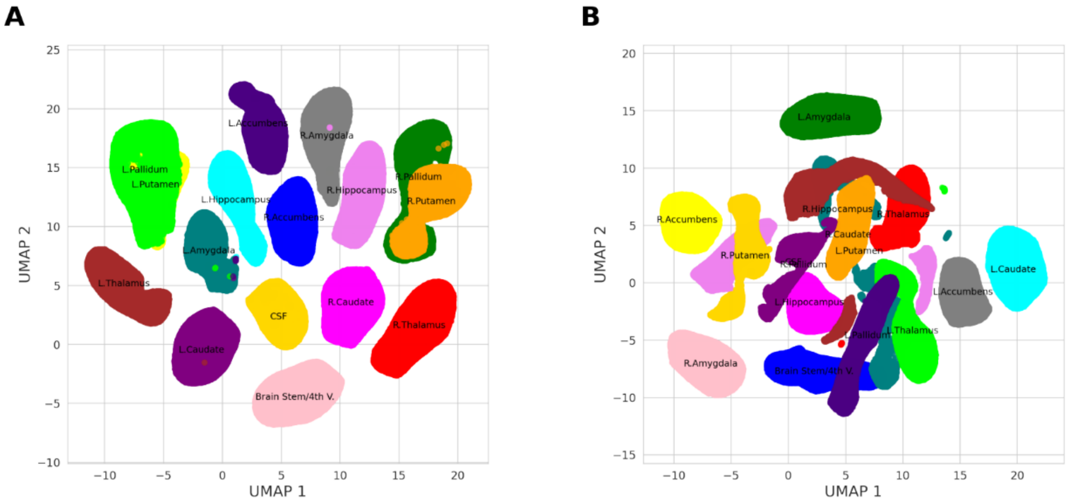


**Supplementary Fig. S1 | Low-resolution and combined-resolution UMAP projections.** UMAP of 128-dimensional BREs from the discovery cohort ($N = 22,985$) for all 16 regions using (a) low-resolution (coarse-scale, $6×6×6$) and (b) combined-resolution embeddings formed by independently upsampling the fine- and coarse-scale whole-volume feature maps to input resolution and summing them element-wise before regional mean pooling. See Fig. 2a for the corresponding high-resolution UMAP.

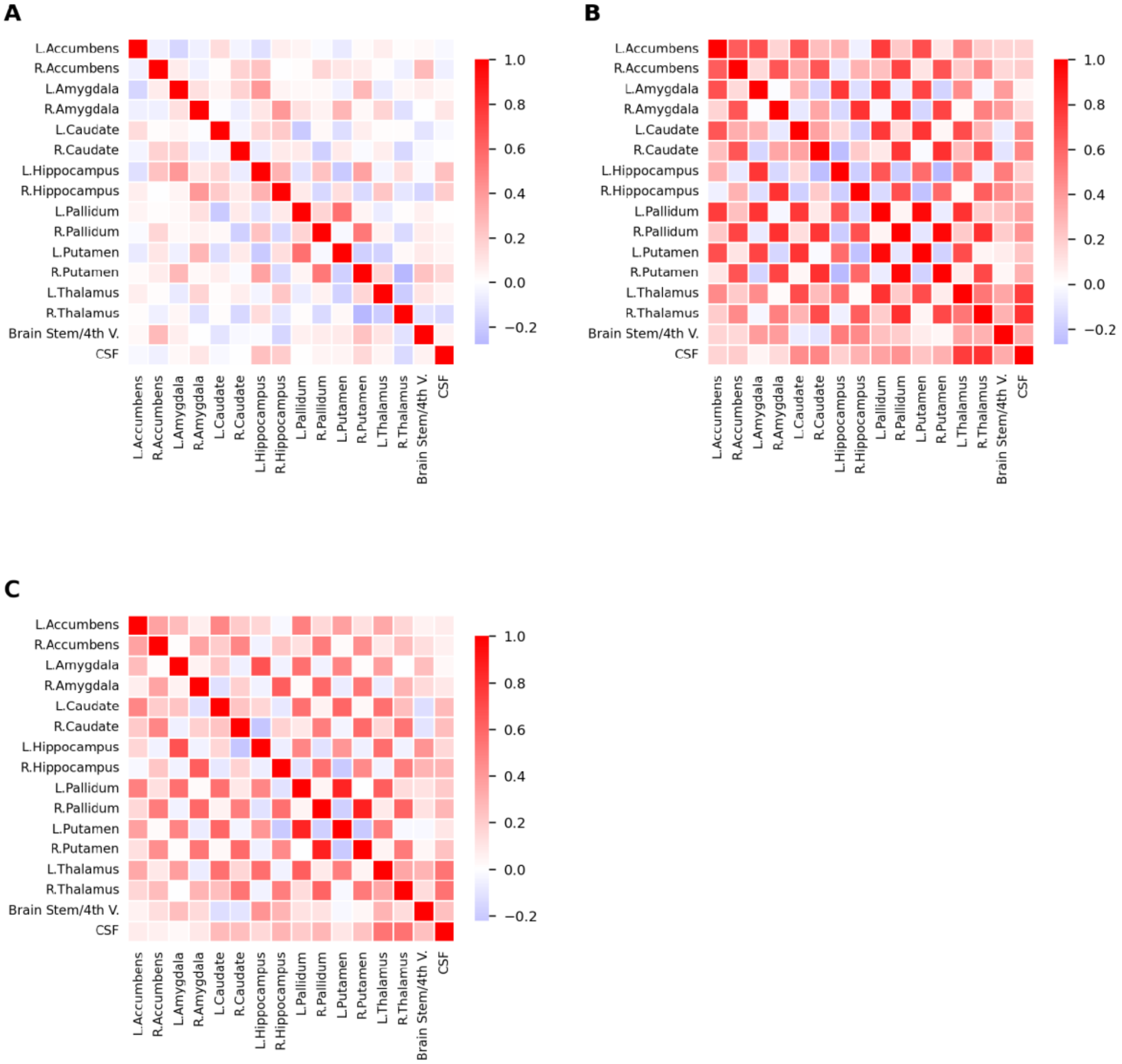


**Supplementary Fig. S2 | Pairwise inter-regional BRE correlation structure at three embedding resolutions.** Heatmaps show mean pairwise Pearson correlation of 128-dimensional BREs between all pairs of the 16 regions in the discovery cohort ($N = 22,985$) for (a) high-resolution fine-scale ($48×48×48$), (b) low-resolution coarse-scale ($6×6×6$), and (c) combined-resolution embeddings formed by element-wise summation of the independently upsampled fine- and coarse-scale feature maps before regional mean pooling.

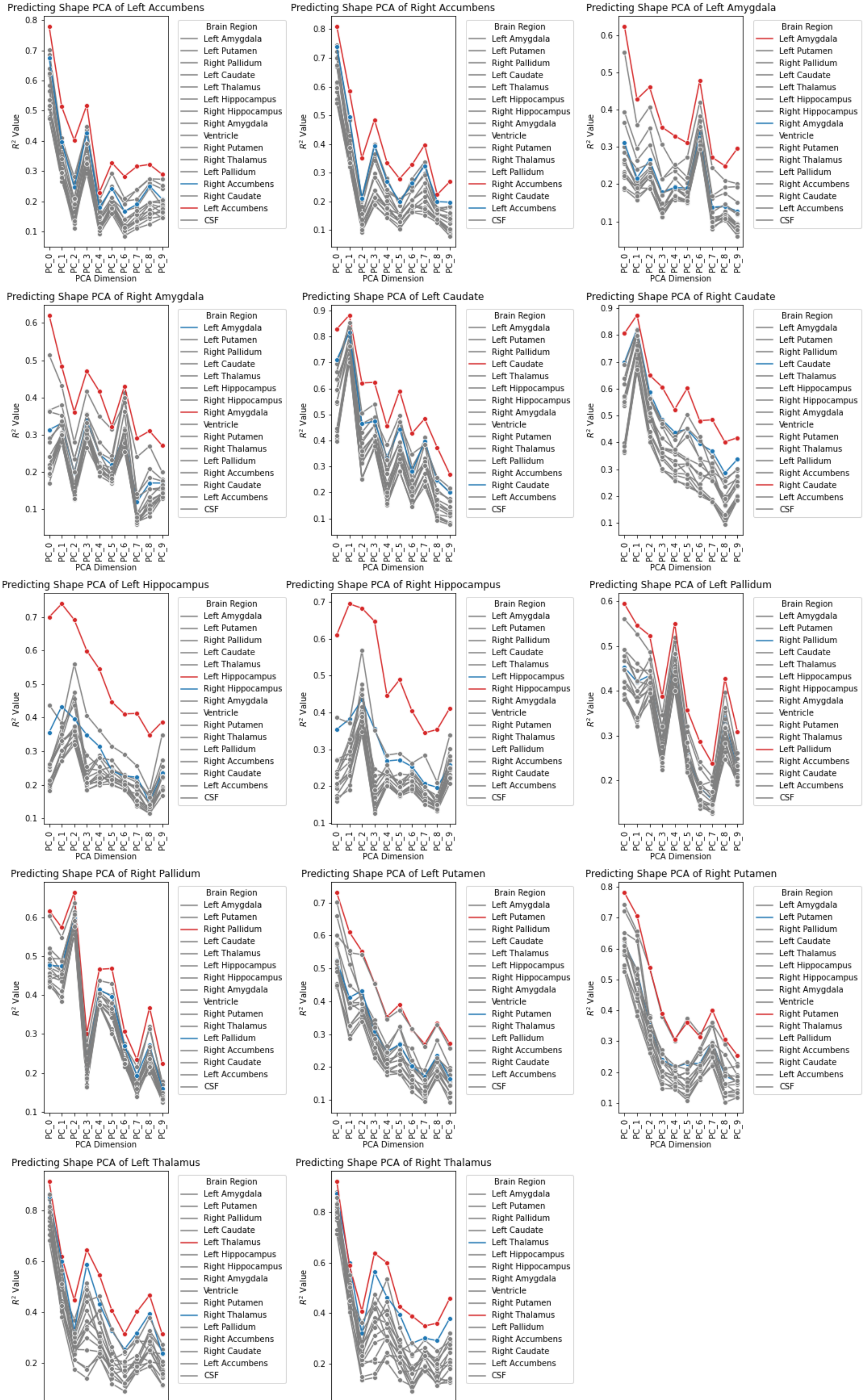

Predicting Shape PCA of Left Accumbens
$R^2$ Value
0.8 0.7 0.6 0.5 0.4 0.3 0.2 0.1
PC_0 PC_1 PC_2 PC_3 PC_4 PC_5 PC_6 PC_7 PC_8 PC_9
PCA Dimension
Brain Region
Left Amygdala
Left Putamen
Right Pallidum
Left Caudate
Left Thalamus
Left Hippocampus
Right Hippocampus
Right Amygdala
Ventricle
Right Putamen
Right Thalamus
Left Pallidum
Right Accumbens
Right Caudate
Left Accumbens
CSF

Predicting Shape PCA of Right Accumbens
$R^2$ Value
0.8 0.7 0.6 0.5 0.4 0.3 0.2 0.1
PC_0 PC_1 PC_2 PC_3 PC_4 PC_5 PC_6 PC_7 PC_8 PC_9
PCA Dimension
Brain Region
Left Amygdala
Left Putamen
Right Pallidum
Left Caudate
Left Thalamus
Left Hippocampus
Right Hippocampus
Right Amygdala
Ventricle
Right Putamen
Right Thalamus
Left Pallidum
Right Accumbens
Right Caudate
Left Accumbens
CSF

Predicting Shape PCA of Left Amygdala
$R^2$ Value
0.6 0.5 0.4 0.3 0.2 0.1
PC_0 PC_1 PC_2 PC_3 PC_4 PC_5 PC_6 PC_7 PC_8 PC_9
PCA Dimension
Brain Region
Left Amygdala
Left Putamen
Right Pallidum
Left Caudate
Left Thalamus
Left Hippocampus
Right Hippocampus
Right Amygdala
Ventricle
Right Putamen
Right Thalamus
Left Pallidum
Right Accumbens
Right Caudate
Left Accumbens
CSF

Predicting Shape PCA of Right Amygdala
$R^2$ Value
0.6 0.5 0.4 0.3 0.2 0.1
PC_0 PC_1 PC_2 PC_3 PC_4 PC_5 PC_6 PC_7 PC_8 PC_9
PCA Dimension
Brain Region
Left Amygdala
Left Putamen
Right Pallidum
Left Caudate
Left Thalamus
Left Hippocampus
Right Hippocampus
Right Amygdala
Ventricle
Right Putamen
Right Thalamus
Left Pallidum
Right Accumbens
Right Caudate
Left Accumbens
CSF

Predicting Shape PCA of Left Caudate
$R^2$ Value
0.9 0.8 0.7 0.6 0.5 0.4 0.3 0.2 0.1
PC_0 PC_1 PC_2 PC_3 PC_4 PC_5 PC_6 PC_7 PC_8 PC_9
PCA Dimension
Brain Region
Left Amygdala
Left Putamen
Right Pallidum
Left Caudate
Left Thalamus
Left Hippocampus
Right Hippocampus
Right Amygdala
Ventricle
Right Putamen
Right Thalamus
Left Pallidum
Right Accumbens
Right Caudate
Left Accumbens
CSF

Predicting Shape PCA of Right Caudate
$R^2$ Value
0.9 0.8 0.7 0.6 0.5 0.4 0.3 0.2 0.1
PC_0 PC_1 PC_2 PC_3 PC_4 PC_5 PC_6 PC_7 PC_8 PC_9
PCA Dimension
Brain Region
Left Amygdala
Left Putamen
Right Pallidum
Left Caudate
Left Thalamus
Left Hippocampus
Right Hippocampus
Right Amygdala
Ventricle
Right Putamen
Right Thalamus
Left Pallidum
Right Accumbens
Right Caudate
Left Accumbens
CSF

Predicting Shape PCA of Left Hippocampus
$R^2$ Value
0.7 0.6 0.5 0.4 0.3 0.2 0.1
PC_0 PC_1 PC_2 PC_3 PC_4 PC_5 PC_6 PC_7 PC_8 PC_9
PCA Dimension
Brain Region
Left Amygdala
Left Putamen
Right Pallidum
Left Caudate
Left Thalamus
Left Hippocampus
Right Hippocampus
Right Amygdala
Ventricle
Right Putamen
Right Thalamus
Left Pallidum
Right Accumbens
Right Caudate
Left Accumbens
CSF

Predicting Shape PCA of Right Hippocampus
$R^2$ Value
0.7 0.6 0.5 0.4 0.3 0.2 0.1
PC_0 PC_1 PC_2 PC_3 PC_4 PC_5 PC_6 PC_7 PC_8 PC_9
PCA Dimension
Brain Region
Left Amygdala
Left Putamen
Right Pallidum
Left Caudate
Left Thalamus
Left Hippocampus
Right Hippocampus
Right Amygdala
Ventricle
Right Putamen
Right Thalamus
Left Pallidum
Right Accumbens
Right Caudate
Left Accumbens
CSF

Predicting Shape PCA of Left Pallidum
$R^2$ Value
0.6 0.5 0.4 0.3 0.2
PC_0 PC_1 PC_2 PC_3 PC_4 PC_5 PC_6 PC_7 PC_8 PC_9
PCA Dimension
Brain Region
Left Amygdala
Left Putamen
Right Pallidum
Left Caudate
Left Thalamus
Left Hippocampus
Right Hippocampus
Right Amygdala
Ventricle
Right Putamen
Right Thalamus
Left Pallidum
Right Accumbens
Right Caudate
Left Accumbens
CSF

Predicting Shape PCA of Right Pallidum
$R^2$ Value
0.6 0.5 0.4 0.3 0.2 0.1
PC_0 PC_1 PC_2 PC_3 PC_4 PC_5 PC_6 PC_7 PC_8 PC_9
PCA Dimension
Brain Region
Left Amygdala
Left Putamen
Right Pallidum
Left Caudate
Left Thalamus
Left Hippocampus
Right Hippocampus
Right Amygdala
Ventricle
Right Putamen
Right Thalamus
Left Pallidum
Right Accumbens
Right Caudate
Left Accumbens
CSF

Predicting Shape PCA of Left Putamen
$R^2$ Value
0.7 0.6 0.5 0.4 0.3 0.2 0.1
PC_0 PC_1 PC_2 PC_3 PC_4 PC_5 PC_6 PC_7 PC_8 PC_9
PCA Dimension
Brain Region
Left Amygdala
Left Putamen
Right Pallidum
Left Caudate
Left Thalamus
Left Hippocampus
Right Hippocampus
Right Amygdala
Ventricle
Right Putamen
Right Thalamus
Left Pallidum
Right Accumbens
Right Caudate
Left Accumbens
CSF

Predicting Shape PCA of Right Putamen
$R^2$ Value
0.8 0.7 0.6 0.5 0.4 0.3 0.2 0.1
PC_0 PC_1 PC_2 PC_3 PC_4 PC_5 PC_6 PC_7 PC_8 PC_9
PCA Dimension
Brain Region
Left Amygdala
Left Putamen
Right Pallidum
Left Caudate
Left Thalamus
Left Hippocampus
Right Hippocampus
Right Amygdala
Ventricle
Right Putamen
Right Thalamus
Left Pallidum
Right Accumbens
Right Caudate
Left Accumbens
CSF

Predicting Shape PCA of Left Thalamus
$R^2$ Value
0.8 0.6 0.4 0.2
Brain Region
Left Amygdala
Left Putamen
Right Pallidum
Left Caudate
Left Thalamus
Left Hippocampus
Right Hippocampus
Right Amygdala
Ventricle
Right Putamen
Right Thalamus
Left Pallidum
Right Accumbens
Right Caudate
Left Accumbens
CSF

Predicting Shape PCA of Right Thalamus
$R^2$ Value
0.8 0.6 0.4 0.2
Brain Region
Left Amygdala
Left Putamen
Right Pallidum
Left Caudate
Left Thalamus
Left Hippocampus
Right Hippocampus
Right Amygdala
Ventricle
Right Putamen
Right Thalamus
Left Pallidum
Right Accumbens
Right Caudate
Left Accumbens
CSF

**Supplementary Fig. S3 | Prediction of regional deformation components from BREs across the 14 bilateral subcortical structures.** Out-of-sample coefficient of determination ($R^2 = 1 - SS\_res/SS\_tot$ on held-out folds, averaged over 5-fold cross-validation) for predicting each Jacobian-determinant principal component ($PC_0$–$PC_9$) of the target structure (one panel per target) from each source region's 128-dimensional BRE (one line per source). For the 12 non-thalamic targets, the 20 left- and right-thalamus Jacobian components were included as additional predictors in every model; thalamic targets were predicted from the BRE alone. "Ventricle" in the legend denotes the brainstem/fourth-ventricle BRE. Brainstem and CSF appear as predictors only, having no bilateral deformation target.

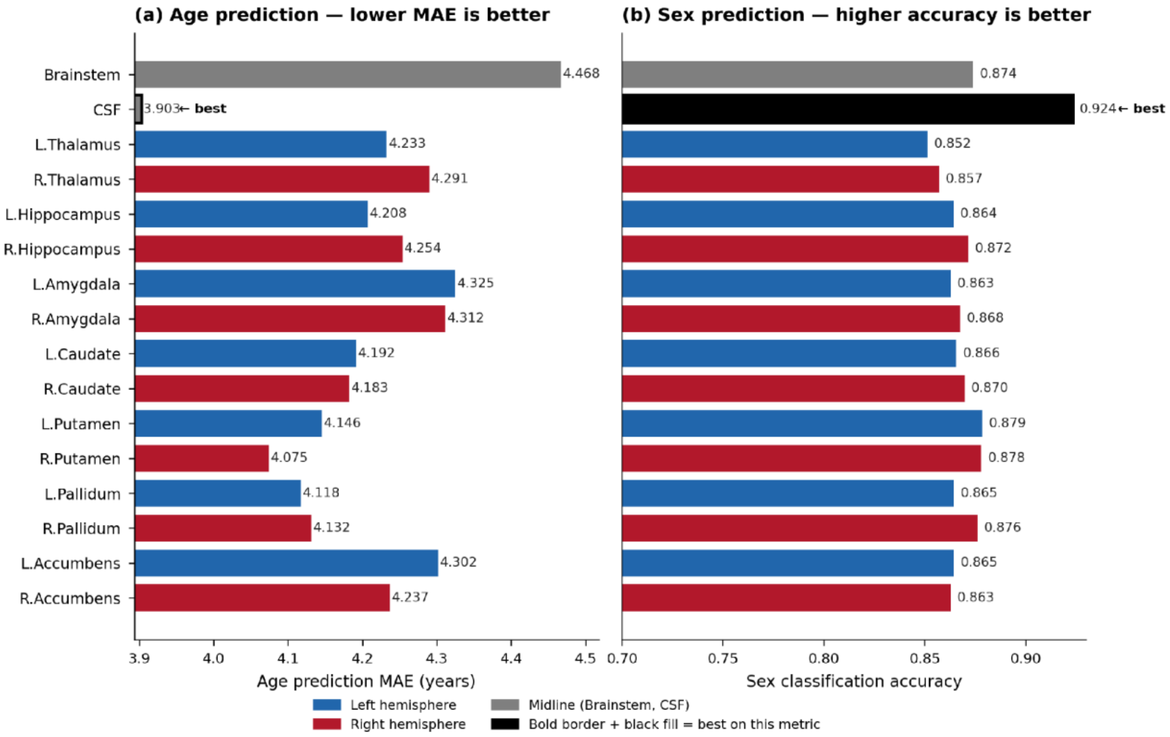


**Supplementary Fig. S4 | Age and sex predictability from brain region embeddings, per region, after controlling for head size.** Per-region 10-fold cross-validated prediction performance in the participants with complete age, sex and head-size covariates (N = 22,916 of the discovery cohort), with linear regression for age and logistic regression for genetic sex. The predictor matrix for each region comprises the 128 BRE dimensions plus UK Biobank Data-Field 25000 (volumetric scaling factor, the inverse of head size). The two metrics are shown as independent bar charts in a shared anatomical region order so a reader can scan each region horizontally from one metric to the other. a, Age prediction mean absolute error (MAE, years) per region. b, Sex classification accuracy per region. Bar colours indicate hemisphere (blue = left, red = right, grey = midline). Best-on-metric bars are outlined in black. The regression protocol is described in "Brain region embedding characterization", Methods.

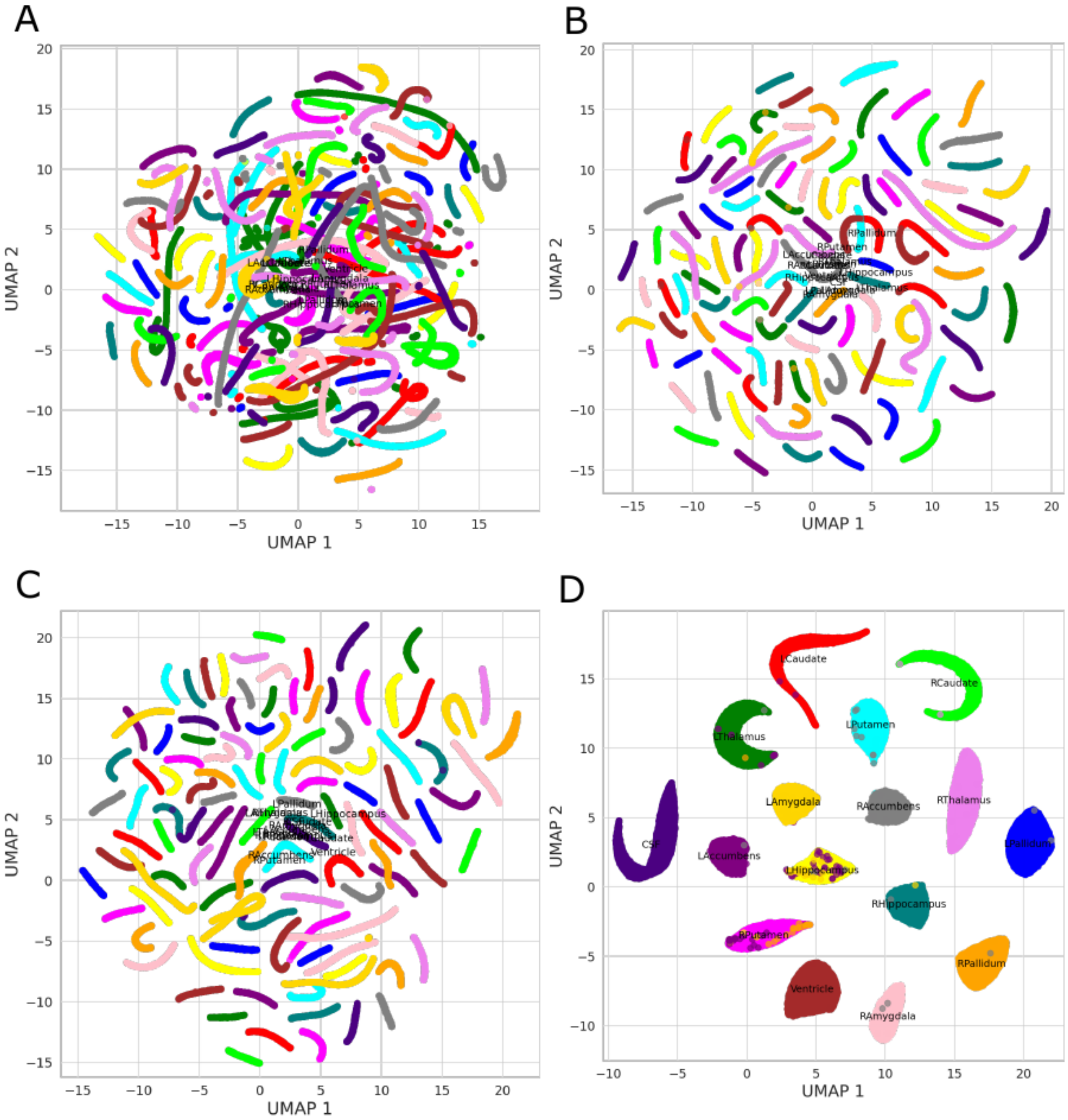


**Supplementary Fig. S5 | UMAP projections of ablation embedding models.** 128-dimensional BREs from the discovery imaging cohort projected to 2D via UMAP for: (A–C) the untrained model (randomly initialized weights) across high-resolution, low-resolution, and combined feature maps, and (D) UDIP-Voxel (reconstruction autoencoder, no contrastive loss). Each point represents one participant; colours indicate brain region.

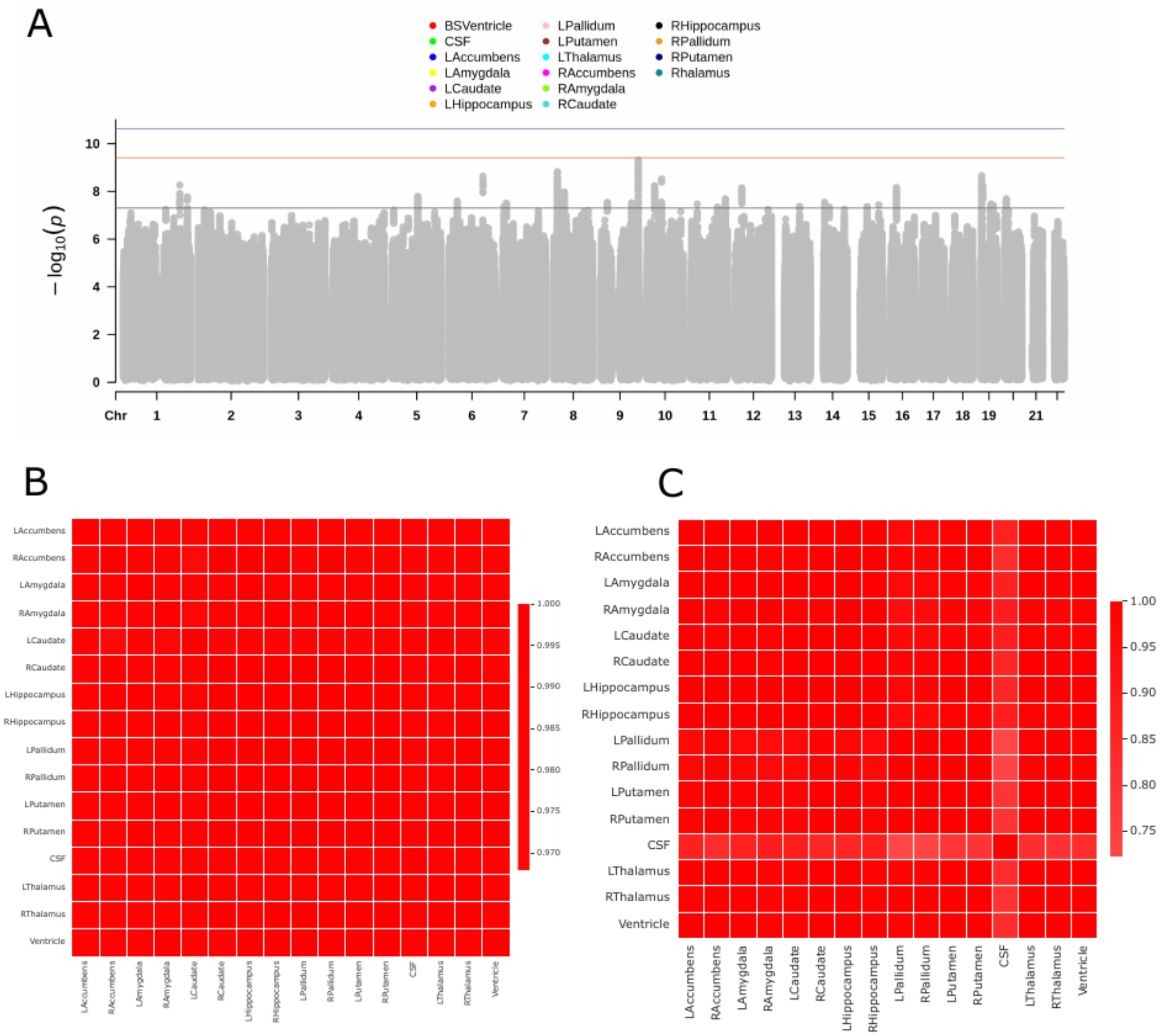


**Supplementary Fig. S6 | FUMA analysis and embedding correlation for the untrained model.** (a) Combined Manhattan plot displaying loci discovered using the untrained model's high-resolution embeddings. The three horizontal lines indicate significance thresholds at $5×10^{-8}$ (bottom), $5×10^{-8}/128$ (middle), and $5×10^{-8}/(128×16)$ (top). (b) Heatmap of Pearson correlation coefficients among the 128 high-resolution embedding dimensions of the untrained model. (c) Heatmap of Pearson correlation coefficients among the 128 low-resolution embedding dimensions of the untrained model.

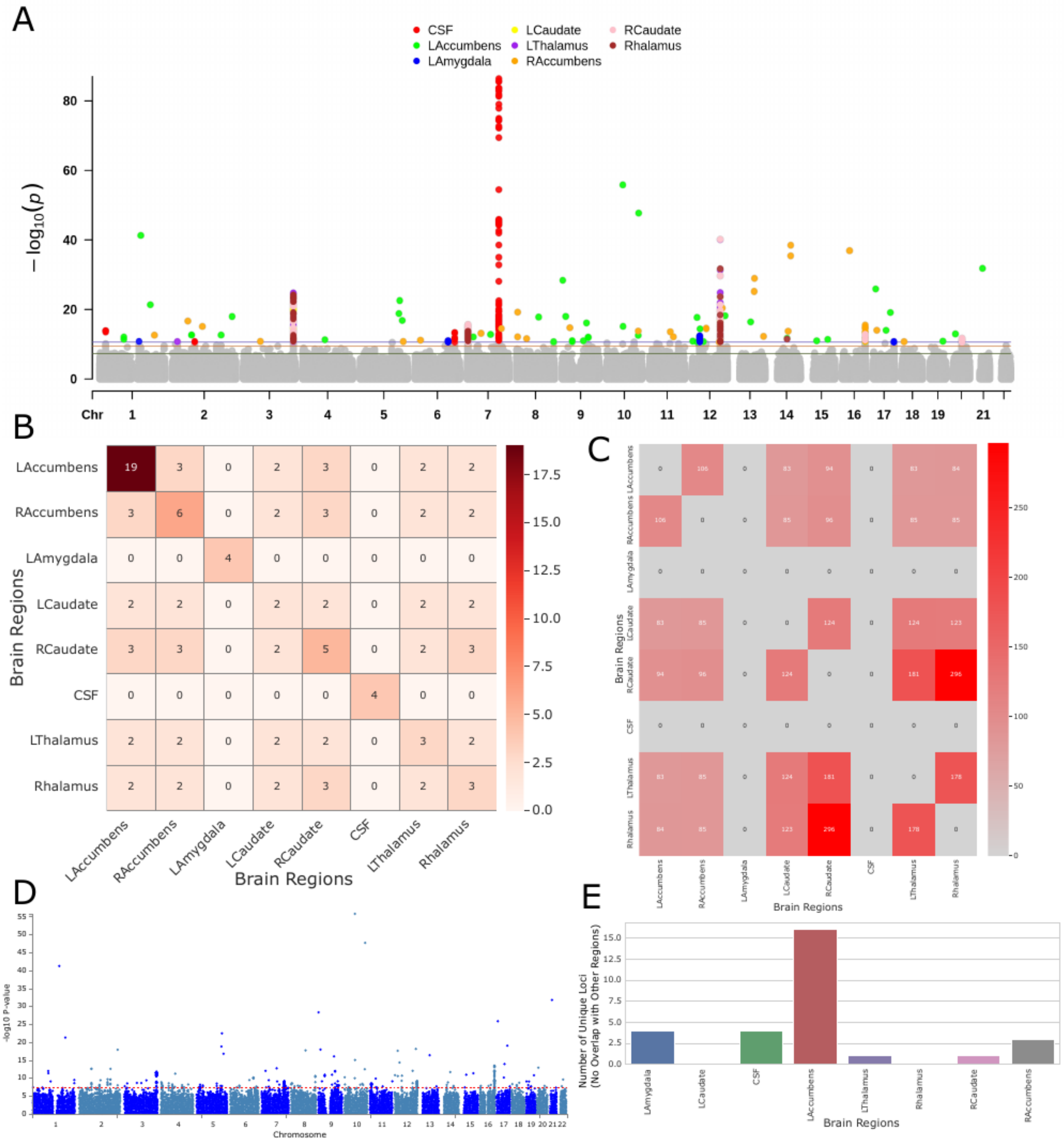


**Supplementary Fig. S7 | FUMA analysis and loci structure for the UDIP-Voxel baseline model.** UDIP-Voxel is a reconstruction autoencoder without voxel contrastive loss whose 128-dimensional last decoder layer was used as regional embeddings. (a) Combined Manhattan plot displaying loci discovered across regions where GWAS was feasible. Loci from several brain regions are absent. (b) Heatmap of loci shared between brain regions at the strictest significance threshold ($5 \times 10^{-8}/(128 \times 16)$). (c) Heatmap of shared significant SNPs at the strictest threshold. (d) Manhattan plot for the left accumbens. (e) Bar chart of unique loci per brain region (loci not shared with any other region).

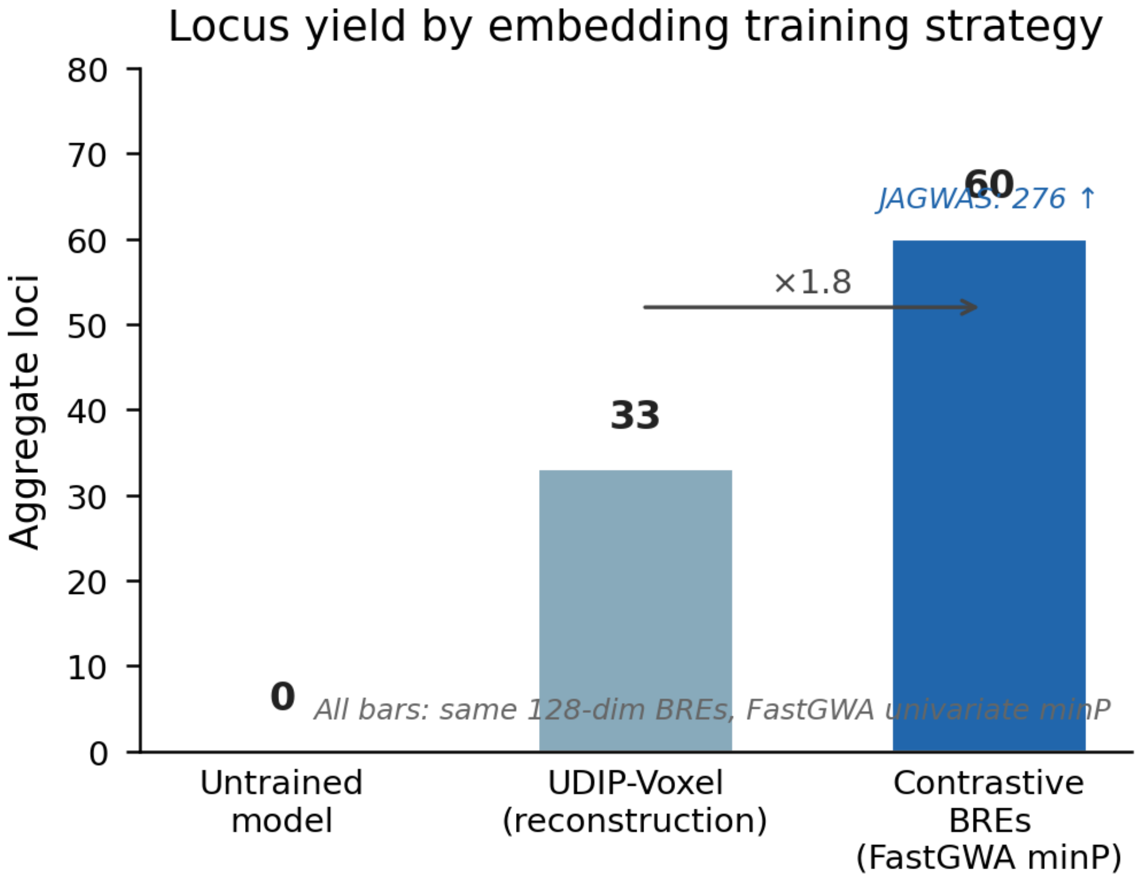


**Supplementary Fig. S8 | Locus yield as a function of embedding training strategy.** Total non-overlapping aggregate loci identified using FastGWA univariate minP for three 128-dimensional embedding strategies: untrained model (0 loci), UDIP-Voxel reconstruction autoencoder (33 loci), and contrastive BRAVE (60 loci; ×1.8 over UDIP-Voxel). For reference, contrastive BRAVE with JAGWAS multivariate testing yields 276 loci (↑, shown separately). All models use the same regional aggregation pipeline, same embedding dimension, and same GWAS cohort. Differences in yield are attributable solely to the embedding training objective.

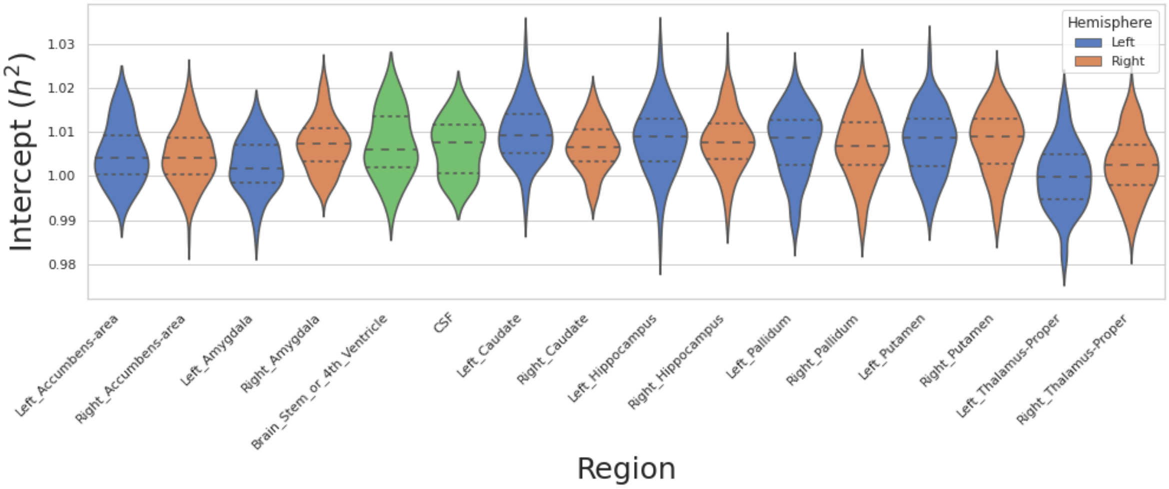


**Supplementary Fig. S9 | LDSC intercepts are uniformly close to 1.0 across all 16 analyzed regions.** Violin plots show the distribution of LD Score regression intercepts for LDSC-qualified BRE dimensions in each region.

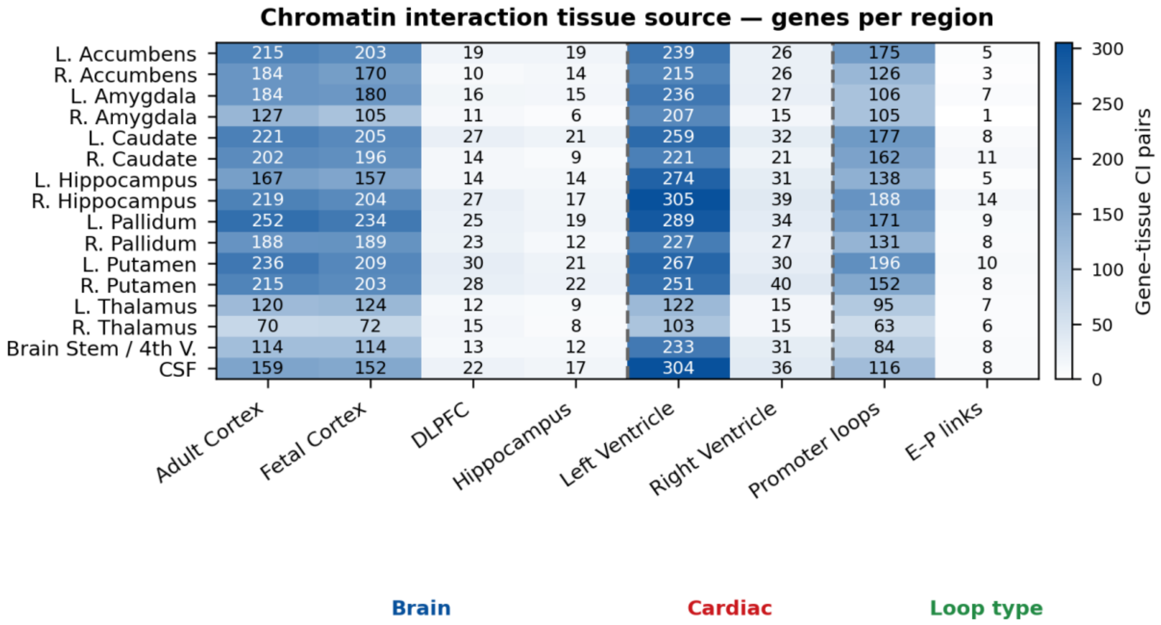


**Supplementary Fig. S10 | Chromatin-interaction mapping of JAGWAS loci by interaction dataset.** Each cell gives the number of FUMA-mapped genes in a region (row) that were linked to that region's genomic risk loci through the indicated chromatin-interaction dataset (column; FUMA chromatin-interaction mapping, FDR $< 1 \times 10^{-6}$). Datasets: adult and fetal cortex Hi-C (Giusti-Rodriguez et al. 2019); dorsolateral prefrontal cortex, hippocampus, and heart left- and right-ventricle Hi-C (GSE87112); PsychENCODE promoter-anchored loops and enhancer–promoter links. A gene linked through several datasets is counted once in each. "Left Ventricle" and "Right Ventricle" denote cardiac tissue, not the cerebral ventricles.

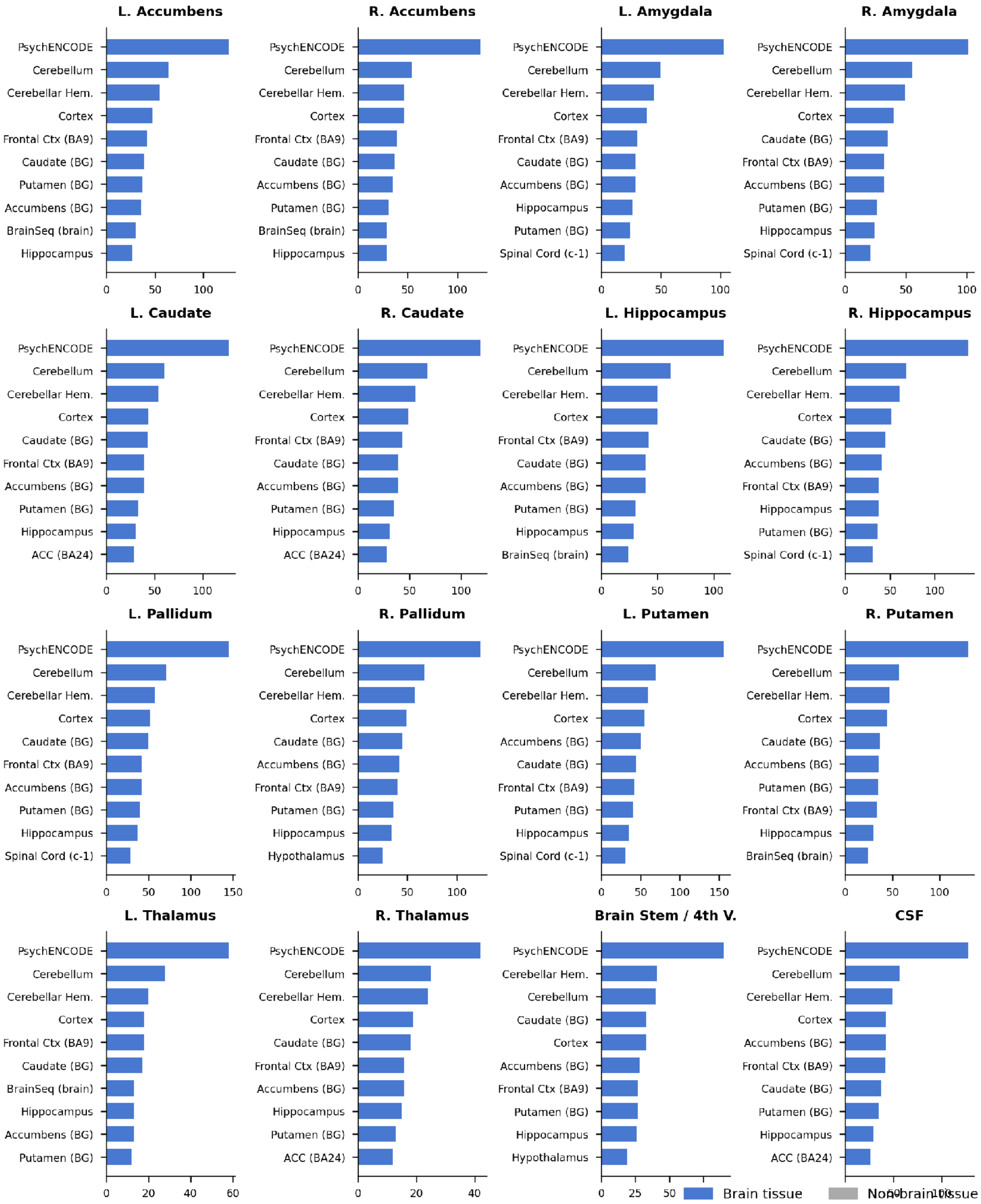


**Supplementary Fig. S11 | eQTL mapping of JAGWAS loci by eQTL dataset.** For each of the 16 analyzed regions, bars show the ten eQTL datasets with the largest number of unique genes mapped to that region's genomic risk loci through significant eQTLs in FUMA eQTL mapping, out of the 26 brain eQTL datasets used (13 GTEx v8 brain tissues, 11 BRAINEAC datasets, PsychENCODE and BrainSeq). A gene mapped through several datasets is counted in each. All datasets are brain tissue.

1

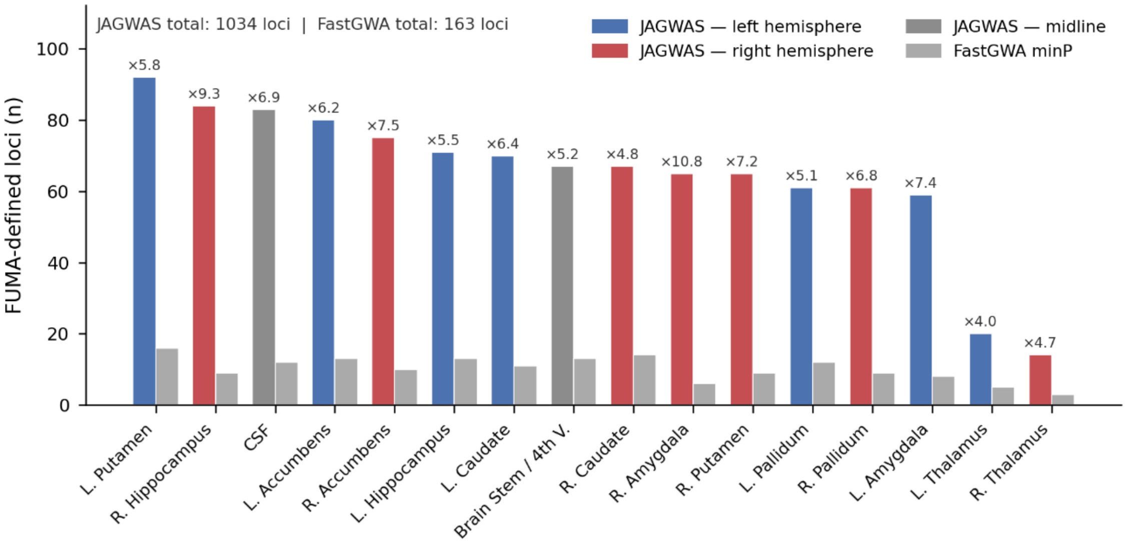


**Supplementary Fig. S12 | Per-region FUMA-defined loci: JAGWAS vs FastGWA univariate minP baseline.** Grouped bars show, for each analyzed region, the number of genomic risk loci defined by FUMA in that region's own analysis, before overlapping loci were merged across regions, for JAGWAS (coloured: blue = left hemisphere, red = right hemisphere, grey = midline structures) and FastGWA minP (light grey), ordered by descending JAGWAS count (totals 1,034 and 163). The ratio of JAGWAS to FastGWA loci is annotated above each JAGWAS bar. Merging overlapping loci across regions gives 276 and 60 aggregate loci, respectively. The FastGWA minP threshold applied was $5 \times 10^{-8}/(128 \times 16) = 2.44 \times 10^{-11}$ (Bonferroni-corrected across 128 dimensions and 16 regions).

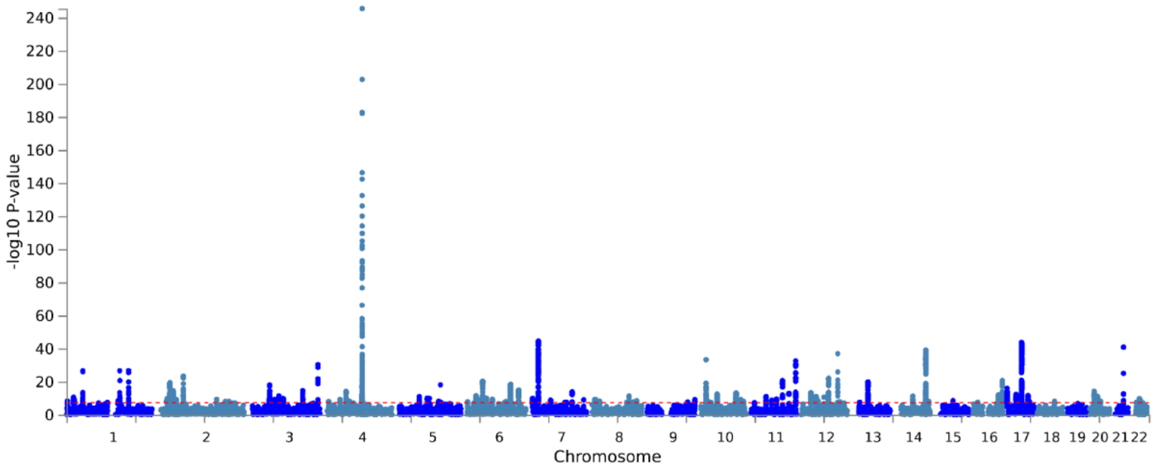


**Supplementary Fig. S13 | JAGWAS Manhattan plot — Left Accumbens-area.** Per-SNP $-\log_{10}(p)$ from the JAGWAS omnibus test (128-dim BRE) across the genome. Genome-wide significance threshold ($p=3.125\times10^{-9}$, Bonferroni for 16 regions) shown as dashed line.

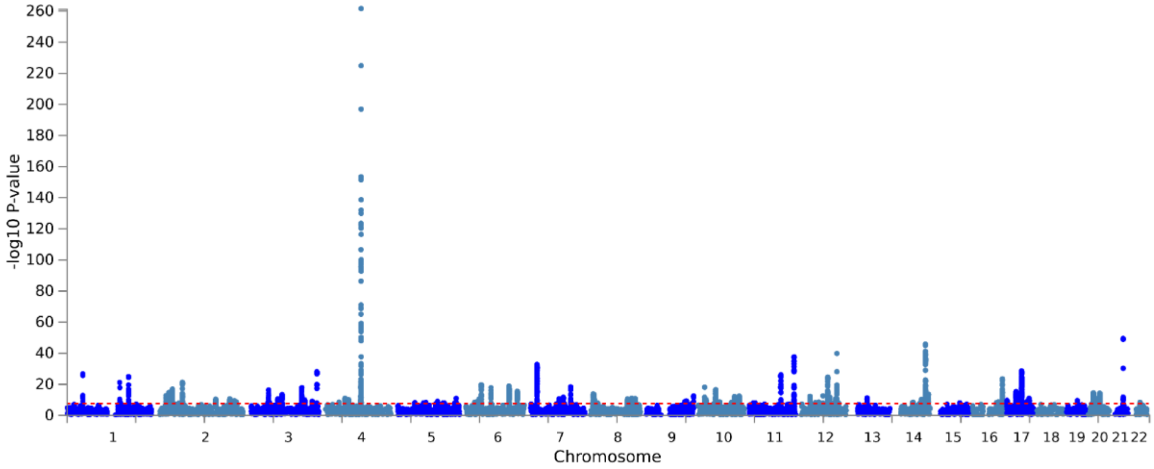


**Supplementary Fig. S14 | JAGWAS Manhattan plot — Right Accumbens-area.** Significance threshold and plot format as in Supplementary Fig. S13.

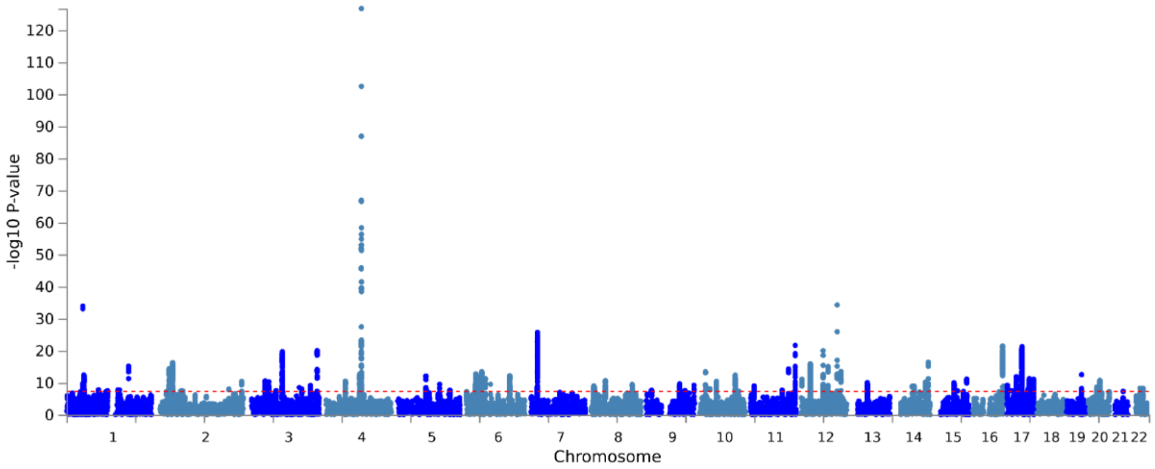


**Supplementary Fig. S15 | JAGWAS Manhattan plot — Left Amygdala.** Significance threshold and plot format as in Supplementary Fig. S13.

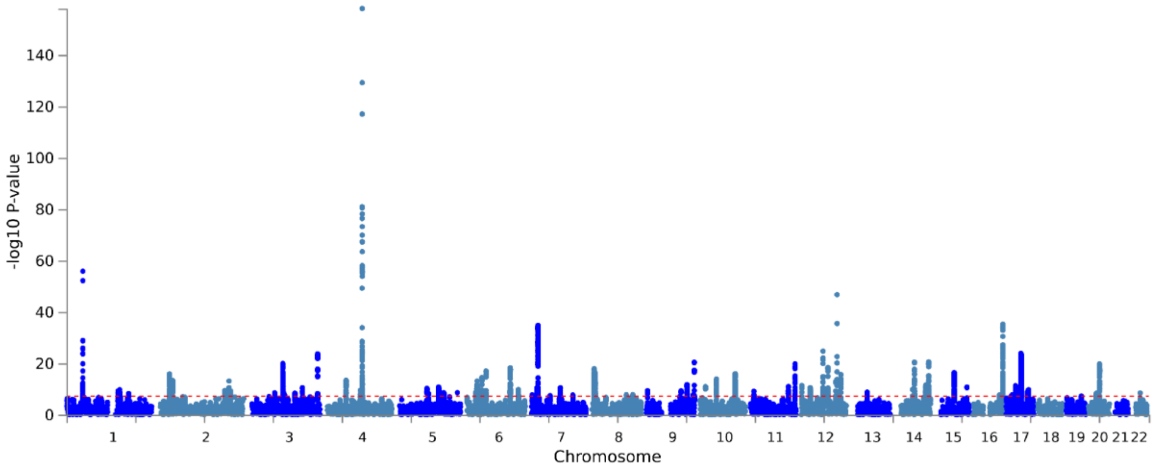


**Supplementary Fig. S16 | JAGWAS Manhattan plot — Right Amygdala.** Significance threshold and plot format as in Supplementary Fig. S13.

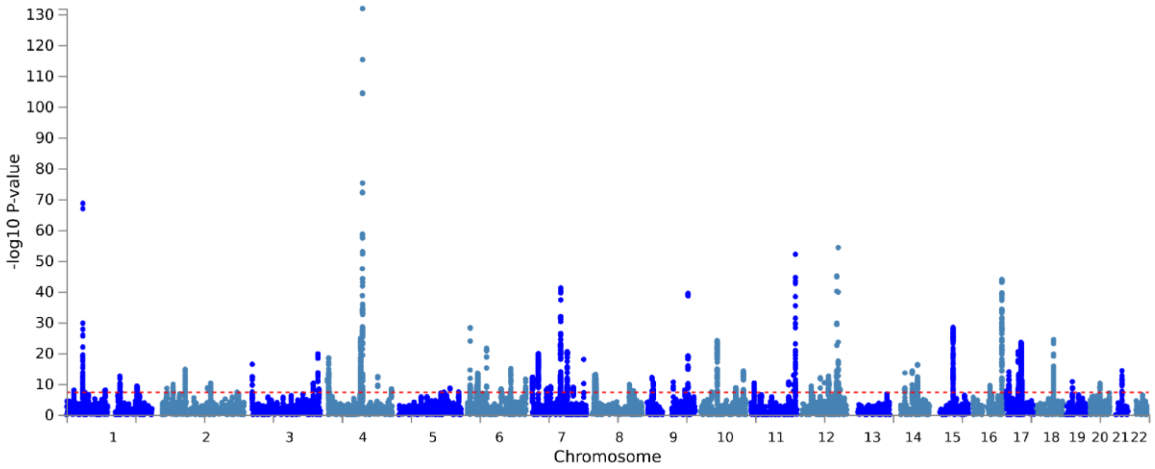


**Supplementary Fig. S17 | JAGWAS Manhattan plot — Brain Stem / 4th Ventricle.** Significance threshold and plot format as in Supplementary Fig. S13.

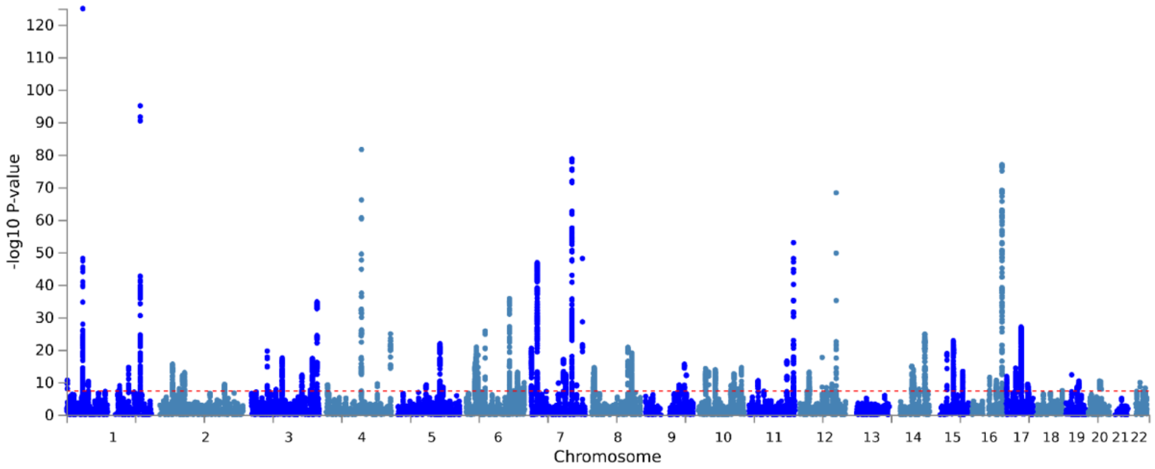


**Supplementary Fig. S18 | JAGWAS Manhattan plot — CSF.** Significance threshold and plot format as in Supplementary Fig. S13.

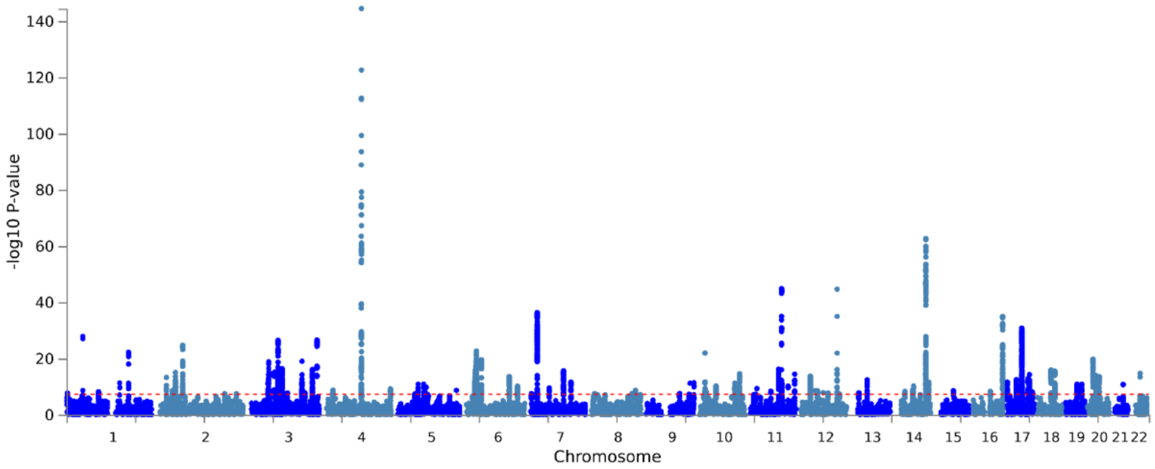


**Supplementary Fig. S19 | JAGWAS Manhattan plot — Left Caudate.** Significance threshold and plot format as in Supplementary Fig. S13.

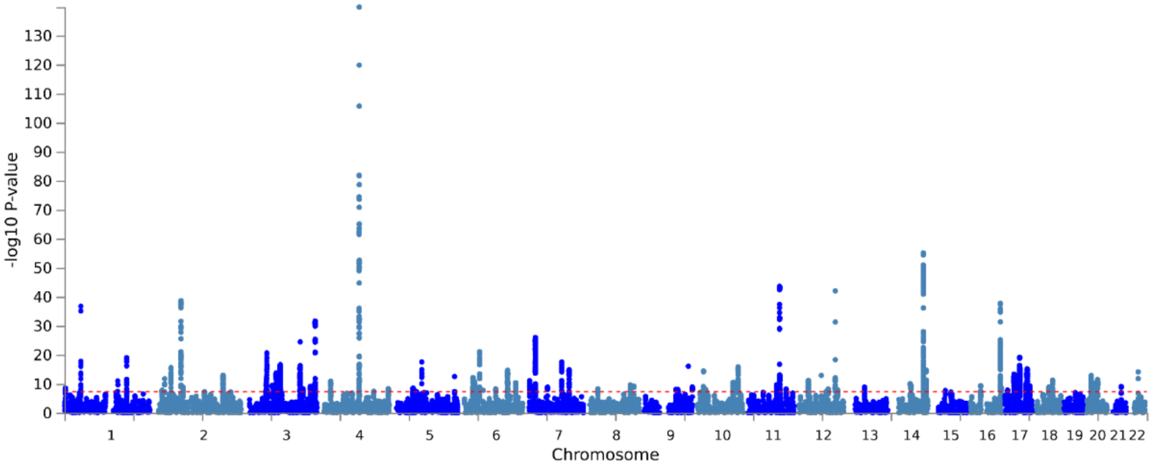


**Supplementary Fig. S20 | JAGWAS Manhattan plot — Right Caudate.** Significance threshold and plot format as in Supplementary Fig. S13.

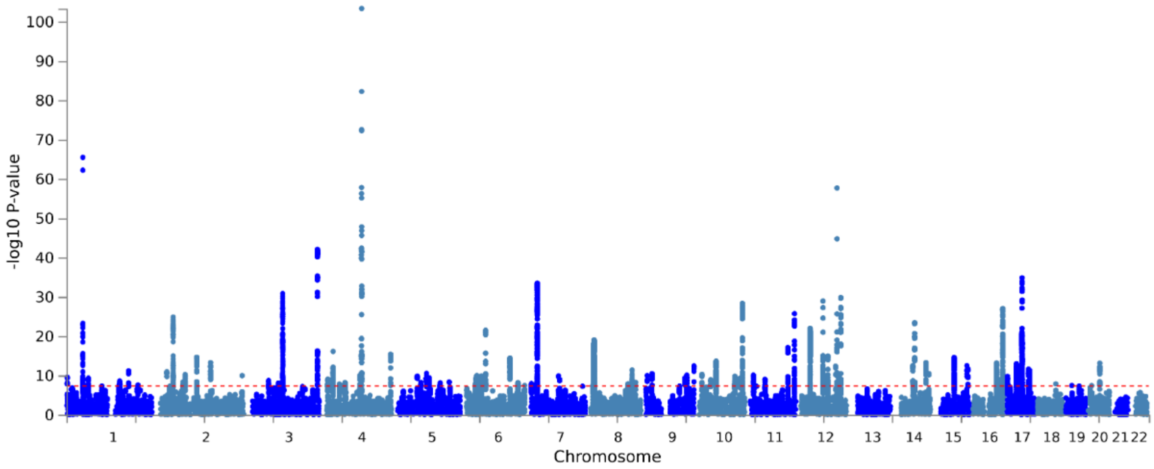


**Supplementary Fig. S21 | JAGWAS Manhattan plot — Left Hippocampus.** Significance threshold and plot format as in Supplementary Fig. S13.

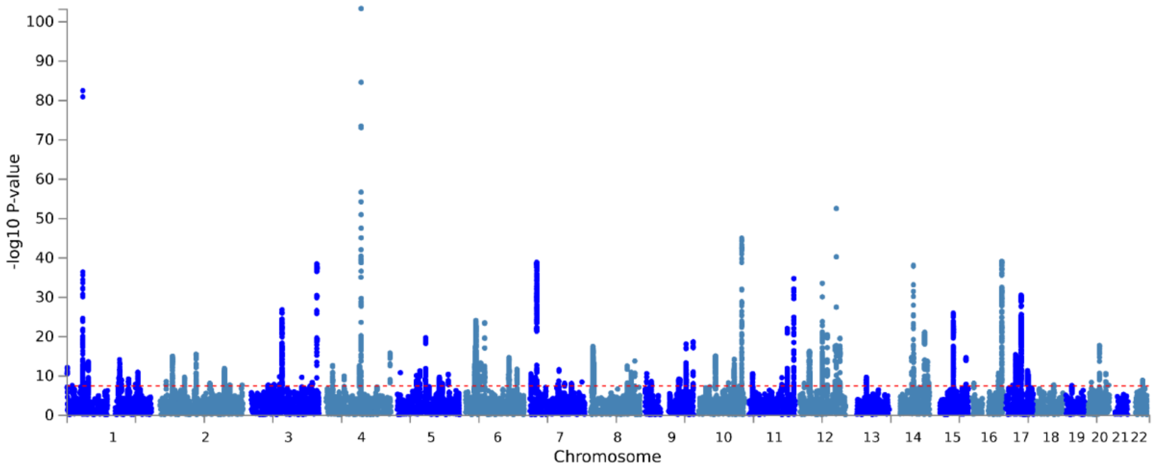


**Supplementary Fig. S22 | JAGWAS Manhattan plot — Right Hippocampus.** Significance threshold and plot format as in Supplementary Fig. S13.

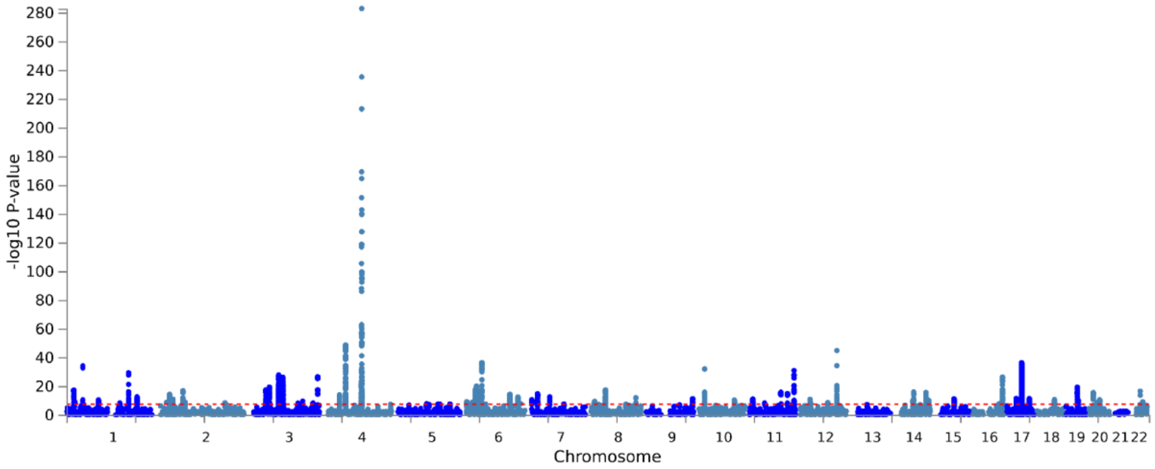


**Supplementary Fig. S23 | JAGWAS Manhattan plot — Left Pallidum.** Significance threshold and plot format as in Supplementary Fig. S13.

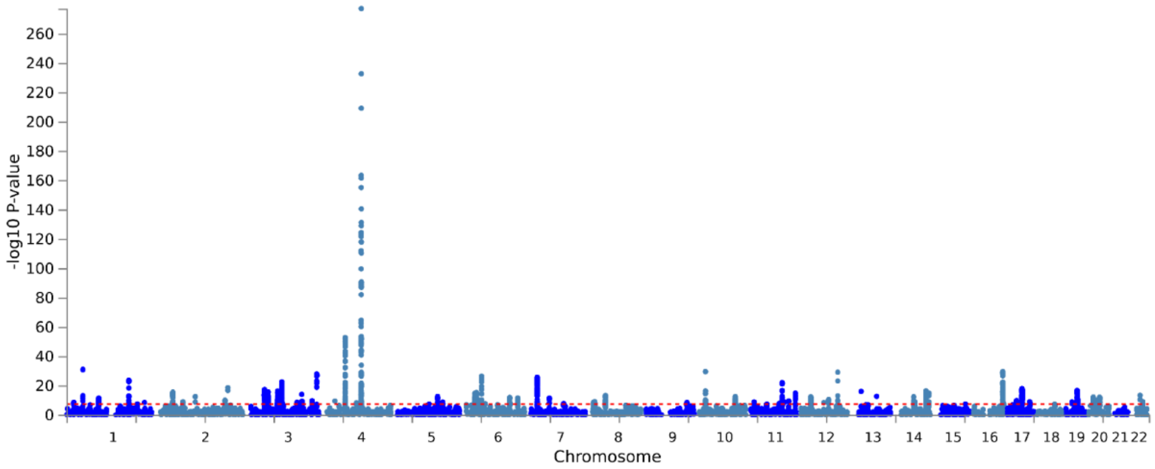


**Supplementary Fig. S24 | JAGWAS Manhattan plot — Right Pallidum.** Significance threshold and plot format as in Supplementary Fig. S13.

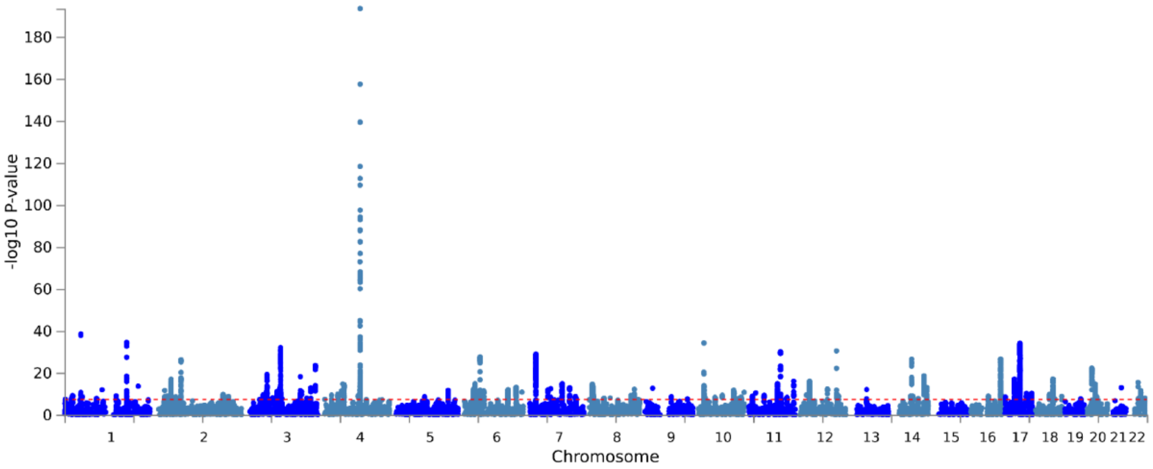


**Supplementary Fig. S25 | JAGWAS Manhattan plot — Left Putamen.** Significance threshold and plot format as in Supplementary Fig. S13.

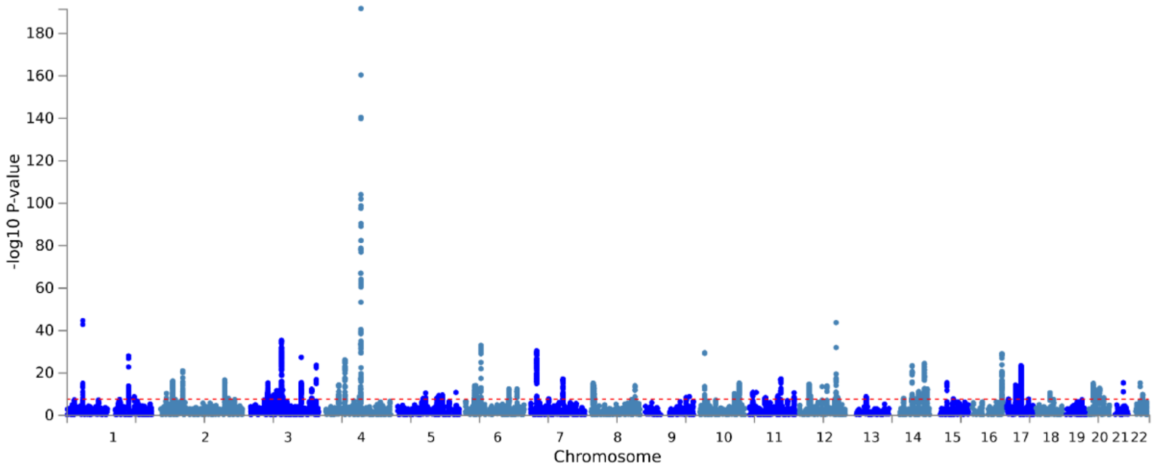


**Supplementary Fig. S26 | JAGWAS Manhattan plot — Right Putamen.** Significance threshold and plot format as in Supplementary Fig. S13.

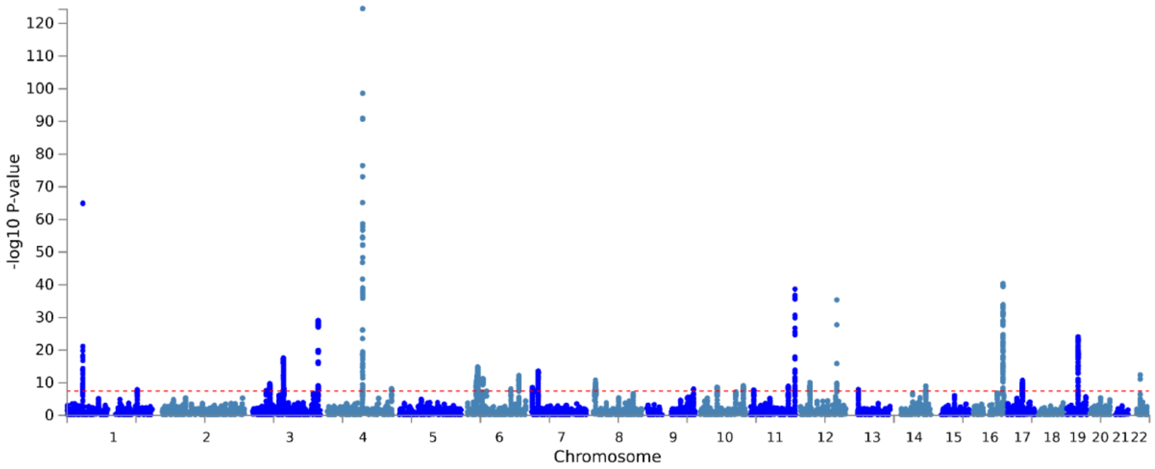


**Supplementary Fig. S27 | JAGWAS Manhattan plot — Left Thalamus-Proper.** Significance threshold and plot format as in Supplementary Fig. S13.

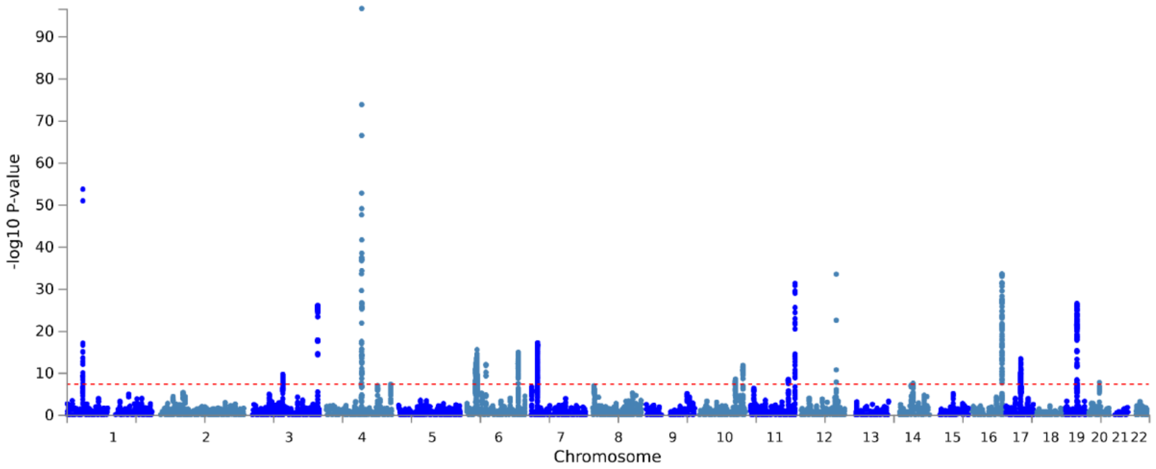


**Supplementary Fig. S28 | JAGWAS Manhattan plot — Right Thalamus-Proper.** Significance threshold and plot format as in Supplementary Fig. S13.

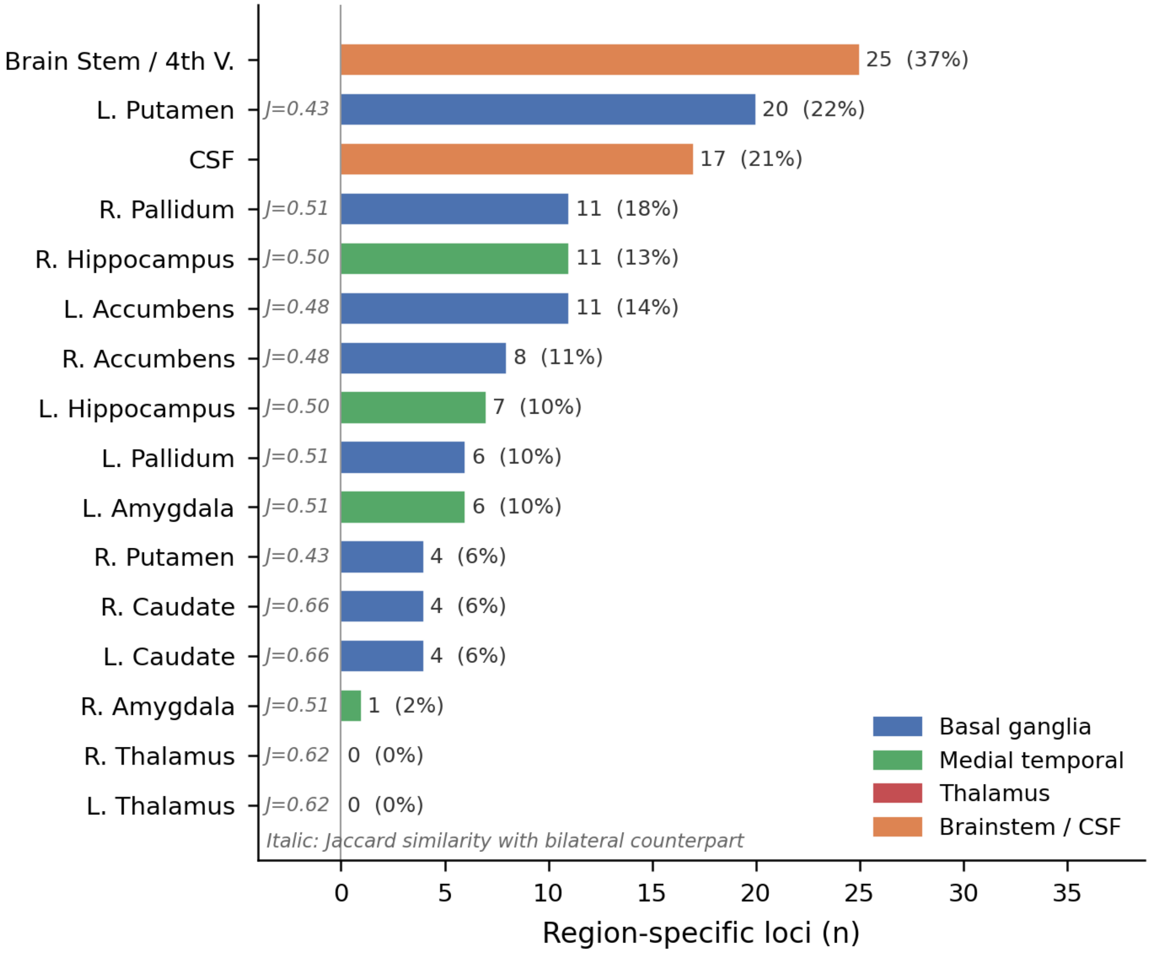


**Supplementary Fig. S29 | Region-specific loci per subcortical region.** Horizontal bars show the number of aggregate loci detected in exactly one region (region-specific; n_regions=1), sorted by count. Bars are coloured by anatomical group. Percentage of each region's total loci that are region-specific is annotated at bar end. Italic values (J=) show Jaccard similarity with the bilateral counterpart. Brain Stem and CSF have no J= label as they have no contralateral homologue.

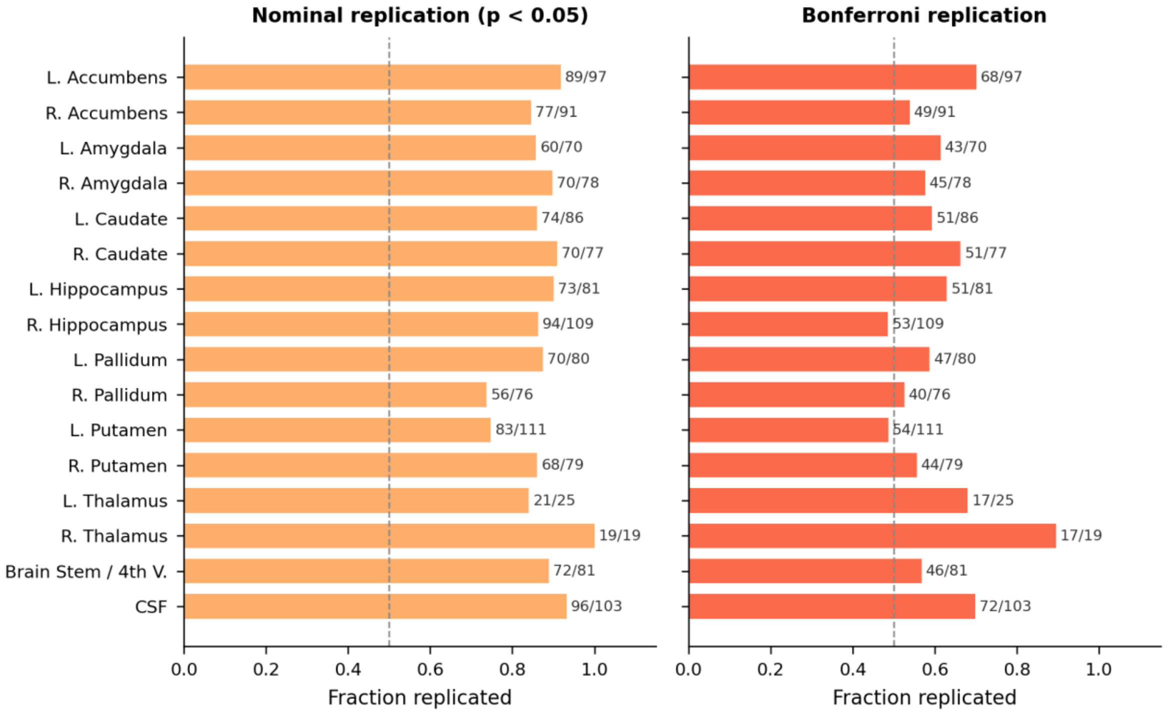


**Supplementary Fig. S30 | Per-region JAGWAS locus replication rates.** Horizontal bars show the proportion of FUMA lead SNPs that replicate at nominal ($p<0.05$, left panel) and Bonferroni ($p<0.05$/N_lead_SNPs, right panel) thresholds in the independent replication cohort ($N=12,359$) for each of the 16 analyzed regions. Absolute counts (replicated/total) are annotated at bar ends. Regions are ordered by descending nominal replication rate. This panel summarises replication at the per-region level (16 regions, two thresholds); the per-lead-SNP discovery-vs-replication concordance is shown separately in Fig. 4B as a scatter of $-\log_{10}(p)$ values for the 1,259 of 1,263 region-level FUMA lead-SNP rows present in both datasets.

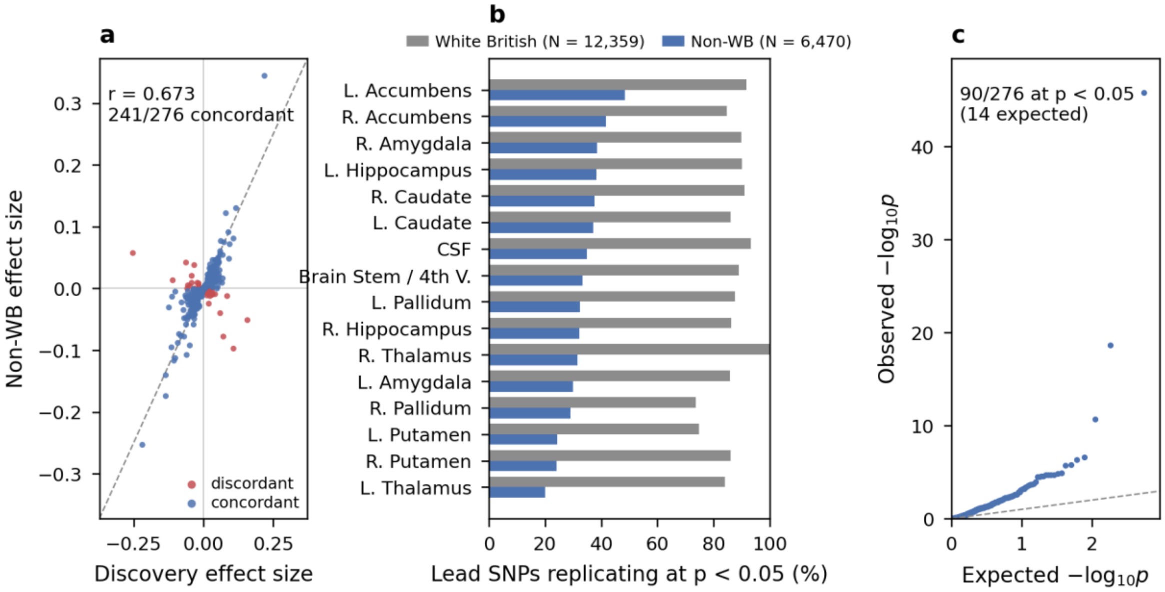


Supplementary Fig. S31 | Generalisation of the 276 JAGWAS aggregate loci to a genetically heterogeneous UK Biobank cohort ($N = 6,470$). a, Discovery versus replication effect size at each of the 276 aggregate loci, evaluated on the BRE dimension with the smallest discovery p-value; points coloured by whether the effect sign is concordant with discovery (Pearson $r = +0.673$; 241/276 concordant). b, Per-region percentage of region-level lead SNPs replicating at nominal significance ($p < 0.05$), shown for the genetically heterogeneous cohort ($N = 6,470$) and the White British replication cohort ($N = 12,359$). c, Quantile–quantile plot of JAGWAS joint-test replication p-values at the 276 discovery lead SNPs against the uniform null. AL, aggregate locus; BRE, brain-region embedding.

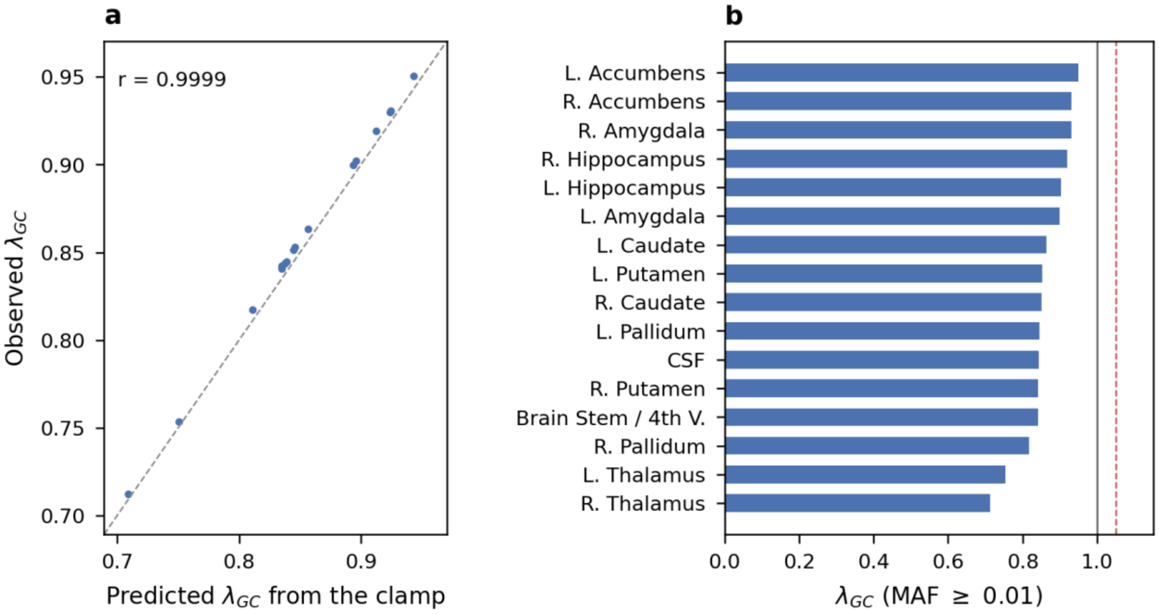


**Supplementary Fig. S32 | Calibration of the JAGWAS joint statistic in the genetically heterogeneous cohort.** a, Observed genomic inflation factor ($\lambda\_GC$) for each of the 16 regions against the value predicted from that region's $128 \times 128$ BRE correlation matrix and its eigenvalue clamp alone, without genome-wide data (Pearson $r = 0.9999$); dashed line is the identity. b, Observed $\lambda\_GC$ by region at minor allele frequency $\geq 0.01$, with reference lines at $\lambda\_GC = 1.00$ and the conventional 1.05 threshold. BRE, brain-region embedding; $\lambda\_GC$, genomic inflation factor.

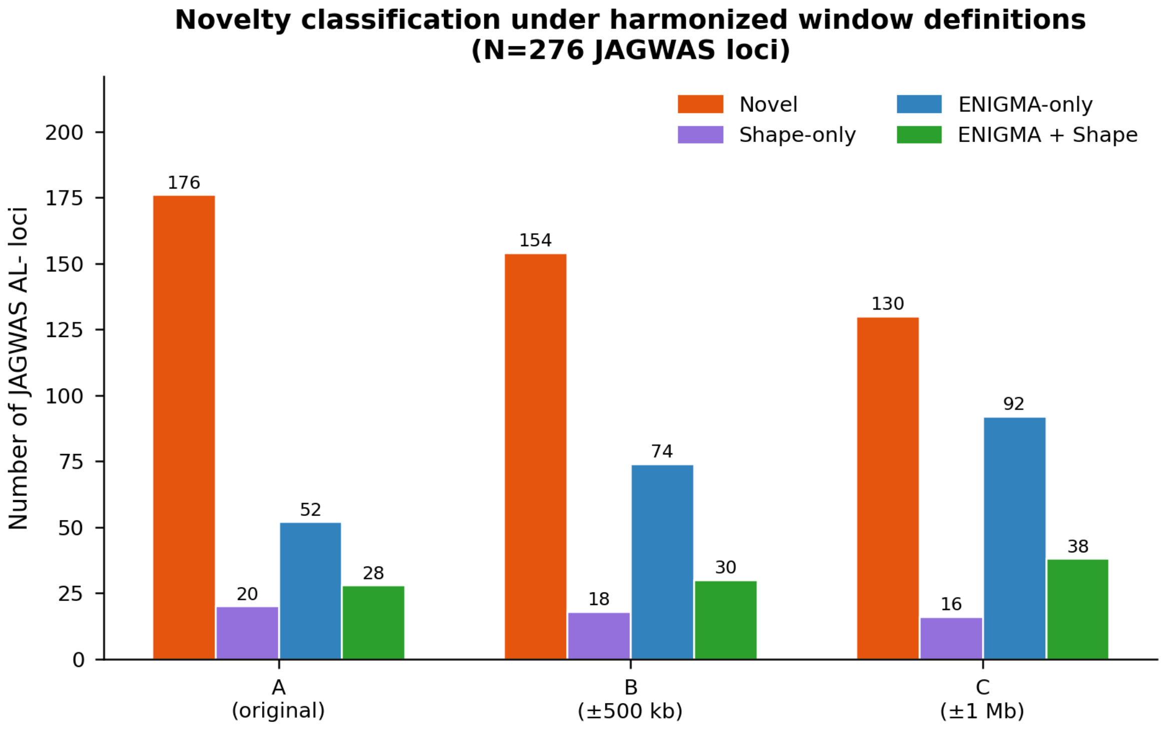


**Supplementary Fig. S33 | Novelty rate under harmonized window definitions for the three-way comparison of 276 JAGWAS aggregate loci against ENIGMA volume (García-Marín 2024) and Zhao shape GWAS (Zhao 2022).** Three merging conditions are shown side-by-side: (A) Original — ENIGMA loci defined by LD-expanded FUMA windows and Zhao shape loci extended by ±500 kb around each lead SNP (176 novel, 63.8%); (B) Harmonized ±500 kb — uniform ±500 kb windows applied to both prior GWAS simultaneously (154 novel, 55.8%); (C) Harmonized ±1 Mb — uniform ±1 Mb windows (130 novel, 47.1%). Each stacked bar partitions the 276 JAGWAS aggregate loci into four three-way classes: Novel (absent from both prior GWAS), ENIGMA-only, Shape-only, and shared with both.

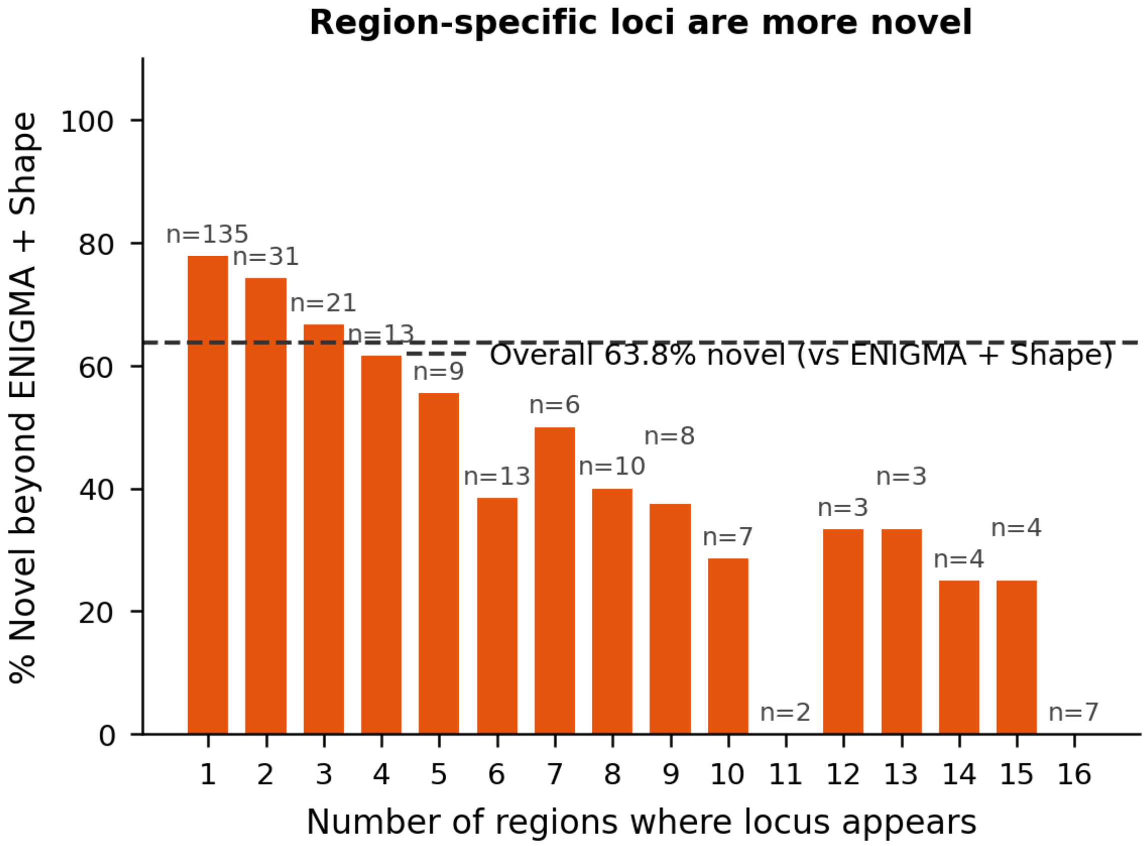


**Supplementary Fig. S34 | Novelty rate by locus sharing breadth.** Percentage of loci classified as novel beyond both ENIGMA 2024 volume GWAS and shape GWAS (three-way novelty) as a function of how many of the 16 analyzed regions contributed to each aggregate locus (x-axis: number of regions, 1–16). Bar heights show three-way novelty rate per group: group 1 (region-specific loci), 77.8% (105 of 135); group 16 (pan-regional loci), 0%. Numbers above bars indicate locus counts per group. Dashed line: overall three-way novelty rate (63.8%).

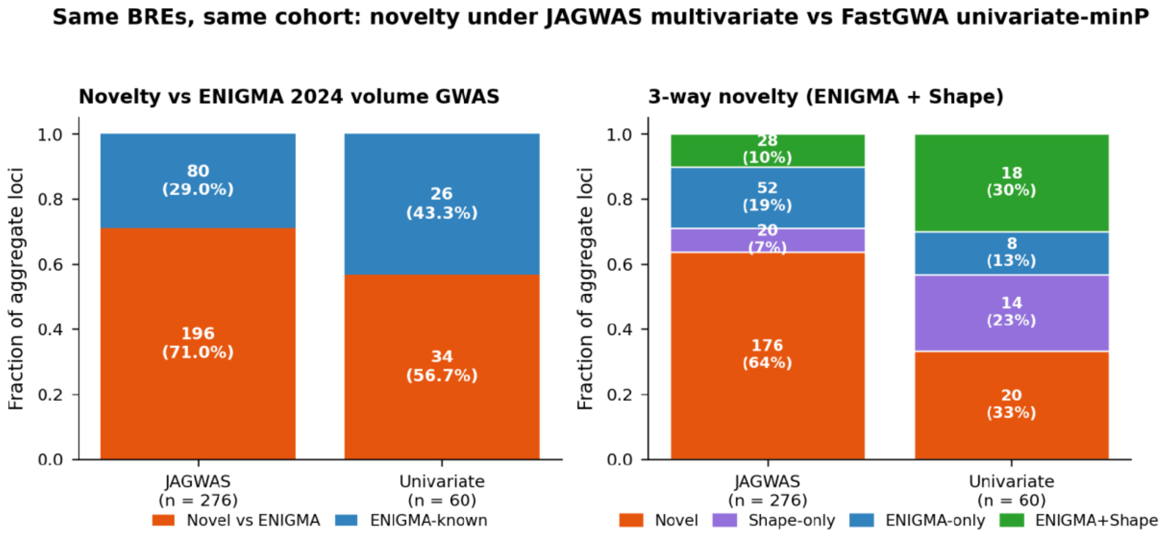


**Supplementary Fig. S35 | BRE substrate vs JAGWAS statistical test: novelty under the same cohort and pipeline. Aggregate-locus novelty from the same 128-dimensional BREs of 16 analyzed regions, the same 22,878-participant UK Biobank discovery cohort, and the same novelty pipeline applied to (a) the 276 JAGWAS multivariate joint-test aggregate loci and (b) the 60 FastGWA-minP univariate aggregate loci. Left panel: two-class novelty against ENIGMA 2024 volume GWAS only; 196/276 (71.0%) novel for JAGWAS, 34/60 (56.7%) for univariate. Right panel: three-way classification against ENIGMA 2024 + Zhao 2022 Shape GWAS; 176/276 (63.8%) novel for JAGWAS, 20/60 (33.3%) for univariate.**

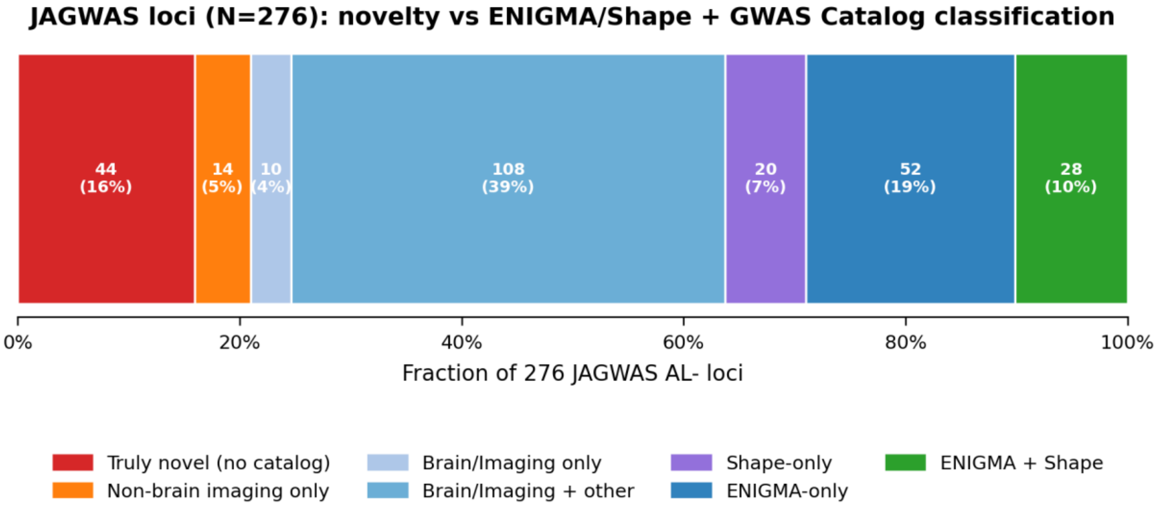


Supplementary Fig. S36 | GWAS Catalog novelty classification of 276 JAGWAS aggregate loci. Bar chart showing the number of loci classified by prior GWAS Catalog precedent: any Catalog association, brain-imaging association only, or no Catalog association. Of the 276 loci, 44 (15.9%) had no association of any kind and 58 (21.0%) no brain-imaging association in the GWAS Catalog release integrated in FUMA v1.5.2 (e0_r2022-11-29); catalog classification was applied to the 176 loci novel versus the two comparator GWAS, the remaining 100 having been excluded by that prior overlap. Classification was based on interval overlap with entries of that Catalog release ($r^2 \geq 0.6$ LD proxies; 1000 Genomes Phase 3 European reference).

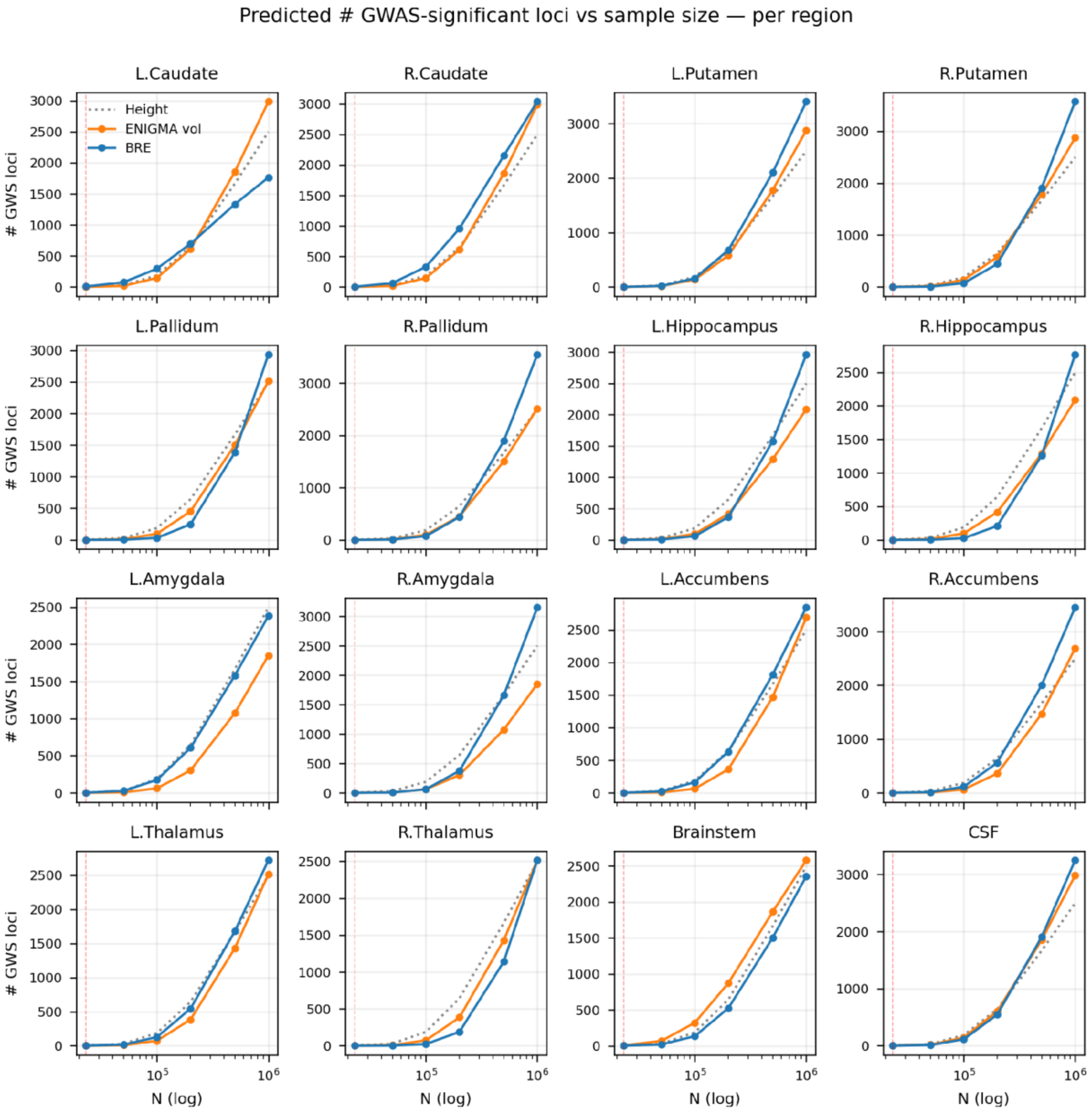


**Supplementary Fig. S37 | GENESIS sample-size projection — predicted number of genome-wide-significant variants as a function of sample size N, per region.** Each of the 16 subplots represents one anatomical region (rows: caudate / putamen / pallidum / hippocampus / amygdala / accumbens / thalamus pairs plus brainstem and CSF) and shows three GENESIS forward-projected curves: BRE (blue, solid + circles) = FastGWA discovery summary statistics for the BRE dimension ranked highest by LDSC $h^2$ in each region (N = 22,878); ENIGMA volume (orange, solid + circles) = matched ENIGMA 2024 subcortical volume summary statistics (CSF paired with ENIGMA intracranial volume as a head-size-related proxy); Height (grey, dotted) = the bundled GENESIS height GWAS reference dataset, repeated across panels as a scale anchor. X-axis: sample size N on a log10 scale from 22,878 to 1,000,000. Y-axis: predicted number of genome-wide-significant variants at $p < 5 \times 10^{-8}$. Red dashed vertical line marks our discovery N = 22,878.

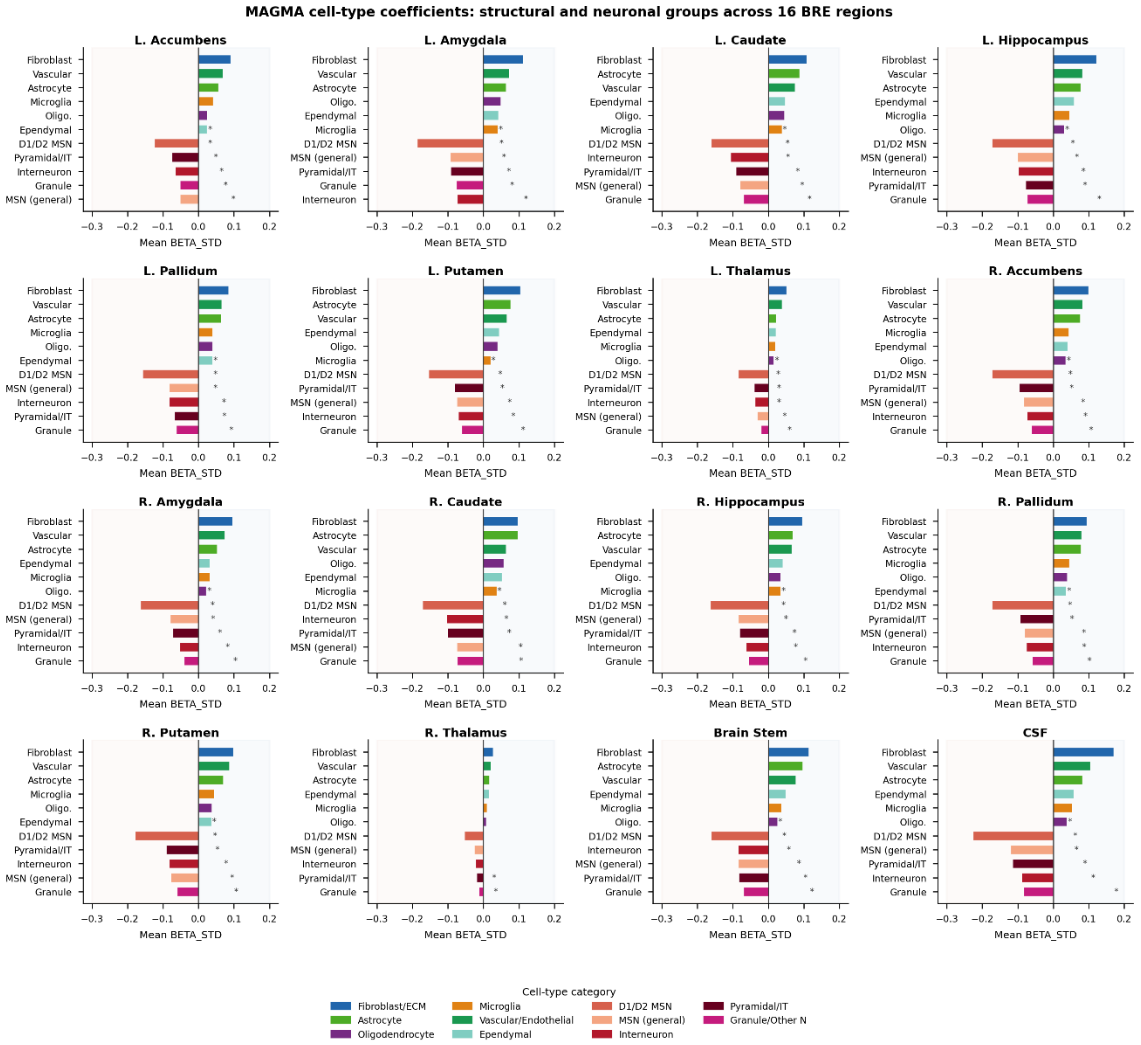


**Supplementary Fig. S38 | Per-region cell-type MAGMA enrichment bars.** For each of the 16 analyzed JAGWAS regions, bar charts show mean MAGMA BETA_STD separately for structural cell-type categories (fibroblasts, astrocytes, oligodendrocytes, microglia, endothelial/vascular, ependymal) and neuronal categories (medium spiny neurons, pyramidal neurons, interneurons, granule cells), averaged across that region's 42 to 44 scRNA-seq datasets. The structural-group mean BETA_STD is positive and the neuronal-group mean negative in all 16 regions; these group summaries are descriptive because the contributing cell-type × dataset estimates are not statistically independent. Asterisks mark structural categories containing at least one FDR-significant cell type in the corresponding regional analysis; they do not denote a group-level significance test.

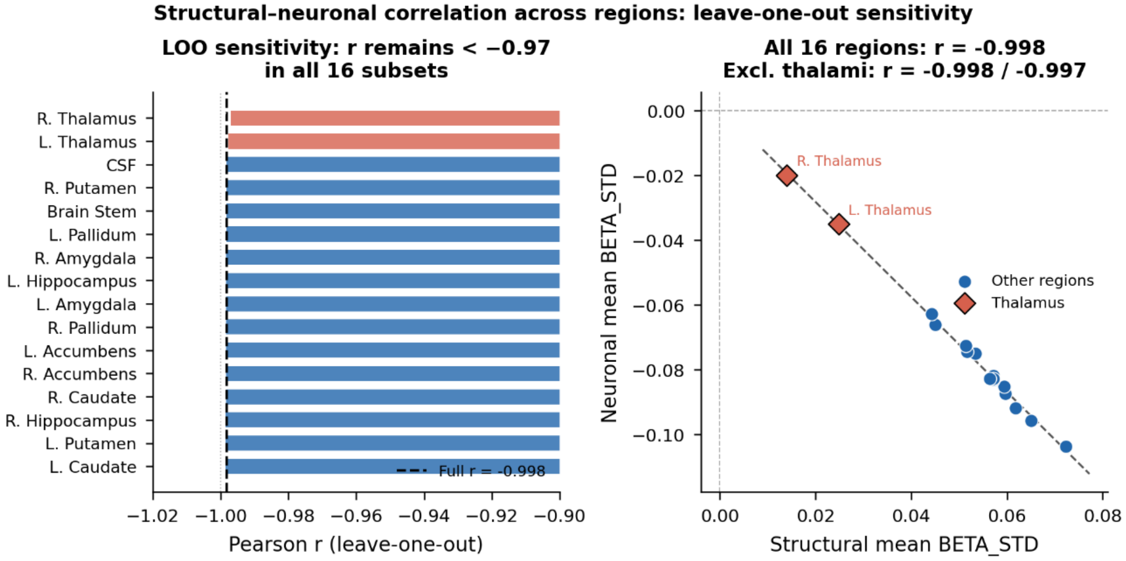


**Supplementary Fig. S39 | Leave-one-out (LOO) sensitivity analysis of the structural × neuronal MAGMA cell-type enrichment correlation across the 16 analyzed regions.** For each region, the Pearson correlation between mean structural BETA_STD and mean neuronal BETA_STD was re-computed on the remaining 15-region subset with that region excluded (see "MAGMA cell-type enrichment", Methods). The x-axis lists the excluded region; the y-axis is the LOO Pearson r on the 15-region subset. All 16 LOO values fall within a tight band ($|r| > 0.996$; range −0.9987 to −0.9969), and the R.Thalamus-excluded subset produces the smallest $|r|$ (0.9969). This leave-one-out analysis is descriptive; no inferential p-value is assigned to these correlated summaries.

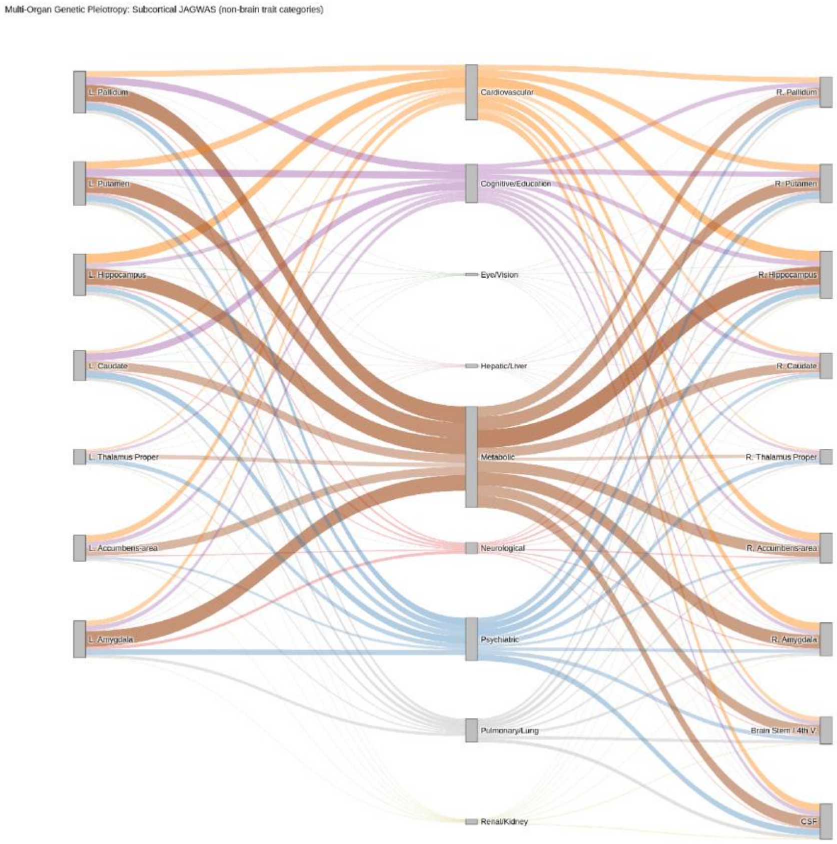


**Supplementary Fig. S40 | Cross-organ pleiotropy Sankey for 276 JAGWAS aggregate loci and non-brain traits.** Non-brain trait categories: cardiovascular, cognitive/educational, eye/vision, hepatic/liver, metabolic, neurological, psychiatric, pulmonary, renal/kidney (brain and neuroimaging traits excluded, as are traits mapping to none of these categories). Loci are linked to each category via overlap with the GWAS Catalog release integrated in FUMA v1.5.2 (e0_r2022-11-29) at $r^2 \geq 0.6$ with IndSigSNPs, $p < 9 \times 10^{-6}$. Left axis: originating BRE region (with left-hemisphere and midline anchors ordered top-to-bottom); right axis: non-brain trait category; flow thickness indicates the number of cross-trait GWAS Catalog associations.

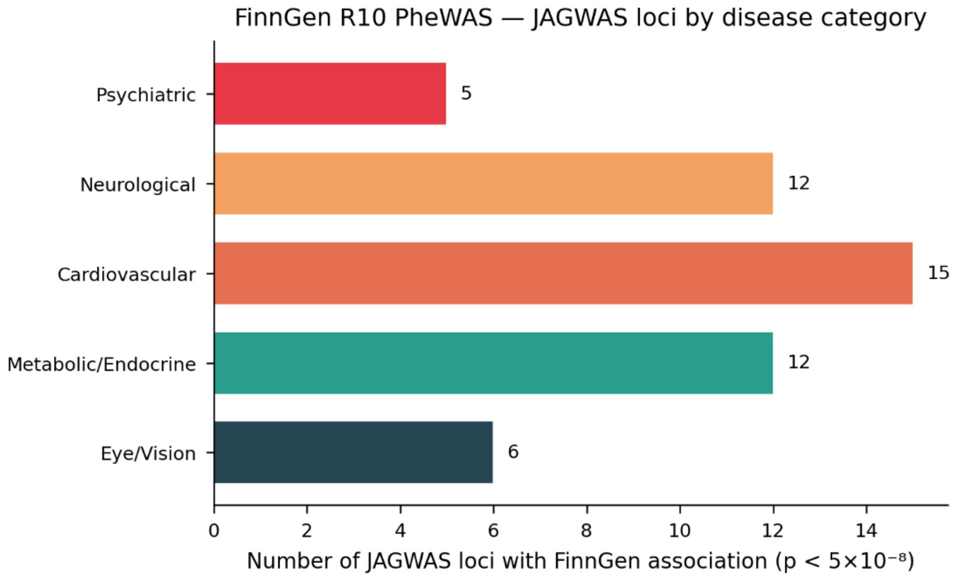


**Supplementary Fig. S41 | FinnGen R10 phenome-wide association study (PheWAS) of 276 JAGWAS aggregate loci.** Horizontal bar chart showing the number of unique aggregate loci with at least one FinnGen R10 disease association ($p < 5×10^{-8}$) per disease category. Categories were derived from FinnGen R10 endpoint classifications; drug-purchase and quantitative-measurement categories were excluded, although three drug-purchase or reimbursement endpoints classified under included categories remained. A total of 745 disease endpoints across five categories were queried (Psychiatric 123, Neurological 164, Cardiovascular 122, Metabolic/Endocrine 149, Eye/Vision 187). Lead variants were matched to FinnGen by exact rsID. Cardiovascular disease constitutes the largest category by number of associated loci ($n = 15$ loci, 33 endpoints, 69 hits).

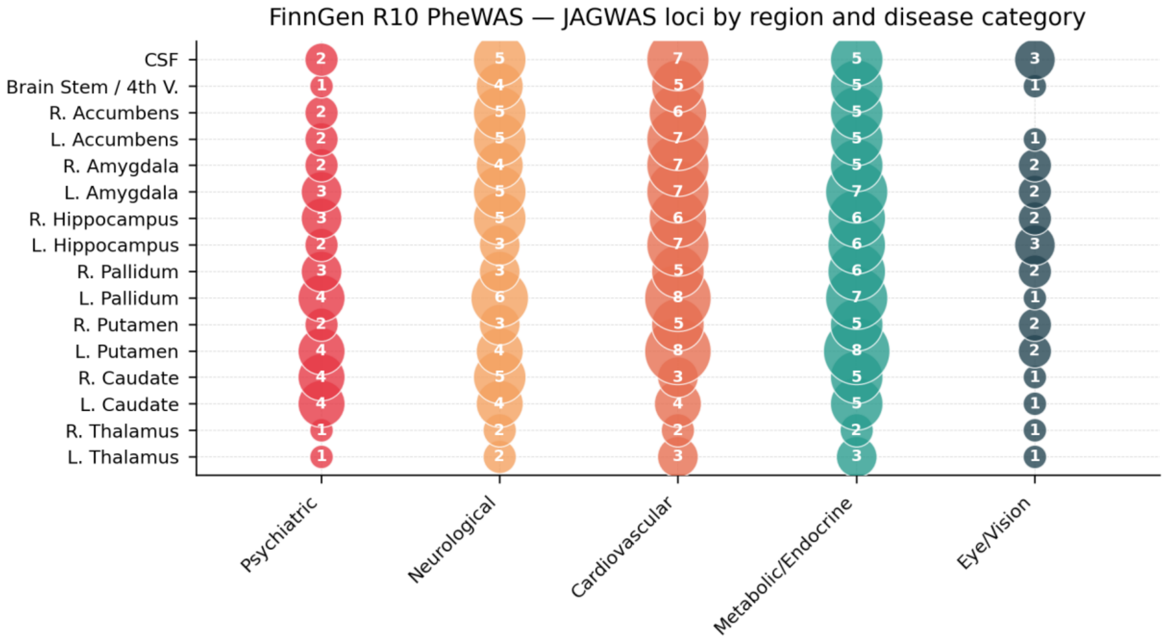


**Supplementary Fig. S42 | Bubble plot of FinnGen R10 PheWAS associations stratified by BRE region and disease category.** Each bubble represents one region–category combination; bubble area is proportional to the number of FinnGen hits ($p < 5 \times 10^{-8}$) for loci in that region and category. Per-region cardiovascular hit counts: L. Putamen 32, L. Hippocampus 25, R. Hippocampus 23, L. Accumbens 21, L. Amygdala 19, L. Pallidum 19; BrainStem 5 loci / 9 hits.

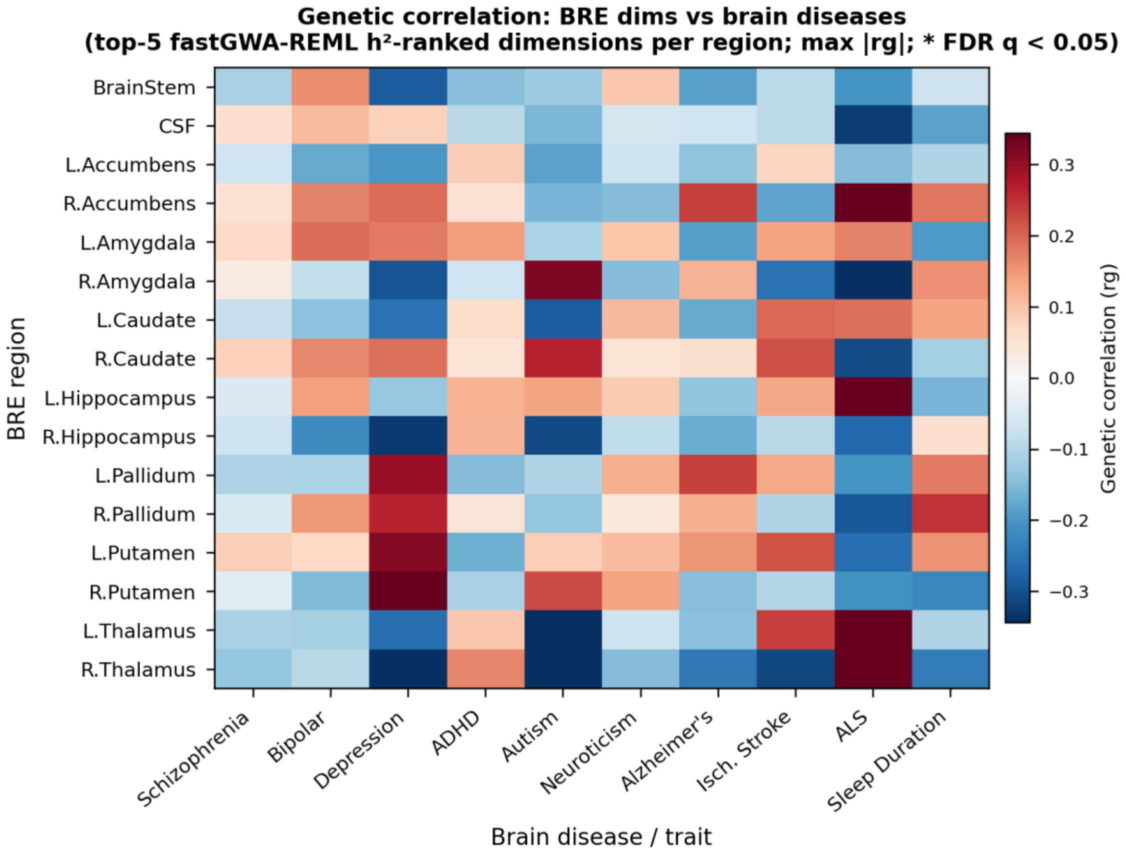


**Supplementary Fig. S43 | Genetic correlation between the brain-region embeddings and ten major brain disorders.** Heatmap of 16 BRE regions x 10 disorders (ADHD, ALS, ASD, Alzheimer's disease, MDD, neuroticism, bipolar disorder, schizophrenia,sleep duration, ischaemic stroke). Each cell is the maximum |rg| over the five BRE dimensions ranked highest by fastGWA-REML $h^2$ in that region, retaining the sign of the selected pair; * marks FDR $q < 0.05$. Colour scale: blue = positive rg, red = negative rg. Of 800 planned dimension-level pairs, 797 yielded valid estimates; the three failures were R.Thalamus dimension 30 with Alzheimer's disease, bipolar disorder, and MDD. None of the 797 valid estimates reached FDR significance (min $q = 0.319$). Per-pair values are in Supplementary Table S28.

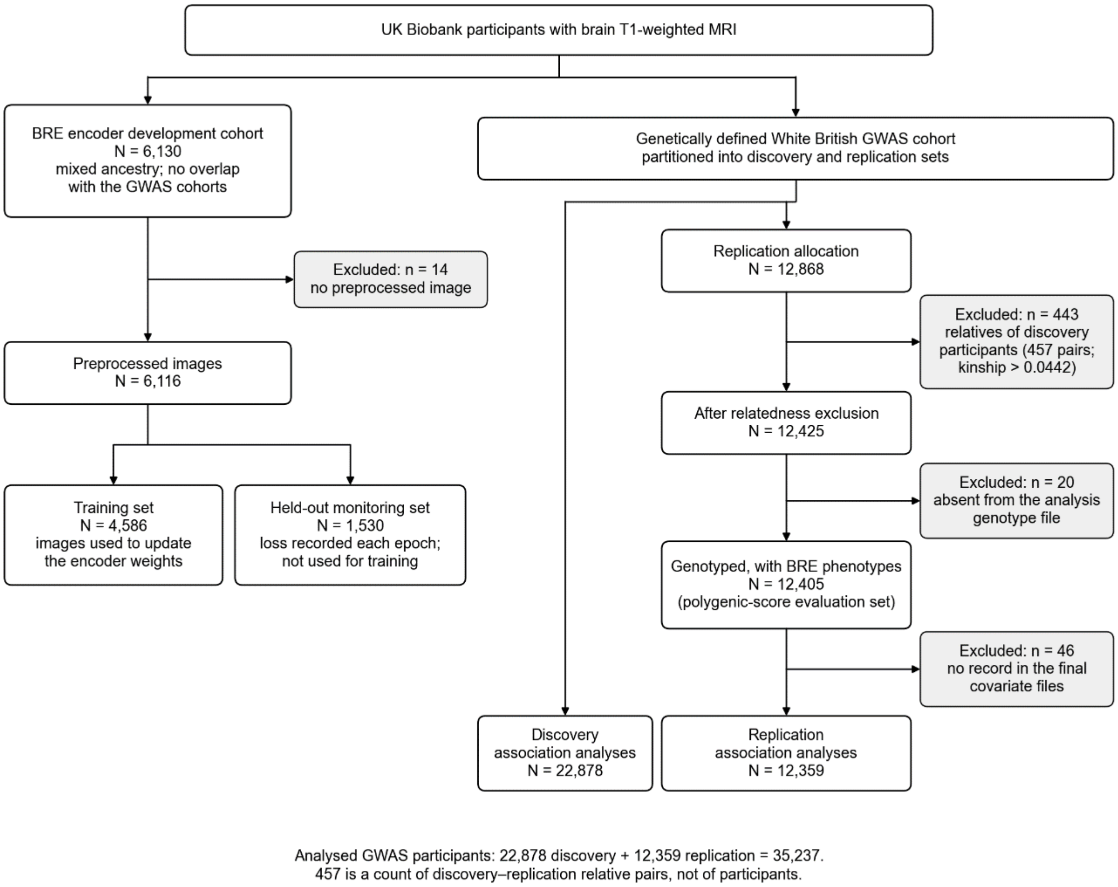


Supplementary Fig. S44 | UK Biobank participant flow for brain region embedding encoder development and GWAS analysis. Of the 6,130 participants allocated to brain region embedding (BRE) encoder development, 14 had no preprocessed image; 4,586 contributed training images and 1,530 formed a held-out monitoring partition. This cohort did not overlap the GWAS cohorts. Of the 12,868 participants allocated to replication, 443 distinct participants involved in 457 discovery–replication relative pairs (kinship coefficient $> 0.0442$) were excluded, 20 were absent from the imputed-genotype file used for analysis, and 46 had no record in the final covariate files, leaving 12,359 participants for replication association analysis. The 12,405 genotyped replication participants with BRE phenotypes were eligible for polygenic-score evaluation. The analyzed GWAS cohorts comprised 22,878 discovery and 12,359 replication participants (35,237 in total). The number 457 refers to relative pairs, not participants.

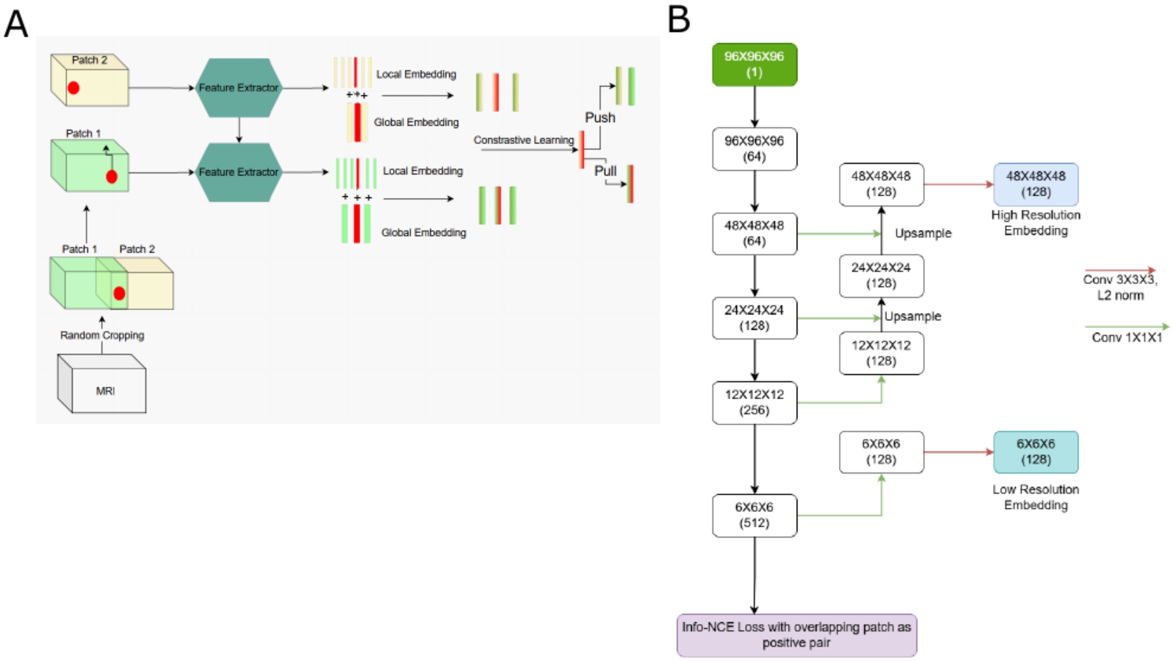


**Supplementary Fig. S45 | Model architecture and contrastive learning objective.** Overview of the BRAVE encoder: a 3D Feature Pyramid Network (FPN) with a modified 3D ResNet-18 backbone. The model accepts volumetric 96×96×96 patches and extracts multi-scale feature maps through a top-down FPN pathway. Fine-scale (48×48×48) and coarse-scale (6×6×6) voxel embeddings are each 128-dimensional. The contrastive training objective enforces similarity between embeddings of anatomically corresponding voxels sampled from overlapping patches of the same scan (positive pairs) and dissimilarity to non-overlapping regions (negative pairs), applied independently at voxel and instance levels via the InfoNCE loss.

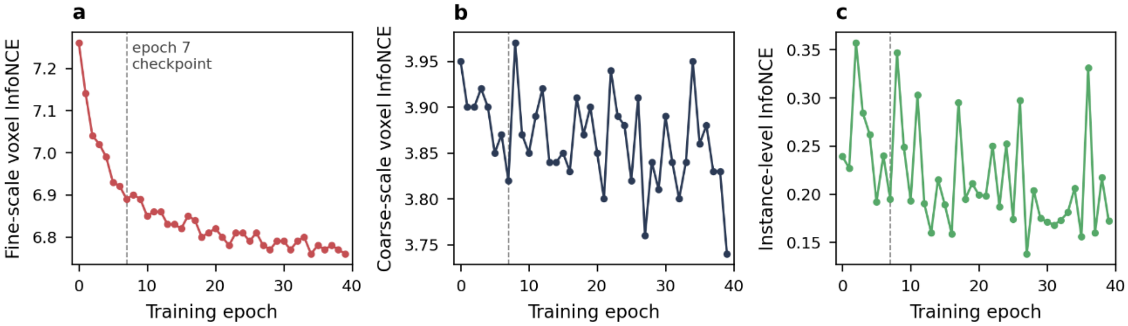


**Supplementary Fig. S46 | Brain region embedding encoder training-loss trajectory.** Per-epoch training loss for the primary BRAVE encoder across its 40-epoch run: (left) fine-scale voxel-level InfoNCE, (centre) coarse-scale voxel-level InfoNCE, and (right) instance-level InfoNCE. Each point is the end-of-epoch loss from the primary training log. The dashed grey vertical line marks zero-based epoch 7, the checkpoint used for all downstream brain-region-embedding extraction.

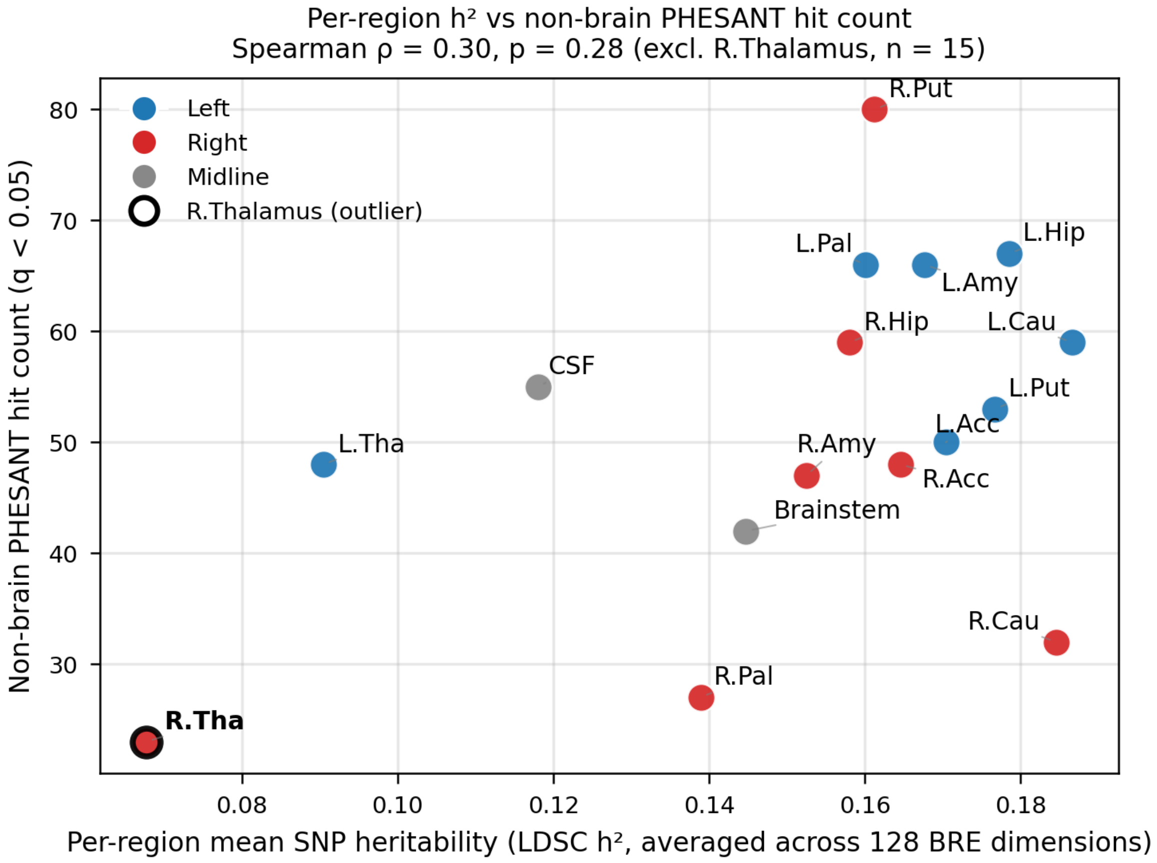


**Supplementary Fig. S47 | Per-region mean SNP heritability vs non-brain PHESANT hit count.** Each point represents one of the 16 brain regions; x-axis is the per-region mean LDSC SNP heritability ($h^2$) averaged over the available non-negative LDSC estimates for that region; y-axis is the count of non-brain UK Biobank fields reaching BH-FDR significance ($q < 0.05$) in the per-region PHESANT scan, which tested 1,249 of 4,807 candidate UK Biobank fields per region (aggregate_per_region.csv, n_sig_nonbrain column). Point colour denotes hemisphere (blue = left, red = right, grey = midline). Right thalamus (R.Tha) is annotated ($h^2 = 0.068$; 23 non-brain fields). Across the remaining 15 regions, the rank correlation between per-region mean $h^2$ and non-brain PHESANT hit count is Spearman $\rho = 0.30$, $p = 0.28$.

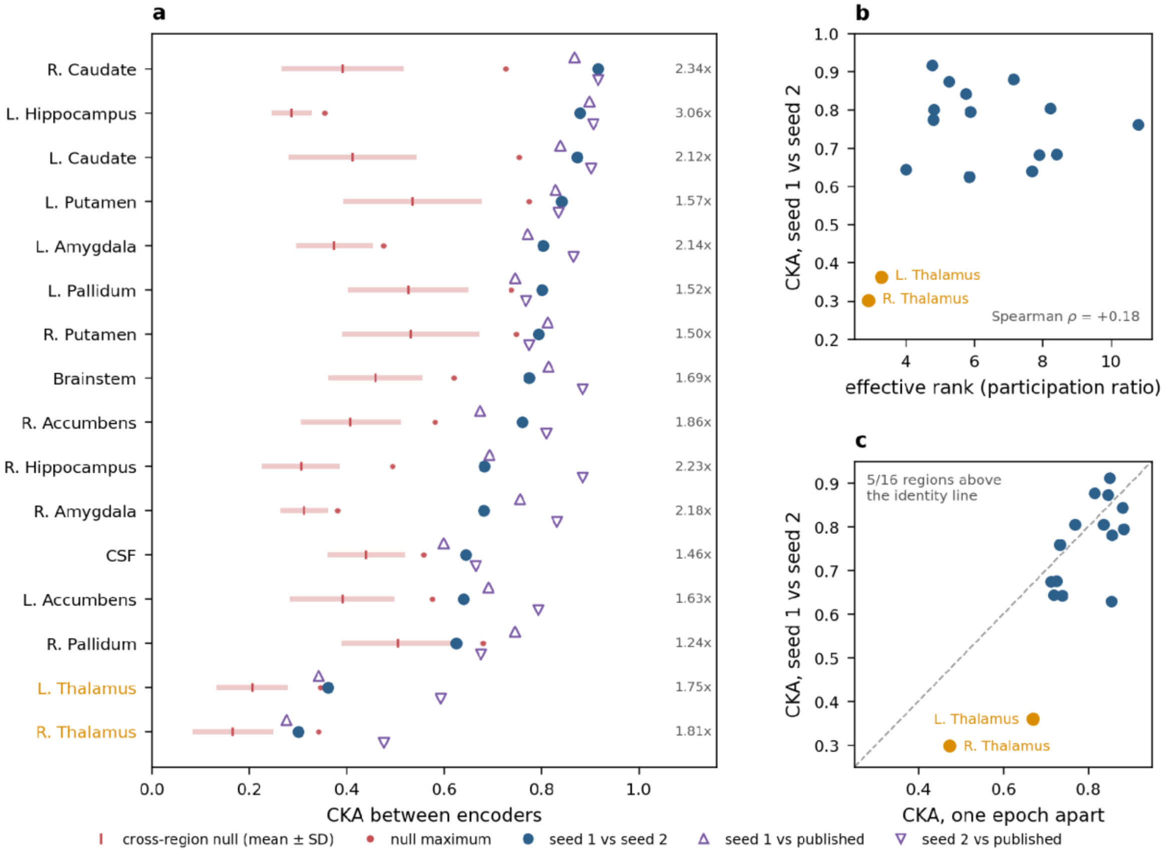


**Supplementary Fig. S48 | Embedding agreement between independently retrained encoders, evaluated against region-specific null distributions.** a, Per-region centered kernel alignment (CKA) for all three pairings shown against that region's own cross-region null. Bootstrap 95% confidence intervals apply only to Retrained 1 versus Retrained 2; the two comparisons with the primary encoder are point estimates. The null is constructed per region rather than pooled because regions differ in how typical their representations are. b, Effective rank of the between-participant covariance, defined as the participation ratio $(\Sigma\lambda)^2/\Sigma\lambda^2$ of the covariance eigenvalues and averaged across Retrained 1 and Retrained 2, plotted against CKA across the 16 regions. c, Seed-to-seed CKA against the CKA between representations one training epoch apart within a single run; points above the identity line are regions where two differently seeded encoders agree more closely than one encoder agrees with itself an epoch earlier. The epoch-to-epoch comparison uses $N = 6,000$ participants. CKA; centered kernel alignment.

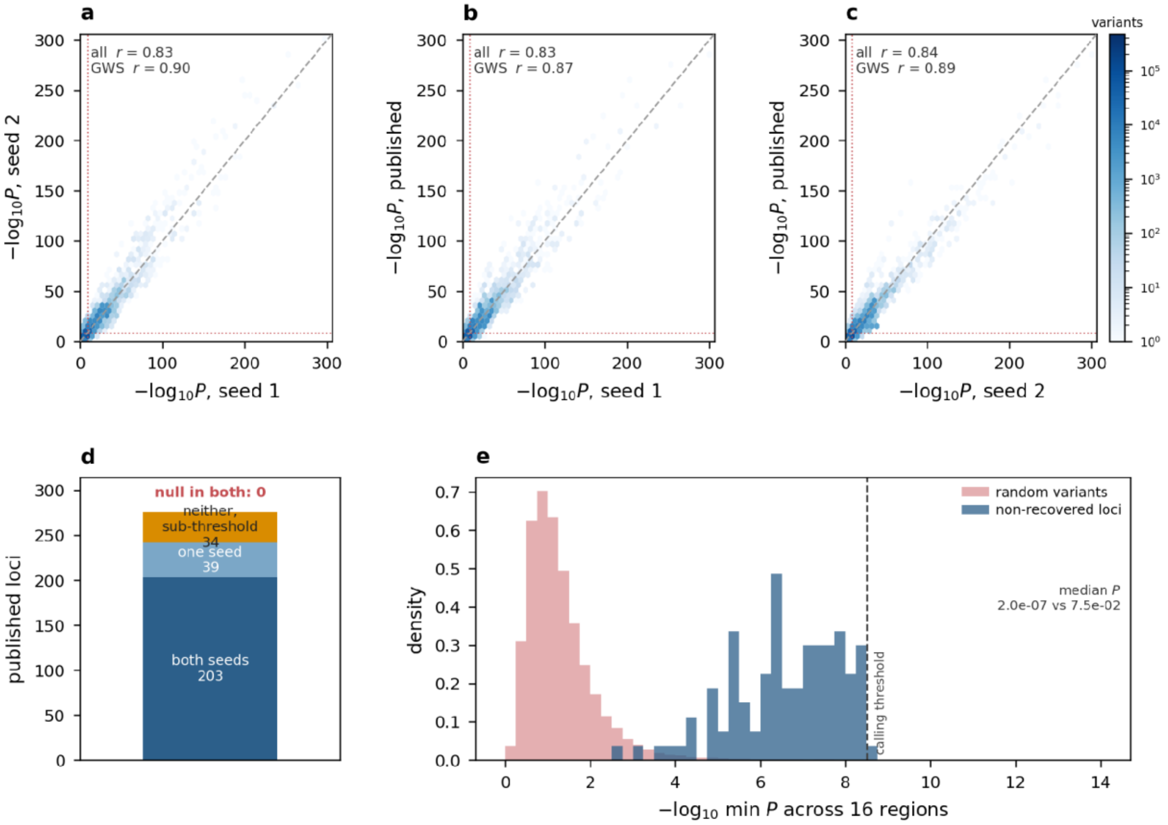


**Supplementary Fig. S49 | Stability of association statistics and of locus recovery under encoder retraining.** a–c, Hexbin density of $-\log_{10}(p)$ for all three pairings: the two retrained encoders against each other, and each against the primary encoder. Correlations are computed by streaming over the 8,121,163 variants shared by all three runs, not from the plotted sample, which is enriched for significant variants. d, The 276 reported aggregate loci by recovery tier across the two retrained runs. e, Minimum p attained across the 16 regional tests by the lead variants of loci that were not recovered, in the run that missed them, against the same quantity for a separate draw of 50,000 variants shared by all three runs and evaluated in both retrained runs. A matched random distribution is used rather than a nominal threshold because taking a minimum over 16 correlated tests renders an unadjusted threshold uninformative.

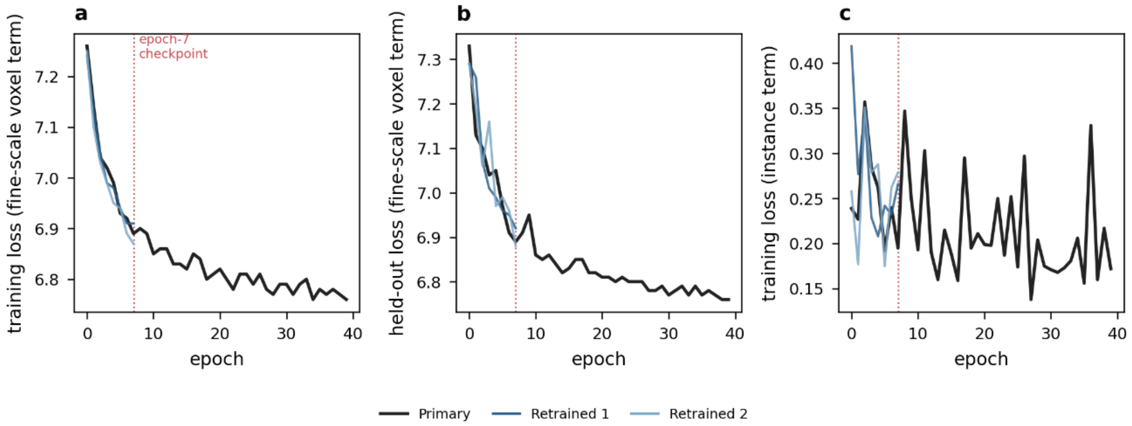


**Supplementary Fig. S50 | Training and held-out loss per epoch for the primary encoder run and the two retrained runs.** Three series are shown: Primary (epochs 0–39), Retrained 1 (epochs 0–7), and Retrained 2 (epochs 0–7). a, Training loss for the fine-scale voxel term; b, held-out loss for the fine-scale voxel term; c, training loss for the instance term. The coarse-scale term is not shown. The dotted red vertical line marks zero-based epoch 7 ("epoch-7 checkpoint") in all three panels. No restart occurred in any of the three plotted logs.

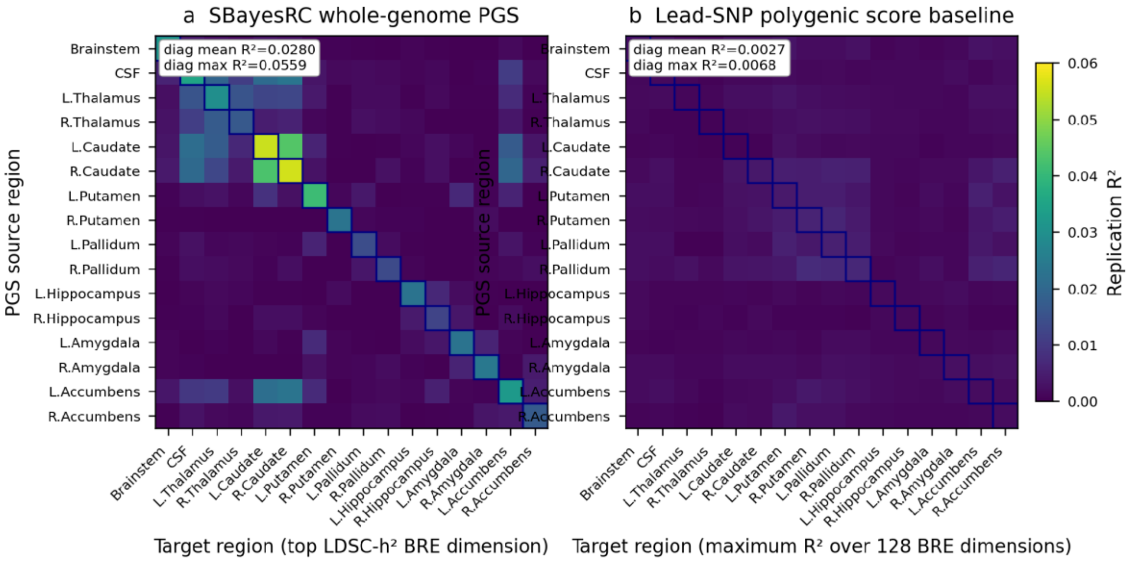


Supplementary Fig. S51 | Side-by-side comparison of SBayesRC whole-genome polygenic score against a lead-SNP polygenic score baseline across the 16 analyzed regions. Both panels show a $16 \times 16$ cross-region replication-cohort $R^2$ matrix on a matched colorbar (0–0.06); rows are PGS source regions and columns are target regions, with diagonal cells (navy outline) denoting same-region prediction. In panel a, each target region is represented by its BRE dimension ranked highest by LDSC $h^2$. In panel b, each source × target cell is the maximum $R^2$ across all 128 BRE dimensions of the target region, selected post hoc in the replication cohort. (a) SBayesRC whole-genome PGS from HapMap3 imputed SNPs with baselineLD v2.2 functional annotations. (b) Lead-SNP polygenic score baseline (see "Polygenic score validation", Methods): each region's PGS is built from that region's JAGWAS FUMA IndSigSNPs weighted by the discovery BETA from whichever BRE dimension gave that SNP its smallest univariate p across 128 dimensions and scored on the replication cohort BGEN via PLINK2 --score. For panel a, N = 12,396–12,404 per target region; panel b uses N = 12,405.

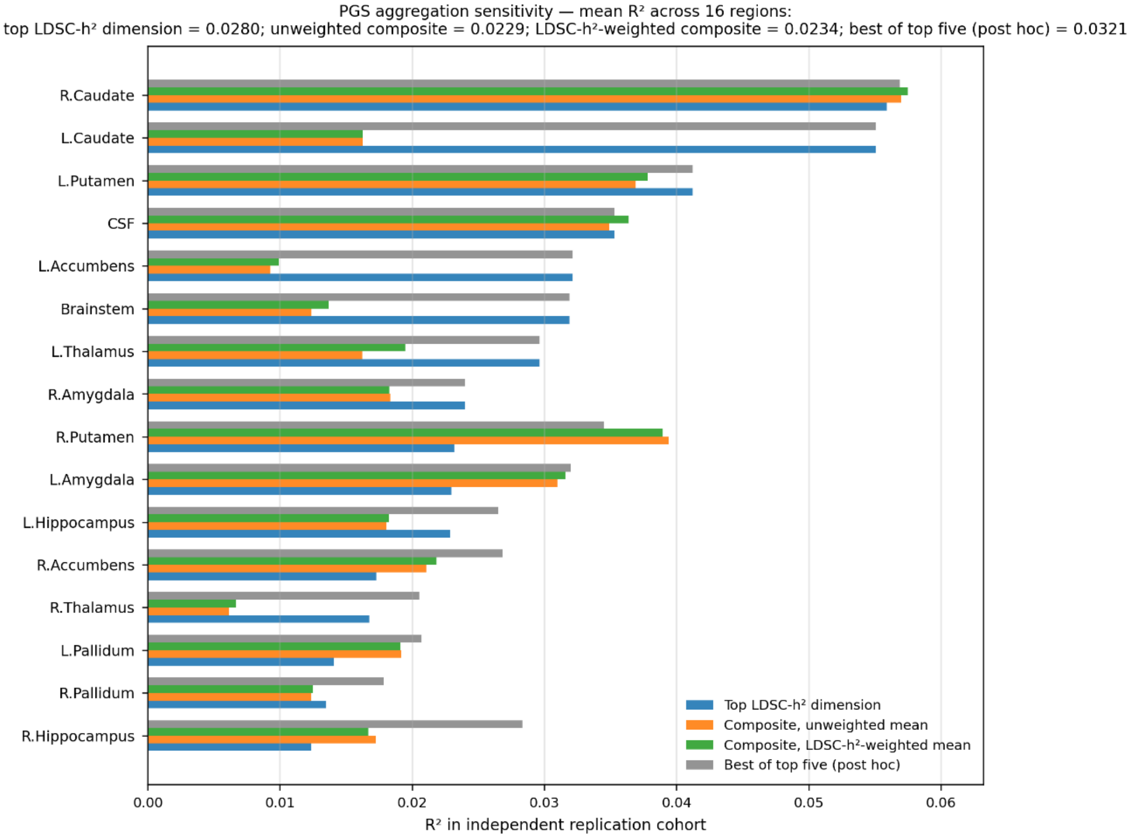


**Supplementary Fig. S52 | SBayesRC PGS aggregation sensitivity — comparison of four polygenic-score variants per region in the independent replication cohort.** (1) Top LDSC-$h^2$ dimension (blue) = SBayesRC PGS for the single BRE dimension ranked highest by LDSC $h^2$ per region (mean $R^2 = 0.0280$); (2) Composite, unweighted mean (orange) = average of the five z-scored SBayesRC PGS scores from the five BRE dimensions ranked highest by LDSC $h^2$ per region, predicting the average of the same five z-scored replication BRE dimension values (mean $R^2 = 0.0229$); (3) Composite, LDSC-$h^2$-weighted mean (green) = the same composite, with each dimension weighted by its LDSC $h^2$ before averaging (mean $R^2 = 0.0234$); (4) Best of top five (post hoc) (grey) = the largest dimension-specific $R^2$ among the five LDSC-$h^2$-ranked dimensions in each region (mean $R^2 = 0.0321$). Regions are ordered by the top LDSC-$h^2$-dimension $R^2$; the top-ranked dimension was also the best of the five in 7 of 16 regions. Replication N = 12,396–12,404 per region per variant.

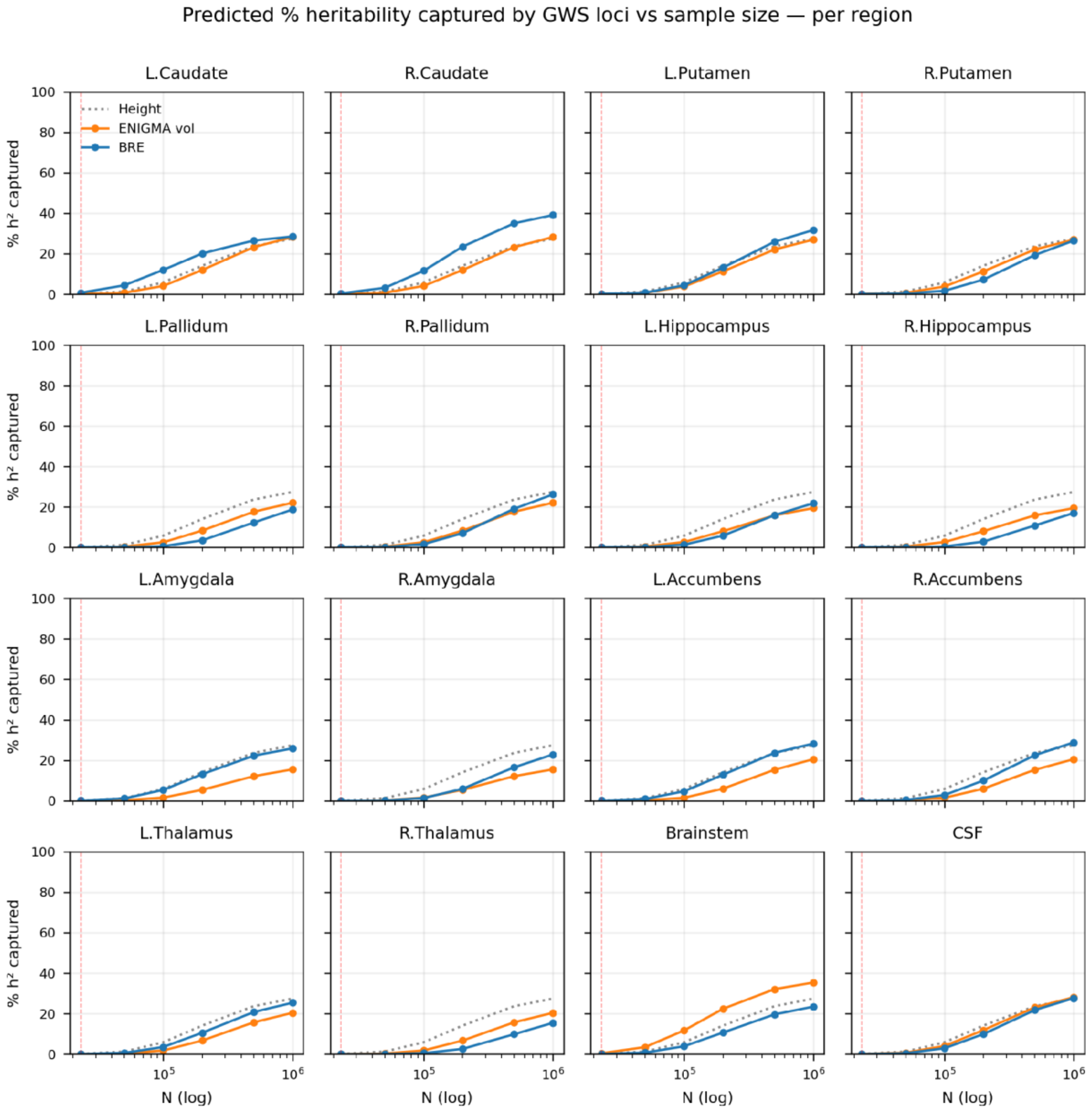


**Supplementary Fig. S53 | GENESIS sample-size projection — predicted fraction of SNP heritability captured by genome-wide-significant variants as a function of sample size N, per region.** Each of the 16 subplots represents one anatomical region (same layout as Supplementary Fig. S37). Three curves per subplot: BRE (blue, solid + circles) = BRE dimension ranked highest by LDSC $h^2$ in each region; ENIGMA volume (orange, solid + circles) = matched ENIGMA 2024 subcortical volume; Height (grey, dotted) = the bundled GENESIS height GWAS reference dataset. X-axis: sample size N on a log10 scale. Y-axis: proportion of SNP heritability captured by genome-wide-significant variants at $p < 5 \times 10^{-8}$, in percent (0–100% range fixed across subplots). Red dashed vertical line marks our discovery N = 22,878.

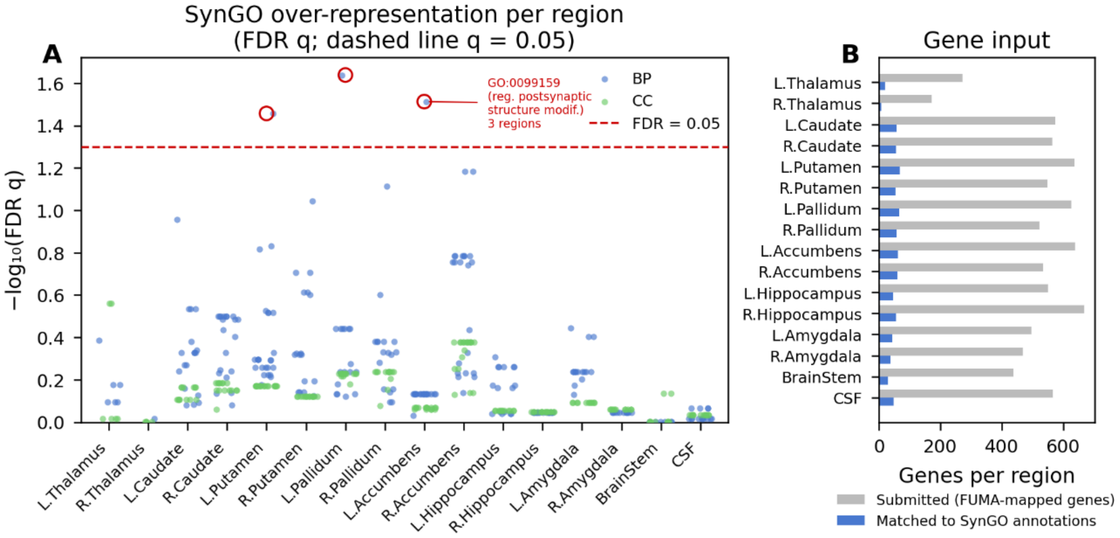


**Supplementary Fig. S54 | SynGO over-representation analysis across all 16 analyzed regions.** (A) Dot plot showing $-\log_{10}$(FDR q) for every tested SynGO GO term in each region. Each point represents one tested GO term; colours indicate GO domain (BP = Biological Process, CC = Cellular Component). The dashed red line marks FDR = 0.05. Open circles highlight the single FDR-significant term, GO:0099159 (regulation of modification of postsynaptic structure), which reaches FDR $q < 0.05$ in 3 of 16 regions (L.Putamen, L.Pallidum, L.Accumbens; 5 foreground genes per region: CAMKV, RHOA, SNX17 and STRN in all three, joined by CDC42 in L.Accumbens and by PDXP in L.Putamen and L.Pallidum). No term met SynGO's default 1% FDR threshold. (B) Two counts are shown per region: submitted FUMA-mapped foreground genes (172–669) and genes that matched SynGO annotations (8–67).

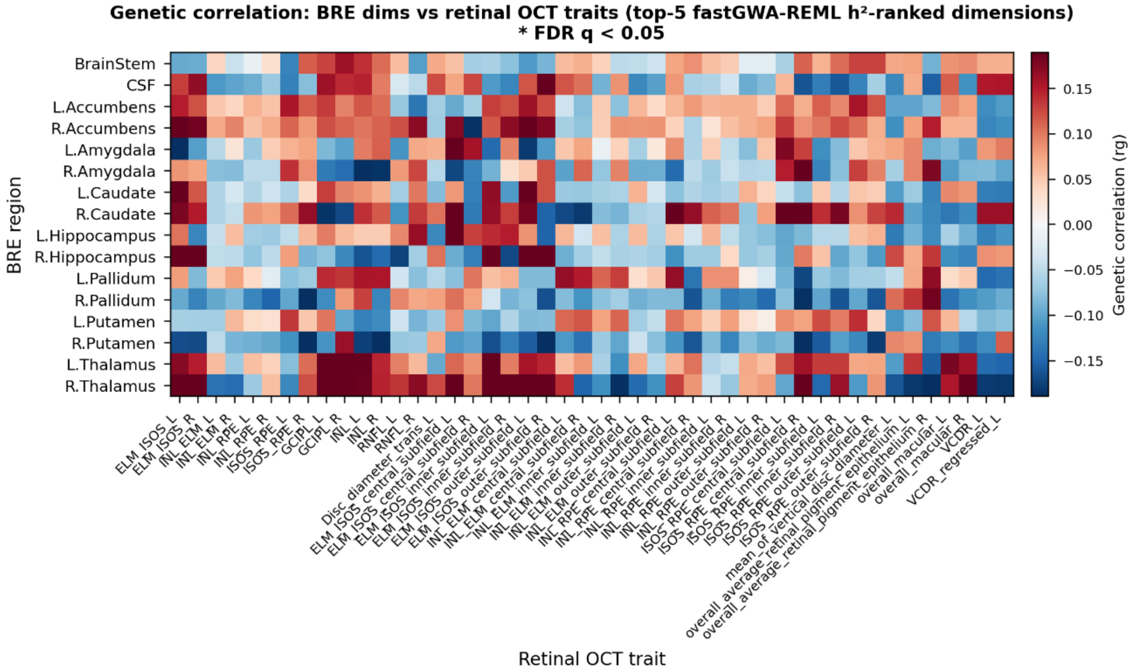


**Supplementary Fig. S55 | Full OCT genetic correlation heatmap — untargeted analysis.** Bivariate LDSC genetic correlations between the five BRE dimensions ranked highest by fastGWA-REML $h^2$ in each region (across all 16 analyzed regions) and the full panel of OCT retinal layer thickness traits (3,680 pairs total). No pair reaches FDR significance under BH correction (min $q = 0.184$).

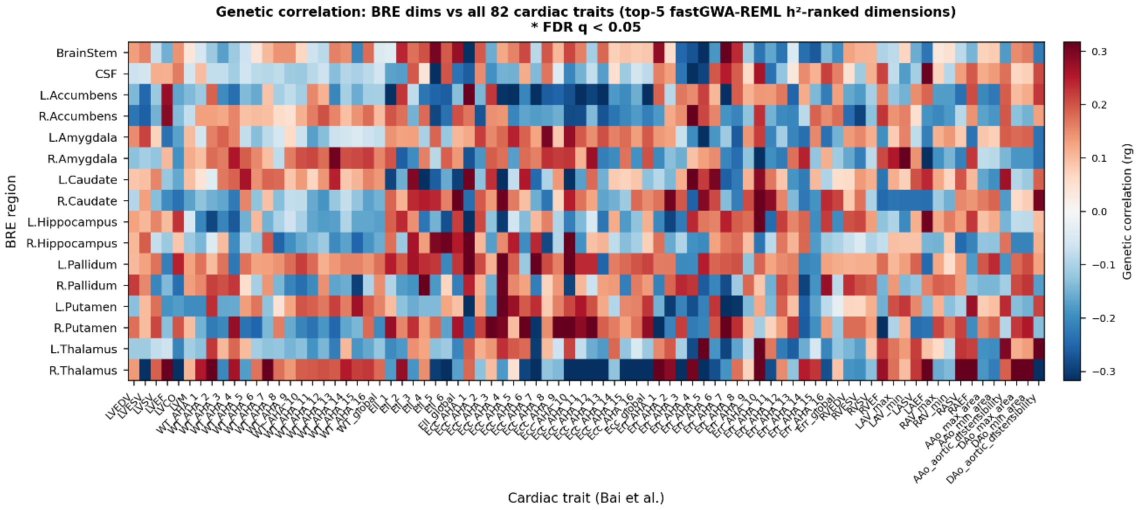


Supplementary Fig. S56 | Full cardiac genetic correlation heatmap — untargeted analysis. Bivariate LDSC genetic correlations between the five BRE dimensions ranked highest by fastGWA-REML $h^2$ in each region (across all 16 analyzed regions) and the full panel of cardiac MRI-derived phenotypes (6,560 pairs total). No pair reaches FDR significance under BH correction (min $q = 0.437$).

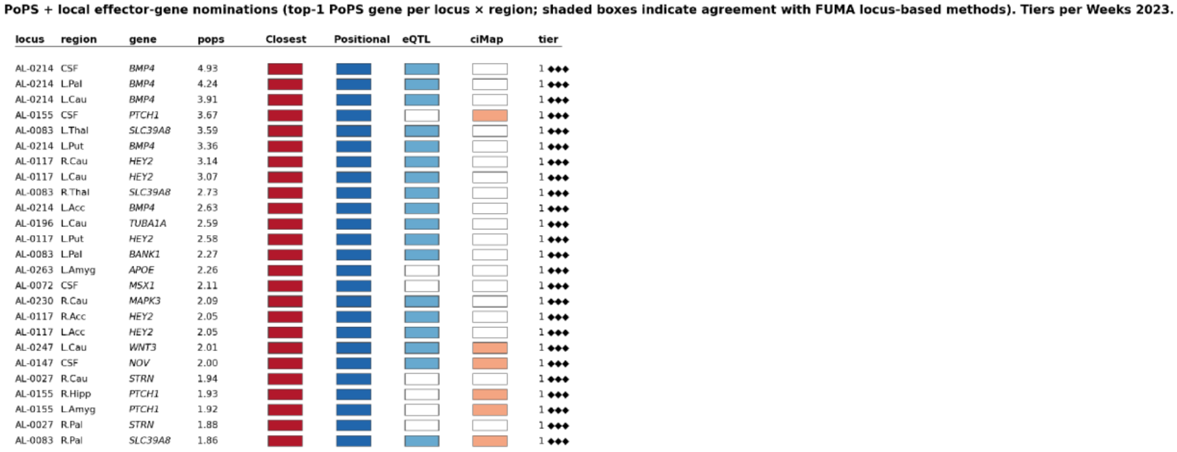

**PoPS + local effector-gene nominations (top-1 PoPS gene per locus × region; shaded boxes indicate agreement with FUMA locus-based methods). Tiers per Weeks 2023.**

| locus | region | gene | pops | Closest | Positional | eQTL | ciMap | tier |
|---|---|---|---|---|---|---|---|---|
| AL-0214 | CSF | *BMP4* | 4.93 | ■ | ■ | ■ | □ | 1 ◆◆◆ |
| AL-0214 | L.Pal | *BMP4* | 4.24 | ■ | ■ | ■ | □ | 1 ◆◆◆ |
| AL-0214 | L.Cau | *BMP4* | 3.91 | ■ | ■ | ■ | □ | 1 ◆◆◆ |
| AL-0155 | CSF | *PTCH1* | 3.67 | ■ | ■ | □ | ■ | 1 ◆◆◆ |
| AL-0083 | L.Thal | *SLC39A8* | 3.59 | ■ | ■ | ■ | □ | 1 ◆◆◆ |
| AL-0214 | L.Put | *BMP4* | 3.36 | ■ | ■ | ■ | □ | 1 ◆◆◆ |
| AL-0117 | R.Cau | *HEY2* | 3.14 | ■ | ■ | ■ | □ | 1 ◆◆◆ |
| AL-0117 | L.Cau | *HEY2* | 3.07 | ■ | ■ | ■ | □ | 1 ◆◆◆ |
| AL-0083 | R.Thal | *SLC39A8* | 2.73 | ■ | ■ | ■ | □ | 1 ◆◆◆ |
| AL-0214 | L.Acc | *BMP4* | 2.63 | ■ | ■ | ■ | □ | 1 ◆◆◆ |
| AL-0196 | L.Cau | *TUBA1A* | 2.59 | ■ | ■ | ■ | □ | 1 ◆◆◆ |
| AL-0117 | L.Put | *HEY2* | 2.58 | ■ | ■ | ■ | □ | 1 ◆◆◆ |
| AL-0083 | L.Pal | *BANK1* | 2.27 | ■ | ■ | ■ | □ | 1 ◆◆◆ |
| AL-0263 | L.Amyg | *APOE* | 2.26 | ■ | ■ | □ | □ | 1 ◆◆◆ |
| AL-0072 | CSF | *MSX1* | 2.11 | ■ | ■ | □ | □ | 1 ◆◆◆ |
| AL-0230 | R.Cau | *MAPK3* | 2.09 | ■ | ■ | ■ | □ | 1 ◆◆◆ |
| AL-0117 | R.Acc | *HEY2* | 2.05 | ■ | ■ | ■ | □ | 1 ◆◆◆ |
| AL-0117 | L.Acc | *HEY2* | 2.05 | ■ | ■ | ■ | □ | 1 ◆◆◆ |
| AL-0247 | L.Cau | *WNT3* | 2.01 | ■ | ■ | ■ | ■ | 1 ◆◆◆ |
| AL-0147 | CSF | *NOV* | 2.00 | ■ | ■ | ■ | ■ | 1 ◆◆◆ |
| AL-0027 | R.Cau | *STRN* | 1.94 | ■ | ■ | □ | □ | 1 ◆◆◆ |
| AL-0155 | R.Hipp | *PTCH1* | 1.93 | ■ | ■ | □ | ■ | 1 ◆◆◆ |
| AL-0155 | L.Amyg | *PTCH1* | 1.92 | ■ | ■ | □ | ■ | 1 ◆◆◆ |
| AL-0027 | R.Pal | *STRN* | 1.88 | ■ | ■ | □ | □ | 1 ◆◆◆ |
| AL-0083 | R.Pal | *SLC39A8* | 1.86 | ■ | ■ | ■ | ■ | 1 ◆◆◆ |

**Supplementary Fig. S57 | PoPS effector-gene shortlist (PoPS + local combined nomination, Weeks 2023).** Top 25 candidate effector genes ranked by PoPS polygenic priority score across the 276 JAGWAS aggregate loci, showing the locus identifier, contributing BRE region, top-1 PoPS gene and its PoPS score, agreement with each FUMA locus-based method (Closest gene to the FUMA lead SNP, Positional ±10 kb, eQTL, chromatin interaction; shaded boxes indicate that the method also nominates the same gene), and the Weeks 2023 confidence tier (1 = top-1 PoPS $\cap$ closest gene; 2 = top-1 PoPS + $\geq 1$ FUMA locus-based support; 3 = top-5 PoPS + $\geq 1$ FUMA support). See "Polygenic priority score (PoPS) gene prioritisation", Methods.

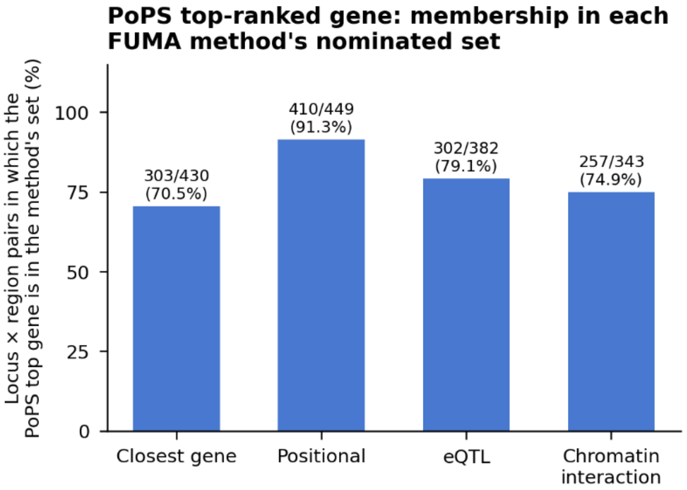


**Supplementary Fig. S58 | Cross-method agreement with the PoPS top-ranked gene.** For each comparison method, eligible locus × region pairs were those in which the method nominated at least one gene among that pair's five top-PoPS-ranked genes. Agreement was recorded when the PoPS top-ranked gene belonged to the comparison method's nominated set. The positional, eQTL, and chromatin-interaction comparisons are therefore set-membership agreements rather than top-one-versus-top-one concordance; denominators are the eligible pairs for each method. Agreement was 70.5% (303/430) for the closest-gene method, 91.3% (410/449) for positional mapping, 79.1% (302/382) for eQTL mapping, and 74.9% (257/343) for chromatin-interaction mapping.

### References


1. R. Botvinik-Nezer, F. Holzmeister, C. F. Camerer, A. Dreber, J. Huber, M. Johannesson, M. Kirchler, R. Iwanir, J. A. Mumford, R. A. Adcock, P. Avesani, B. M. Baczkowski, A. Bajracharya, L. Bakst, S. Ball, M. Barilari, N. Bault, D. Beaton, J. Beitner, R. G. Benoit, R. M. W. J. Berkers, J. P. Bhanji, B. B. Biswal, S. Bobadilla-Suarez, T. Bortolini, K. L. Bottenhorn, A. Bowring, S. Braem, H. R. Brooks, E. G. Brudner, C. B. Calderon, J. A. Camilleri, J. J. Castrellon, L. Cecchetti, E. C. Cieslik, Z. J. Cole, O. Collignon, R. W. Cox, W. A. Cunningham, S. Czoschke, K. Dadi, C. P. Davis, A. D.

Luca, M. R. Delgado, L. Demetriou, J. B. Dennison, X. Di, E. W. Dickie, E. Dobryakova, C. L. Donnat, J. Dukart, N. W. Duncan, J. Durnez, A. Eed, S. B. Eickhoff, A. Erhart, L. Fontanesi, G. M. Fricke, S. Fu, A. Galván, R. Gau, S. Genon, T. Glatard, E. Glerean, J. J. Goeman, S. A. E. Golowin, C. González-García, K. J. Gorgolewski, C. L. Grady, M. A. Green, J. F. Guassi Moreira, O. Guest, S. Hakimi, J. P. Hamilton, R. Hancock, G. Handjaras, B. B. Harry, C. Hawco, P. Herholz, G. Herman, S. Heunis, F. Hoffstaedter, J. Hogeveen, S. Holmes, C.-P. Hu, S. A. Huettel, M. E. Hughes, V. Iacovella, A. D. Iordan, P. M. Isager, A. I. Isik, A. Jahn, M. R. Johnson, T. Johnstone, M. J. E. Joseph, A. C. Juliano, J. W. Kable, M. Kassinopoulos, C. Koba, X.-Z. Kong, T. R. Koscik, N. E. Kucukboyaci, B. A. Kuhl, S. Kupek, A. R. Laird, C. Lamm, R. Langner, N. Lauharatanahirun, H. Lee, S. Lee, A. Leemans, A. Leo, E. Lesage, F. Li, M. Y. C. Li, P. C. Lim, E. N. Lintz, S. W. Liphardt, A. B. Losecaat Vermeer, B. C. Love, M. L. Mack, N. Malpica, T. Marins, C. Maumet, K. McDonald, J. T. McGuire, H. Melero, A. S. Méndez Leal, B. Meyer, K. N. Meyer, G. Mihai, G. D. Mitsis, J. Moll, D. M. Nielson, G. Nilsonne, M. P. Notter, E. Olivetti, A. I. Onicas, P. Papale, K. R. Patil, J. E. Peelle, A. Pérez, D. Pischedda, J.-B. Poline, Y. Prystauka, S. Ray, P. A. Reuter-Lorenz, R. C. Reynolds, E. Ricciardi, J. R. Rieck, A. M. Rodriguez-Thompson, A. Romyn, T. Salo, G. R. Samanez-Larkin, E. Sanz-Morales, M. L. Schlichting, D. H. Schultz, Q. Shen, M. A. Sheridan, J. A. Silvers, K. Skagerlund, A. Smith, D. V. Smith, P. Sokol-Hessner, S. R. Steinkamp, S. M. Tashjian, B. Thirion, J. N. Thorp, G. Tinghög, L. Tisdall, S. H. Tompson, C. Toro-Serey, J. J. Torre Tresols, L. Tozzi, V. Truong, L. Turella, A. E. van ’t Veer, T. Verguts, J. M. Vettel, S. Vijayarajah, K. Vo, M. B. Wall, W. D. Weeda, S. Weis, D. J. White, D. Wisniewski, A. Xifra-Porxas, E. A. Yearling, S. Yoon, R. Yuan, K. S. L. Yuen, L. Zhang, X. Zhang, J. E. Zosky, T. E. Nichols, R. A. Poldrack, T. Schonberg, Variability in the analysis of a single neuroimaging dataset by many teams. *Nature* **582**, 84–88 (2020).
